# Presence of Root Microbiota Dampens Metabolic Responses to Elicitors

**DOI:** 10.64898/2026.11.27.769666

**Authors:** Charlotte Joller, Jan Waelchli, Nicola Zamboni, Emmanuel Defossez, Gaetan Glauser, Klaus Schlaeppi, Joelle Sasse

## Abstract

- Root colonisation by commensal microbes activates plant immunity, which entails shifts in plant metabolism and root exudation; the latter being key for structuring root microbiomes. In this context, it remains unclear how commensals are impacted by immune responses they trigger and to what extent they shape metabolic and exudation responses linked to immune activation.
- We used a microcosm system enabling simultaneous exudate and microbiome analyses in which we stimulated the immune system of Arabidopsis plants with elicitors in presence vs. absence of commensal root bacteria. We compared elicitor vs. commensal induced immune stimulation dissecting growth, exudate and microbiome responses.
- Elicitor treatment induced strong metabolic responses in root and shoot tissues and in exudates; all strongly dampened by the presence of commensal root bacteria. Interestingly, exudates contained different defence compounds in presence of commensals (aliphatic and indole glucosinolates) compared to immune stimulation by elicitors (phenylpropanoid, camalexin and other indole metabolites). The commensals, experiencing mild shifts in composition upon elicitor treatment, also mitigated the growth penalty associated with immune stimulation.
- Root bacteria suppressed plant immunity at metabolite levels and thereby reduced the physiological costs of immune activation - a finding consistent with a buffering of the growth–defence trade-offs by commensal microbes.

## Introduction

In soils, plant roots are constantly exposed to highly diverse microbial communities, including beneficial, commensal and pathogenic organisms (Poupin et al., 2023). Plants harbour defined rhizosphere and root microbiomes, conferring benefits to plant growth by facilitating nutrient access or improving resistance to pathogens. These microbiomes are shaped by plant-derived compounds that are secreted into soil, for example as low-molecular-weight root exudates (Bulgarelli et al., 2013; Koprivova and Kopriva, 2022; Sasse et al., 2018; Vives-Peris et al., 2020). Even before physical contact between microorganisms and plant roots, this represents a first layer of plant-driven selection allowing for host control over root-associated microbial communities.

Root exudates consist predominantly of primary metabolites, i.e., common metabolites directly required for plant and microbial growth (Fernie and Pichersky, 2015), including sugars, organic acids or amino acids. Exudates are estimated to account for ∼11% of photosynthetically fixed carbon and 10 – 15% of total plant nitrogen (Jones et al., 2009). Exudation creates a nutrient-rich niche in the rhizosphere that drives substrate-driven differentiations of microbiomes from soil to the rhizosphere and finally to the root surface. Hence, microbiome structure reflects successful competition of individual community members for the available carbon sources.

Beyond primary metabolites, microbial community composition is further shaped by plant secondary metabolites. To date, exuded secondary metabolites with antimicrobial properties are best studied for their impact on plant-associated microbial communities. They promote rhizosphere and root microbiome differentiation by selecting for tolerant microbes (Jacoby et al., 2021; Koprivova and Kopriva, 2022; Rolfe et al., 2019; Thoenen et al., 2023; Wippel et al., 2021). This has been documented in many plants including *Arabidopsis thaliana* (hereafter Arabidopsis) and the glucosinolates (Basak et al., 2024; Bressan et al., 2009; Russ et al., 2025), which are a class of typical *Brassicaceae* antimicrobial secondary metabolites repeatedly recovered from Arabidopsis exudates (Mönchgesang et al., 2016; Strehmel et al., 2014). Similar roles in structuring Arabidopsis root microbial communities were demonstrated for phenylpropanoids, such as coumarins, tryptophan-derived indoles, such as camalexin, or triterpenoids (Cao et al., 2024; Harbort et al., 2020; Huang et al., 2019; Stringlis et al., 2018; Vismans et al., 2022). While the structuring of microbiomes is well documented, their dynamic regulation – how and when plants release exudate compounds to sculpt their microbiome – remains poorly understood (Erb and Kliebenstein, 2020).

Plants possess a sophisticated immune system, not only to fight pathogenic microbes, but also to control and structure communities of root-associated microbiomes. Upon physical contact with the root, microorganisms trigger broad-spectrum plant immune responses (Bulgarelli et al., 2013). Like pathogens, commensals and beneficials possess microbe-associated molecular patterns (MAMPs; Colaianni et al., 2021; Thoms et al., 2025) that are recognized by plant cell surface-localised pattern recognition receptors to induce pattern-triggered immunity (PTI, Zipfel, 2014). PTI outputs include the production of plant defence signalling hormones, fortification of plant structural barriers, as well as synthesis and deployment of secondary metabolites with antimicrobial properties (e.g., as root exudates, see below; Bigeard et al., 2015; Cabre et al., 2024; Finnegan et al., 2016; Lassowskat et al., 2014; Li et al., 2016; Somssich et al., 2025).

It is well established that immunity and microbiomes reciprocally affect each other. On one hand, microbes activate PTI: For instance, colonisation of Arabidopsis by non-pathogenic phyllosphere bacteria resulted in transcriptomic and metabolomic tissue responses overlapping with PTI (Keppler et al., 2024; Maier et al., 2021). PTI outputs also become active upon colonisation by non-pathogenic root bacteria. For example, inoculation of Arabidopsis with a defined microbial community (DMC; new term for synthetic community (SynCom), Koch et al., 2026) of commensals lead to a transient increase of defence-related glucosinolate compounds in exudates without affecting plant growth (Joller et al., 2026). On the other hand, PTI contributes to microbiome control: Evidence for this comes from plants lacking central components of PTI that have changes in microbiome composition (Carvalhais et al., 2015; Chen et al., 2020; Fonseca et al., 2022; Lebeis et al., 2015; Pfeilmeier et al., 2021; Song et al., 2021; Wolinska et al., 2021). In some cases, microbiome dysbiosis was associated with overproliferation of opportunistic pathogens (Chen et al., 2020; Entila et al., 2024; Pfeilmeier et al., 2024; Wolinska et al., 2021). Also, plants with hyperactive immune responses, which suffer from stunted growth and autoimmunity towards beneficial bacteria, have altered microbiome compositions (Cheng et al., 2024; Lv et al., 2022; Song et al., 2023). The mechanistic basis of PTI control over the plant microbiome is currently an active domain of research and roots this is suspected to be mediated at least partially by root exudates. However, the wiring of immune activation to specific exudation processes remains largely unknown.

Importantly, plant immunity comes at a cost, as evidenced by the stunted growth observed when plants are exposed to MAMPs under axenic conditions (i.e., in the absence of microbes; Gómez-Gómez et al., 1999). A main unresolved question is how plants, which have their roots constantly exposed to a high diversity of rhizosphere microorganisms, solve the dilemma of balancing costly immune activation against plant growth. In contrast to beneficials and commensals, which generally do not cause plant tissue damage, pathogens expose plants to damage-associated molecular patterns (DAMPs) in addition to microbial-associated molecular patterns (MAMPs). DAMPs signal tissue damage and, like MAMPs, are recognized by cell surface-localized pattern recognition receptors. Both MAMPs and DAMPs are referred to as immune elicitors. DAMPs increase and sustain PTI (Zipfel, 2014). Indeed, in roots, bacterial MAMPs induce a sustained immune response only when combined with a DAMP signal (Emonet et al., 2021; Poncini et al., 2017; Zhou et al., 2020). It is thus thought that plants integrate non-self (MAMPs) and damaged-self (DAMPs) signals to distinguish pathogenic from commensal and/or beneficial microorganisms. Yet again, how differences in active immune processes are linked to root exudation is unclear.

Microbes can confound plant metabolic profiles (microbial compounds, degradation of plant metabolites). Immune stimulatory effects on plant metabolomes can be studied in a microbe-independent manner using chemical elicitors like MAMPs (e.g., flg22, Chinchilla et al., 2006; Felix et al., 1999; elf18, Kunze et al., 2004) and/or DAMPs (e.g., Pep1, Huffaker et al., 2006). PTI activation by MAMPs strongly influences plant metabolism, with both qualitative and quantitative differences in metabolic responses to different MAMPs, as demonstrated by transcriptomic and metabolomic analyses of plant tissues (Bjornson et al., 2021; Cabre et al., 2024; Finnegan et al., 2016; Joller et al., 2024; Zeiss et al., 2021). In Arabidopsis, immune activation by a mix of MAMP and DAMP elicitors led to rapid and, upon prolonged elicitor exposure, lasting changes in root-secreted exudates in the absence of live microbes (Joller et al., 2024). This included the accumulation of indole, alkaloid, phenylpropanoid and benzene metabolites. Under not strictly sterile conditions, immune activation in an inducible hyperactive PTI signalling line (hyperactive mitogen-activated kinase (MAPK) kinase 5 (MKK5) acting downstream of MAMP and DAMP perception) led to the accumulation of indole and aliphatic glucosinolate breakdown products and the reduction of coumarins in root exudates (Strehmel et al., 2017). Beyond antimicrobial compounds, elicitor-induced immune activation also alters the exudation of primary metabolites (Joller et al., 2024). Consistent with these changes, immune activation in plant tissues is associated with elevated amino acid levels, in particular aromatic amino acids, and reduced carbohydrate and organic acid levels (Cabre et al., 2024; Joller et al., 2024). Generally, elicitor-activated PTI pathways rewired plant metabolism and translated to specific changes in root exudates. However, the nature of these changes in the presence of microbes and, in turn, their impact on root-associated microbial communities is not known.

Plant immune responses generally restrict microbial proliferation, thereby not only affecting pathogens but also beneficials and commensals. While pathogens have evolved mechanisms to suppress plant immunity (Jones and Dangl, 2006; Ngou et al., 2022), it becomes increasingly clear that beneficial and commensal plant-associated bacteria also use similar strategies for host colonisation (Yu et al., 2019b). In two independent screens using large collections of root-associated bacteria, ca. 40% of phylogenetically diverse strains suppressed elicitor-induced growth inhibition in mono-association with Arabidopsis (Eastman et al., 2024; Ma et al., 2021). The mechanisms underlying immune suppression by commensal bacteria remain under active investigation. Current evidence links this process to the degradation of elicitor signals (Eastman et al., 2024; Ordon et al., 2025; Teixeira et al., 2021) and environmental acidification that impairs immune recognition (Liu et al., 2023; Yu et al., 2019a). In addition, bacterial production of plant defence hormones and the activity of effector proteins delivered into plant cells, mechanisms typically associated with pathogens, have also been proposed (Uribe-Acosta et al., 2025; Yu et al., 2019b). These works revealed immune suppression by commensal bacteria with a focus on the induction of defence marker genes and defence signalling hormone levels, or plant growth reduction as plant immune outputs, while less is known of if and how beneficial and commensal bacteria interfere with root exudation.

In previous works, we have defined the root exudate signatures of Arabidopsis plants that were immune stimulated by elicitor application (Joller et al., 2024) and the responses of Arabidopsis to the colonisation by commensal bacteria (Joller et al., 2026). In this study, we asked whether and how the presence of commensal root bacteria would affect elicitor-induced immune activation and the resulting metabolite profiles, and, in turn, whether and how elicitors would alter root communities of immune-stimulated plants. For this, we exposed plants to a mixture of bacteria-derived MAMPs and DAMPs for immune stimulation in the presence or absence of commensal root bacteria using the same setup as in the previous studies. We investigated commensal vs. elicitor-induced immune stimulation in a combinatorial manner to dissect growth and metabolic responses with a particular focus on root exudates. We show that commensal root bacteria suppress elicitor-induced growth inhibition and attenuate the elicitor-associated signature in metabolomic profiles, while elicitor treatment causes small but reproducible changes in root microbial community structure. In exudates, root commensals and elicitor application lead to higher levels of distinct defence metabolites.

## Results

### Commensal root bacteria suppress elicitor-induced growth inhibition

To determine how the presence of commensal root bacteria modulates responses of immune-stimulated plants (and vice versa), we set up three full-factorial experiments with microbe and elicitor treatments. We used our axenic, semi-hydroponic microcosms that support prolonged growth of Arabidopsis in co-culture with bacterial communities (Joller et al., 2026). Roots were inoculated (**Fig. 1A**) either with a complex microbiota (microbial soil extract, experiment 1) or with a nine-member community of Arabidopsis root bacteria (DMC9, see methods; experiments 2 and 3; Chinchilla et al., in preparation); the latter allowing to dissect the underlying mechanism(s). After community establishment (three to four days after inoculation), we applied a concentrated mix of elicitors (flg22, elf18 and Pep1, see methods) to the microcosms for belowground stimulation of the plant immune system (**Fig. 1A**). Elicitors were supplied repeatedly when growth medium was exchanged to maintain stimulation. Under axenic conditions, elicitor treatment led to a significant induction of defence marker genes in roots (**Fig. S1**). Consistent with earlier work (Joller et al., 2024), the immune stimulation led to growth inhibition as quantified by rosette area increase (**Figs. 1B, C; Fig. S2A**) and shoot fresh weight (**Fig. 1D**). We observed a similar pattern in roots, although root weights responded less strongly to elicitor treatments (**Fig. S2B**). Importantly, with microbes from both the soil extract or the DMC9 present, however, plants no longer showed the strong elicitor-induced growth inhibition. We concluded that the elicitor treatment led to sustained immune stimulation in the absence of microbes, while the presence of commensals suppressed elicitor-induced growth inhibition.

**Fig. 1.**
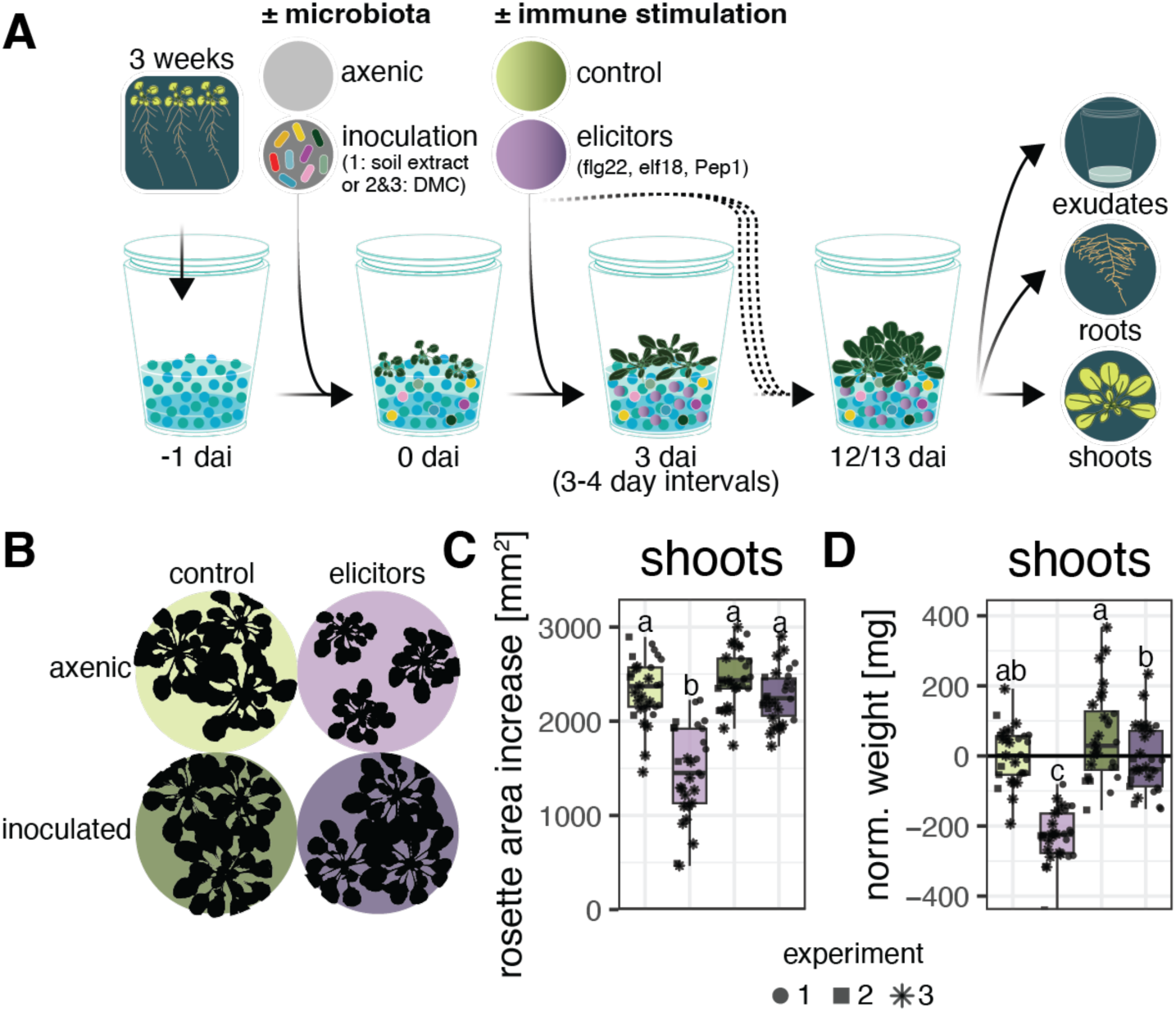
Elicitor-induced growth – defence trade-offs are absent in the presence of root microbiota. **A** Graphical representation of experiments. Axenic plants (light colours) and plants root-inoculated with either a microbial soil extract (experiment 1, N = 10 jars with 3 plants each) or the DMC9 (experiments 2 and 3, exp. 2, N = 5 jars; exp. 3, N = 14 jars; dark colours) in glass microcosms were mock-treated (green, ultrapure water) or treated with elicitors (purple, 1 µM flg22, 1 µM elf18, and 5 µM Pep1) added directly to the growth medium (belowground treatment). Shoots, roots, and exudates were harvested 12 or 13 days after inoculation (dai). **B** Silhouettes of Arabidopsis shoots from representative pictures of microcosms on the day of harvest (original pictures are provided in **Fig S2A**), **C** differences in rosette area between the day of inoculation and harvest and **D** normalised shoot fresh weights in response to elicitor treatments and inoculation across the three experiments. Tissue weights were normalised within experiments by subtracting mean axenic control values. Root fresh weights are provided in **Fig. S2B**. Plotted data points correspond to the sum of the 3 plants per microcosm. Symbols indicate the experiment (exp. 1: circles, exp. 2: squares, exp. 3: asterisks). Significant differences between treatments are indicated with letters (three-way ANOVA and Tukey’s HSD; *p-*values rosette area increase: elicitors = 6.5 × 10^−14^, inoculation = 5.9 × 10^−12^, elicitors:inoculation = 7.2 × 10^−8^, experiment = 1.5 × 10^−5^; *p-*values shoot fresh weight: elicitors= 4.1 × 10^−14^, inoculation = 1.2 × 10^−12^, elicitors:inoculation = 7 × 10^−6^, experiment = 1.4 × 10^−4^).

### Commensal root bacteria suppress elicitor-induced metabolic shifts

Knowing that immune stimulation via elicitors causes characteristic metabolic signatures in shoot and root tissues and exudates (Joller et al., 2024), we next asked how the presence of microbes would affect these metabolite profiles. We performed high-throughput untargeted metabolomic analysis using flow injection analysis mass spectrometry (FIA-MS) of the three full-factorial experiments outlined above. All metabolic profiles were significantly affected by the presence of microbiota, elicitors, and the interaction of the two in all three experiments (Permutational Analysis of Variance PERMANOVA, **Table S1; Fig. S3**). To focus on robust responses, we filtered the datasets for metabolites present in all experiments (see methods), resulting in a core set of 140 shoot, 201 root, and 49 exudate metabolites (**Table S2**). In a Principal Component Analysis (PCA), metabolite profiles clustered primarily by treatment group, indicating replicable metabolome responses across experiments (**Fig. 2**).

**Fig. 2.**
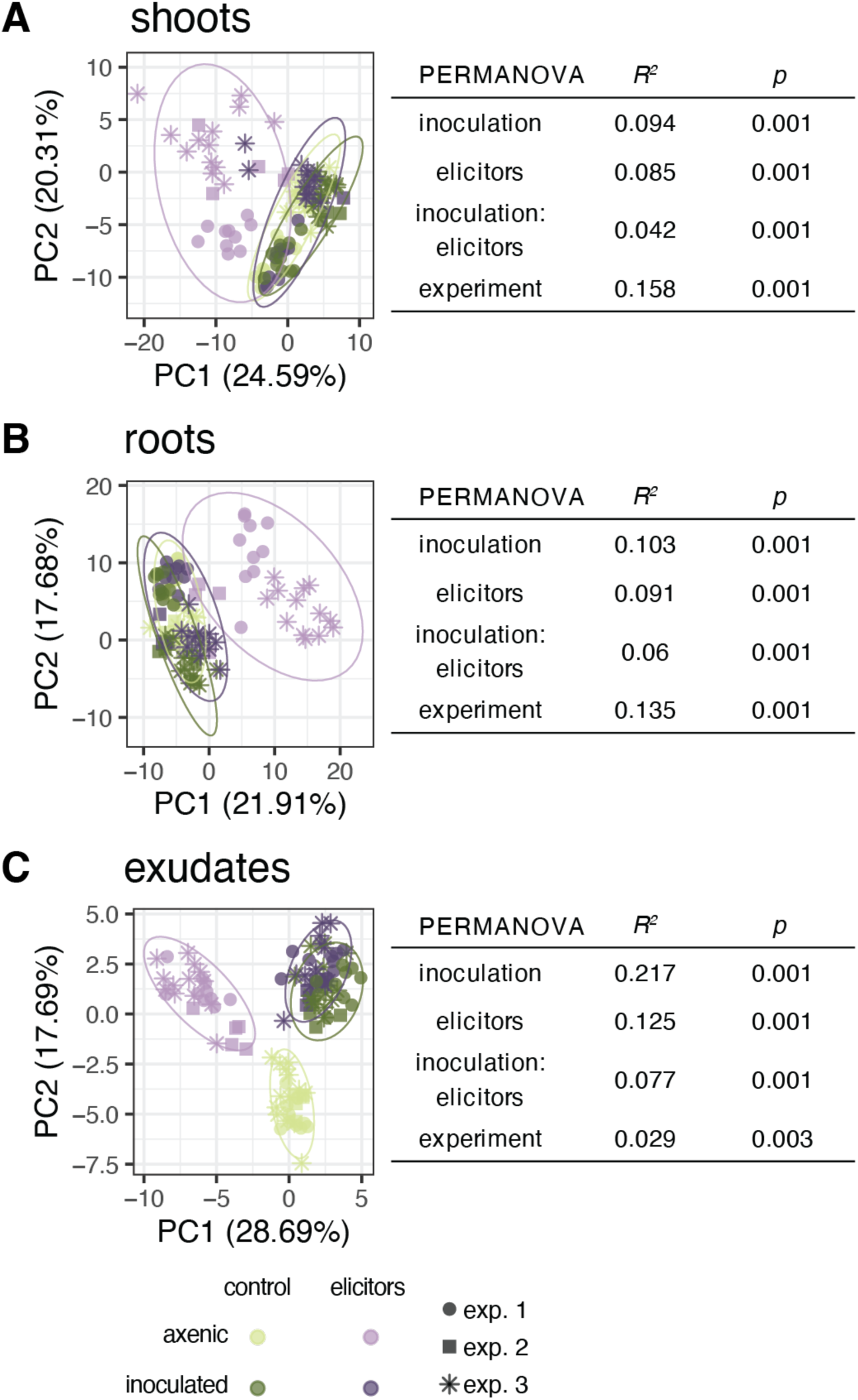
Strong metabolic shifts in shoots, roots and exudates in response to elicitors are absent in the presence of microbiota. Principal component analysis (PCA) and Permutational Multivariate Analysis of Variance (PERMANOVA) based on Euclidean distances and normalised metabolite intensities of **A** shoot, **B** root and **C** exudate metabolic profiles after belowground elicitor treatments (1 µM flg22, 1 µM elf18, and 5 µM Pep1, green: control, purple: elicitors) and inoculation (axenic: light colours, inoculated: dark colours, exp. 1: soil extract, exp. 2 and 3: DMC9). Symbols indicate different experiments. The analysis is based on metabolites detected above threshold values across all three experiments in shoots (140 metabolites), roots (201 metabolites) and exudates (49 metabolites). Ellipses represent 95% confidence intervals (exp. 1 N = 10, exp. 2 N = 5, exp. 3 N = 14). PCAs of single experiments are shown in **Fig. S3**.

The factors *elicitors* and *inoculation* each explained ∼10% and their interaction explained 4 - 6% of variation in shoot and root metabolic profiles (PERMANOVA, **Figs. 2A, B**). For both roots and shoots, PCA revealed two main clusters: first, axenic controls, inoculated controls and inoculated elicitor-treated plants clustered together, whereas axenic elicitor-treated plants formed a distinct second cluster. In exudate profiles, the factor *inoculation* explained the largest proportion of variation (21.7%), followed by *elicitors* (12.5%) and their interaction (7.7%, PERMANOVA, **Fig. 2C**). Exudate profiles grouped into three clusters: the first comprising axenic controls, the second axenic elicitor-treated, and the third the inoculated conditions regardless of elicitor treatment or inoculation source (DMC9 vs microbial soil extract). Of note, among the two conditions with microbes present, a subtle shift was discernible along PC1, with the profile of inoculated elicitor-treated ones grouping towards the axenic elicitor-treated plants (See *Supplementary Results* for details, **Fig. 2C**, **Fig. S4**).

In summary, we confirm robust shifts in shoot, root and exudate metabolite profiles upon belowground elicitor treatment. In control conditions, the presence of microbes mainly affected exudate composition while having comparatively little effect on shoot and root metabolomes. In elicitor conditions, consistent with the suppressed growth inhibition (**Fig. 1**), the microbes, both from soil extract and the DMC9, largely suppressed the elicitor-induced metabolic changes.

### Commensal root bacteria dampen elicitor-induced core shoot metabolic responses that correlate with growth reduction

Given the strong reduction in shoot rather than root growth, we characterised the shoot metabolic response to elicitor treatment in greater detail. We aimed to identify shoot metabolites that co-vary with elicitor-induced shoot growth reduction and to determine how the presence of DMC9 microbes affected these metabolic responses. For this, we included an additional treatment where we applied the elicitors in one of our experiments on the aboveground plant tissue. Like belowground application, elicitors applied aboveground inhibited shoot growth in the absence of microbes (**Fig. 3A**). However, in contrast to belowground application, shoot growth inhibition took place with microbes present when elicitors were applied aboveground. Consistent with this, for belowground treated plants, the shoot metabolomes of inoculated plants overlapped with controls (indicating suppression by microbes), while the metabolomes of aboveground-treated plants clustered further from the controls (**Fig. 3B**), suggesting only partial suppression of immune responses by the microbes. Accordingly, the factor *elicitors* rather than *inoculation* explained the largest proportion of the variation in the dataset (19.9%). Overall, aboveground application resulted in smaller shoot metabolome shifts than belowground application and had little effect on the metabolites in root tissues and exudates (**Fig. S5A**).

**Fig. 3.**
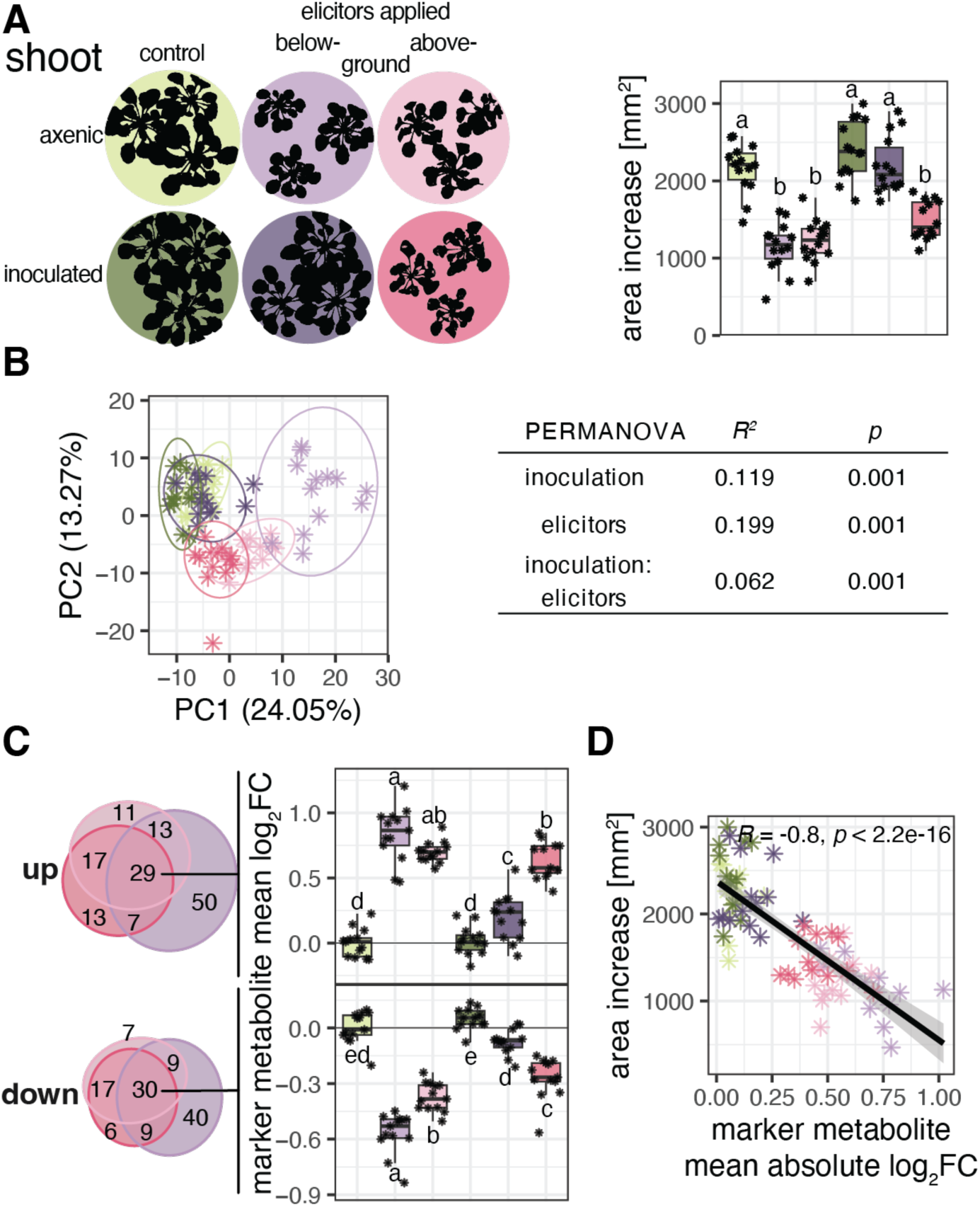
Defining marker shoot metabolic responses to elicitors. Plant phenotypes and shoot metabolic responses after elicitor treatments (1 µM flg22, 1 µM elf18, and 5 µM Pep1, green: control, purple: belowground elicitor treatment, pink: aboveground elicitor treatment) and root inoculation (axenic: light colours, inoculated: dark colours; exp. 3: DMC9, N = 14). **A** Silhouettes of Arabidopsis shoots from representative pictures of microcosms on the day of harvest and difference in the rosette area between the day of inoculation and harvest. **B** PCA and PERMANOVA based on Euclidean distances and normalised metabolite intensities of shoot metabolic profiles based on all metabolites present above threshold values in shoot tissue extracts in exp. 3 (332 metabolites). Root and exudate metabolic profiles of the same plants are shown in **Fig. S5A**. **C** Venn diagram showing the number of shoot metabolites significantly increased (up) or decreased (down) in axenic belowground-treated (purple), axenic aboveground-treated (light pink) and inoculated aboveground-treated (dark pink) shoot metabolomes in pairwise comparisons to their respective untreated controls (axenic or inoculated; Student’s t-tests with FDR *p*-value correction, *p*_adjusted_ ≤ 0.05). The black circle indicates elicitor treatment marker metabolites common to the 3 tested conditions. Boxplots show the mean log2 fold changes of marker metabolites relative to mean of axenic controls. Normalised intensities of all marker metabolites are shown in **Fig. S5B**. Letters in boxplots indicate significant differences between treatments (ANOVA and Tukey’s HSD; *p-*values rosette area increase: elicitors = 1 × 10^−16^, inoculation = 8.8 × 10^−11^, elicitors:inoculation = 4.2 × 10^−6^; *p-*values marker metabolites up: elicitors= 2.9 × 10^−26^, inoculation = 1.2 × 10^−9^, elicitors:inoculation = 2.2 × 10^−12^, experiment = 1.4 × 10^−4^; *p-*values marker metabolites down: elicitors= 2.7 × 10^−25^, inoculation = 7.4 × 10^−17^, elicitors:inoculation = 7 × 10^−6^, experiment = 2.2 × 10^−14^). **D** Pearson correlation between the shoot growth and the absolute log2 marker metabolite fold change (combining increased and decreased metabolites).

To identify common shoot marker metabolites associated with elicitor treatments, we focused on the three treatments that reduced shoot growth and affected the shoot metabolomes most (axenic below- and aboveground elicitor-treated shoots, and inoculated aboveground elicitor-treated shoots). Comparing each of these elicitor treatments with their corresponding untreated control (axenic or inoculated) identified 29 enriched and 30 depleted shoot metabolites characteristic of responses to elicitors (See *Supplementary Results* for details, **Fig. 3C**, **Fig. S5B**). Note that since FIA-MS lacks chromatographic separation and detailed MS/MS characterization, our metabolite identification for these experiments was based solely on accurate mass and isotopic patterns. The 29 enriched marker metabolites included the defence signalling hormone salicylic acid (SA) and secondary defence-associated metabolites, such as the indole glucosinolate (4- )methoxyglucobrassicin or the basic coumarin umbelliferone. Meanwhile, the 30 depleted putative markers comprised several primary metabolites, including sugars, amino acids, pyrimidines and metabolites associated with central lipid metabolism. In roots, many of these metabolites showed the opposite pattern compared to shoots, whereas some metabolites such as sugars and flavonoids exhibited the same response in both tissues. Only a small fraction of these putative marker metabolites was detected in exudates, where their patterns more closely resembled those of roots than shoots.

To include the magnitude of these shoot marker metabolite changes, we calculated the mean log₂ fold change of markers relative to the axenic control. This revealed a gradient, with the strongest responses to elicitors was found in belowground-treated, axenic plants, followed by aboveground-treated axenic plants, and by aboveground-treated inoculated plants (**Fig. 3C**). Note that, despite the generally strong suppressive effect of microbes on belowground elicitor treatment (**Fig. 2A**, **Fig. 3B**), we noticed a subtle but significant marker response in shoots of belowground-treated inoculated plants (**Fig. 3C**). Interestingly, the varying magnitudes correlated significantly negatively with shoot growth, suggesting that the amplitude of the marker response is important for growth-defence trade-off (**Fig. 3D**).

Hence, through this analysis we identified a set of primary and secondary marker metabolites that co-vary with elicitor-induced growth reduction in shoots and reflect the extent of microbial dampening of elicitor responses.

### Elicitors and microbes trigger distinct defence metabolites in exudates

Both immune-stimulation and the presence of microbes led to a clear exudate signature (**Fig. 2**). We therefore focused on exudates to determine which putative metabolites were characteristic of either elicitor- or inoculation treatments, or both. We performed hierarchical clustering of normalised ion intensities for the 49 putative metabolites that were shared in the exudate data of the three experiments and performed pairwise comparisons to axenic controls (Analysis of Variance (ANOVA) with False discovery rate (FDR) *p*-value correction for multiple testing, *p_adjusted_* ≤ 0.05; **Fig. 4**). Metabolites grouped into 5 clusters and revealed consistent exudate responses specific to the elicitor treatment (clusters 3-5) and characteristic, albeit slightly patchier, to inoculation with microbes (cluster 2). Five out of the 49 putative metabolites increased upon both the elicitor treatment and the presence of microbes (metabolite names in red, red square in box “elicitors up” and “inoculated up”, **Fig. 4, Fig. S6A**). Except for valine, these amino acid-related metabolites (acetyl-glutamate, glutamate, guanosine and phosphoserine) were more abundant following inoculation than elicitor treatment. The more striking common feature of axenic elicitor- and microbe-exposed plants was the shared reduction of 8 putative metabolites (metabolite names in blue, blue square in box “elicitors down” and “inoculated down”, clusters 1 and 5, **Fig. 4, Fig. S6B**). The reduction of the secondary metabolite scopoletin (a coumarin) was confirmed independently by LC–MS analysis (**Fig. S7**).

**Fig. 4.**
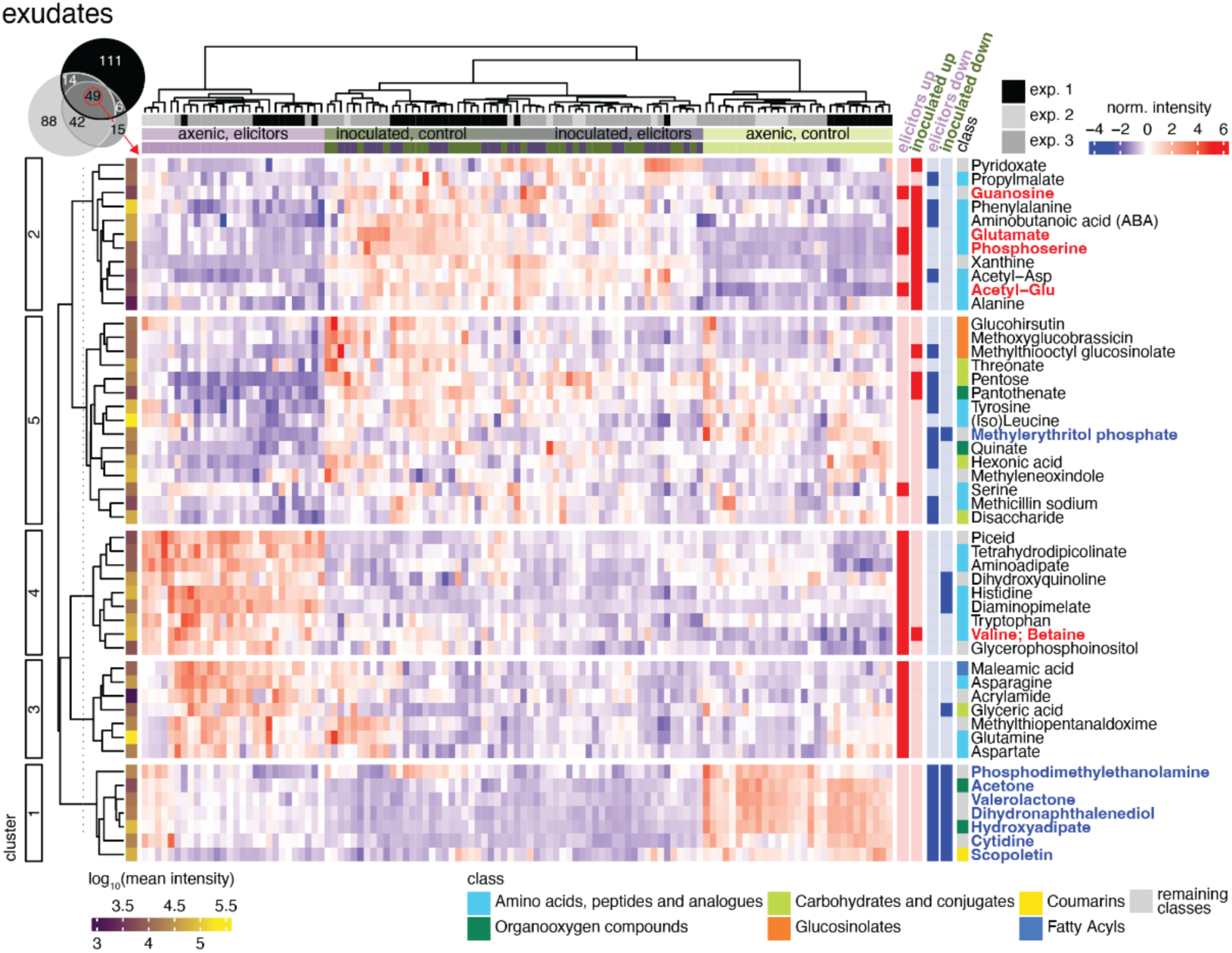
Shared and distinct features of exudate responses to elicitor treatment and the presence of microbiota. Euler diagram showing the overlap between exudate data sets of three experiments and a heatmap based on hierarchical clustering (Ward’s method with Euclidean distances) of normalised intensities (with scaling, see *Materials and Methods*) for exuded putative metabolites shared across experiments (49 metabolites, red: high intensities, blue: low intensities). Metabolites are depicted in rows and samples in columns. Cluster assignments and mean normalised metabolite intensities across all samples (without scaling, dark purple: low, yellow: high) are indicated on the left. The bars on top of the heatmap indicate (from top to bottom): the experiment and elicitor treatments (1 µM flg22, 1 µM elf18, and 5 µM Pep1, green: control, purple: belowground elicitor treatments) as well as inoculation (axenic: light colours, inoculated: dark colours, exp. 1: microbial soil extract, exp. 2 and 3: DMC9). The bars on the right of the heatmap indicate if metabolites are significantly differentially abundant upon elicitor treatment (left) or in the presence of microbiota (right) relative to axenic untreated controls (red=up, blue=down; two-way Analysis of Variance considering either the factors *elicitors* and *experiment* OR *inoculation* and *experiment* with False discovery rate (FDR) *p-*value correction, *p*_adjusted_ ≤ 0.05; exp. 1 N = 10, exp. 2 N = 5, exp. 3 N = 14). Metabolite classifications (ClassyFire) and top annotations are indicated on the right of statistical results.

Most of the remaining 36 putative metabolites showed either elicitor-treatment or inoculation-specific responses. Using these data in conjunction with independent non- and semi-targeted LC-MS analysis (features chromatographic separation in contrast to the previous FIA-MS analytics), we summarised robust primary and secondary exudate responses to elicitor treatment and the presence of microbes (See *Supplementary Results* for details, **Fig. 4**, **Figs. S8-S12**). Briefly, in the absence of microbes, the elicitor treatment reduced the exudation of carbohydrates, cofactors, SA and the aromatic amino acids phenylalanine and tyrosine. At the same time, lysine, asparagine, tryptophan, and stress- or defence-related phenylpropanoids and tryptophan-derived indoles, including indole(-3-)carboxylic acid and, putatively, camalexin, increased upon immune stimulation. Exudates from plants colonised with microbes contained increased levels of metabolites we previously associated with microbial presence, including xanthine, glutamate, and aliphatic and indole glucosinolates (Joller et al., 2026). Indole(-3-)carboxylic acid was also elevated.

In conclusion, several prominent exuded metabolites, such as the coumarin scopoletin, were consistently reduced in response to both elicitor treatment and the presence of microbes. Both conditions led to the accumulation of distinct metabolite groups, including specific sets of amino acids and defence-associated secondary metabolites. The differences in defence signatures were of particular interest: elicitor treatment induced phenylpropanoid, camalexin and other indole metabolites, while the presence of commensals enhanced aliphatic and indole glucosinolates in exudates.

### Elicitor-treated plants have altered root bacterial communities

Next, we asked whether elicitor-treated plants would have altered root-associated communities compared to controls. Considering that the presence of microbes dampened growth (**Fig. 1**) and metabolome responses (**Fig. 2**), we expected no or only subtle differences in root bacterial communities in response to elicitor treatment. To test this, we analysed the load and composition of the root bacterial communities of elicitor-treated and untreated plants using host-associated microbe PCR (hamPCR, Lundberg et al., 2021) of the three experiments outlined above. Consistent with our hypothesis, we find that elicitor treatment did not affect the total bacterial load (approximating community size) on roots of either soil extract-derived or DMC9 communities, whether quantified by hamPCR or by colony counting (**Fig. S13**). The compositions of soil extract-derived communities and the DMC9 were markedly different (**Fig. 5**). The soil extract-derived communities were dominated by *Burkholderiaceae* and *Paenibacillaceae* (**Fig. 5A**), while, in accordance with previous results (Joller et al., 2026), *Pseudomonas* strains were most prevalent in the DMC9 (**Fig. 5B**). The variation in community profiles attributed the factor *elicitors* was 12% and 7% (*R*^2^ values from PERMANOVA), as visualised by Constrained Analysis of Principal Coordinates (CAP) for the soil extract-derived community and the DMC9, respectively (**Fig. 5A**, **B**). The *elicitors* effect was only significant for the DMC9. The strains *Labrys* F242, *Pseudomonas* F112 and *Nocardioides* F233 increased, while *Cupriavidus* F041 and *Pseudomonas* F247 decreased significantly across both experiments (**Fig. 5C**). In conclusion, contrary to our expectation, elicitor treatment only had a small impact on the soil extract-derived bacterial communities but a replicable, significant effect on the structure of DMC9.

**Fig. 5.**
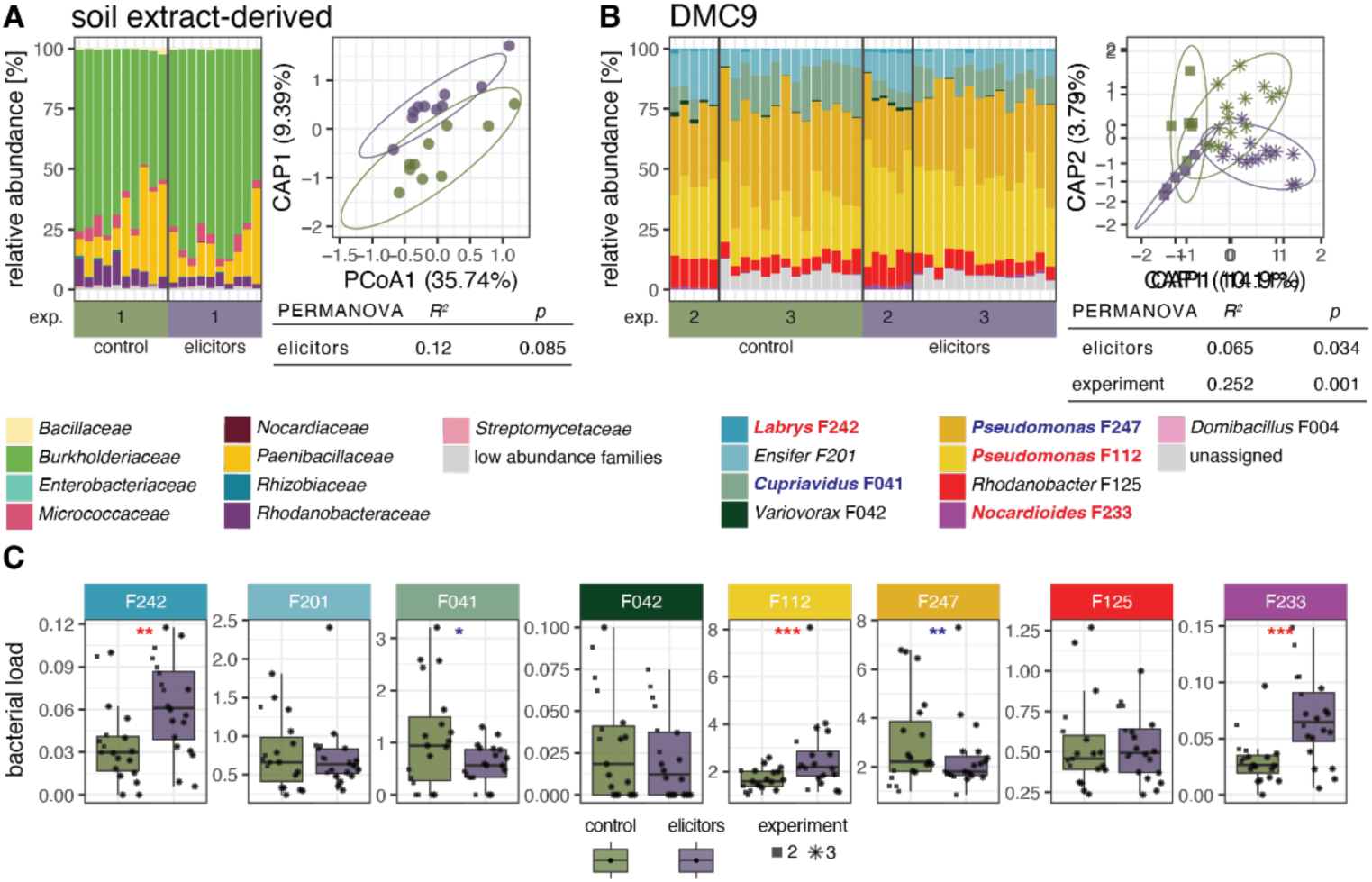
Root bacterial community structure differences in response to elicitor treatments. **A, B** Relative abundances in root communities of rarefied sequences of abundant bacterial soil extract-derived families (**A**, exp. 1, > 1% mean relative abundance in any sample group) and DMC9 strains (**B**, exp. 1 and 2) determined by host-associated microbe PCR (hamPCR, Lundberg et al., 2021). The bars under the plots indicate elicitor treatments (1 µM flg22, 1 µM elf18, and 5 µM Pep1, green: control, purple: belowground elicitor treatment) and the number of the experiment. The ordinations next to the bar plots show Constrained Analysis of Principal Coordinates (CAP) and PERMANOVA of Bray-Curtis dissimilarities based on the load (bacterial/host reads) of amplicon sequence variants (ASVs) (**A**, exp.1, N = 10) and DMC9 strains (**B**, exp. 2 N = 5 and 3 N = 14). **C** Differences in the load of single DMC9 strains between control and root elicitor treatment across experiments 2 and 3. Significant differences for the factor *elicitors* are indicated with asterisks (Two-way ANOVA and FDR *p*-value correction for multiple testing, * *p* ≤ 0.05 **, *p* ≤ 0.01 ***, *p* ≤ 0.001; exp. 2 N = 5, exp. 3 N = 14; refer to **Table S3** for the full ANOVA output). Strain names in the DMC9 legend are highlighted in colour if their load changed significantly with elicitor treatment (up: red, down: blue).

### Bacteria redundantly suppress elicitor-induced growth inhibition by a mechanism other than elicitor degradation

Finally, we investigated the mechanisms by which the DMC9 suppressed the elicitor-induced growth inhibition. We hypothesised that the DMC9 or single strains thereof (i) reduce elicitor availability (e.g. by degrading the elicitors) and/or (ii) suppress plant immune activation. We further hypothesised that these capacities are associated with the enrichment of specific strains (hypothesis iii) in the communities of elicitor-treated plants. To test i), we incubated the DMC9 with and without elicitors for 24 h in shake flasks using the same medium and elicitor concentrations as in the microcosm assays. Bacteria were then removed by sterile filtration, and the filtrates were tested for residual elicitor presence with a bioassay testing inhibition of Arabidopsis seedling growth (see methods). As a control, we also incubated elicitors without bacteria (no bacteria control, NBCs). The NBC control without elicitors did not inhibit growth, whereas the NBC control with elicitors inhibited growth as expected (**Fig. 6A**). The filtrate of DMC9 cultured without elicitors reduced (-17%) seedling growth, possibly due to own bacterial metabolites or elicitors. The filtrate of DMC9 cultures with elicitors, however, strongly inhibited growth comparable to the NBC control elicitor treatment. This experiment indicated that DMC9 does not degrade the elicitors.

**Fig. 6.**
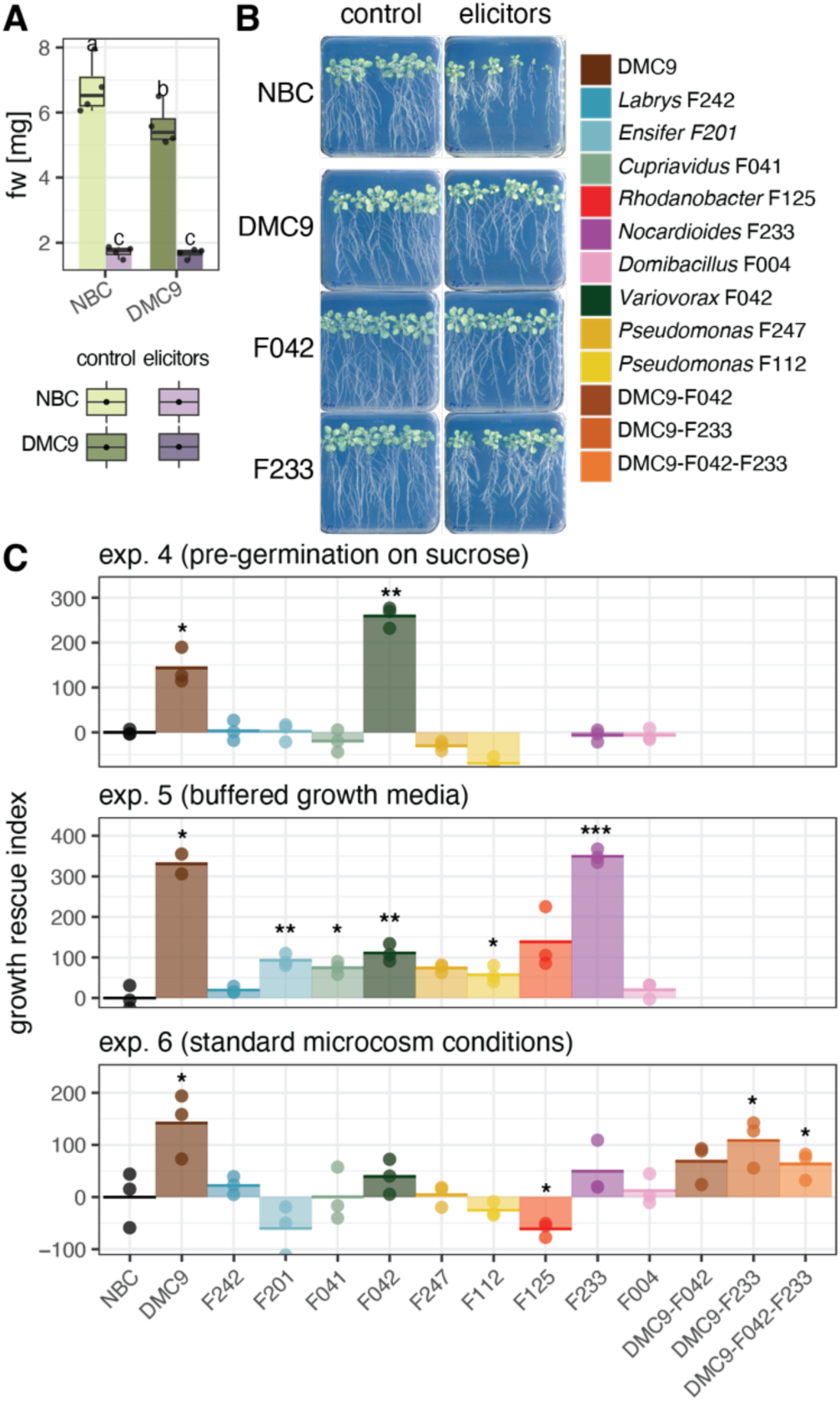
Suppression of elicitor-induced growth reduction in the presence of the DMC9 is not based on elicitor degradation and employs synergies. **A** Mean seedling fresh weight of seedlings grown for 9 days in liquid cultures with sterile DMC9 (dark colours) or no-bacteria control (NBC, light colours) culture filtrates. Filtrates originate from 24 h cultures in half-strength MS supplemented with elicitors (1 µM flg22, 1 µM elf18, and 5 µM Pep1, control: green, elicitors: purple). Single values of four biological replicates (culture supernatants) of each 12 technical replicates (seedlings) are depicted. Significant differences are indicated with letters (two-way ANOVA and Tukey’s HSD, N = 4, *p-*values: elicitors = 1.3 × 10^−9^, inoculation = 0.045, elicitors:inoculation = NS). Boxplots show the median with first and third quartiles. Hinges show the extent of the data within 1.5 times the interquartile range (IQR). **B** and **C** Plant performance of Arabidopsis plants cultured for three weeks on agar plates in associations with the DMC9, single DMC9 members or DMC9 dropout communities with or without elicitors (1 µM flg22, 1 µM elf18, and 5 µM Pep1; NBC: no bacteria control). **B** Representative scans of NBC plates and plates inoculated with the DMC9, *Variovorax* F042 or *Nocardioides* F233 (exp. 6). **C** Elicitor growth rescue index, defined as the percent fresh weight change relative to mean no-bacteria controls (NBC) in elicitor-treated conditions corrected by mean fresh weights in untreated conditions to account for general growth promotion. Shown are the results of 3 independent experiments (varying setups indicated). One data point corresponds to the mean of six seedlings per plate (N = 3). Horizontal bars show the mean across replicates and asterisks indicate significant differences between the control and elicitor treatment within each strain/DMC (Student’s t-test , * *p* ≤ 0.05 **, *p* ≤ 0.01 ***, *p* ≤ 0.001, n=3).

We therefore tested whether DMC9 could suppress plant immune responses (hypothesis ii) and screened the individual strains for their capability to suppress elicitor-induced growth inhibition. We inoculated Arabidopsis with single DMC9 members relative to the whole community with and without elicitor treatment on agar plates to determine seedling growth inhibition (**Fig. 6B**). We performed this assay in three conditions as sucrose and pH content of agar plates affect immune stimulation by elicitors (experiment 4: pre-germination of seedlings on sucrose to boost PTI responses (Siffert and Sasse, 2024); experiment 5: buffered conditions to limit bacterial suppression by pH modification (Liu et al., 2023; Yu et al., 2019a); experiment 6: growth medium of microcosm assays, no sucrose, pH not buffered). For each bacterium, we calculated the rescue index, defined as the change in its ability to suppress the elicitor-induced growth inhibition relative to the NBC control, corrected for its growth-promoting effect in the absence of elicitors (**Fig. 6C, Fig. S14A**).

Across the three conditions, the DMC9 consistently suppressed the elicitor-induced growth inhibition, while single strains showed considerable variation in the extent to which they rescued plant growth (**Fig. 6C**). *Variovorax* F042 (exp. 4, 5 and 6) and *Nocardioides* F233 (exp. 5 and 6) suppressed the elicitor-induced growth inhibition in more than one of the tested conditions, the latter being enriched in DMC9 after exposure to elicitors (**Fig. 5C**). Testing hypothesis iii), growth rescue did not correlate with bacterial numbers on roots (**Figs. S14B, C**). To assess the contributions of *Variovorax* F042 and *Nocardioides* F233 to the effect of the full DMC9, we had included in exp. 6 dropout communities where either *Variovorax* (DMC9 – F042), *Nocardioides* (DMC9 – F233), or both strains were removed (DMC9 – F042 – F233). Removal of *Variovorax* F042 resulted in reduced growth rescue, whereas communities lacking *Nocardioides* F233 performed similarly to the full community (DMC9). Surprisingly, the dropout community lacking both strains still suppressed elicitor-induced growth inhibition. Taken together, these results highlight that several strains have the capacity to suppress elicitor-induced growth inhibition, but expression depended on the environment conditions and importantly, there is redundancy for immune suppression among the strains in the community.

## Discussion

We investigated how immune elicitor treatment and root commensal microbes interact to shape plant growth, metabolism and exudation, including the reciprocal effects of elicitor treatment on commensal communities and commensals on plant immune responses. The presence of commensals substantially dampened growth penalties as well as root, shoot and exudate metabolic responses characteristic of immune induction (**Fig. 7A**). Instead, commensals caused the accumulation of defence-associated metabolites in exudates distinct from those enriched upon elicitor treatment (**Fig. 7B**). Root bacteria community profiling following elicitor treatment revealed consistent shifts in the abundance of a few bacterial members, only one of which was linked to the immunomodulatory effects of the individual strain. Overall, we show that commensals use synergies to efficiently buffer growth and metabolic responses associated with elicitor-induced immune activation while at the same time causing the release of distinct defence metabolites, suggesting that commensals do not completely evade plant recognition and immunity.

**Fig. 7.**
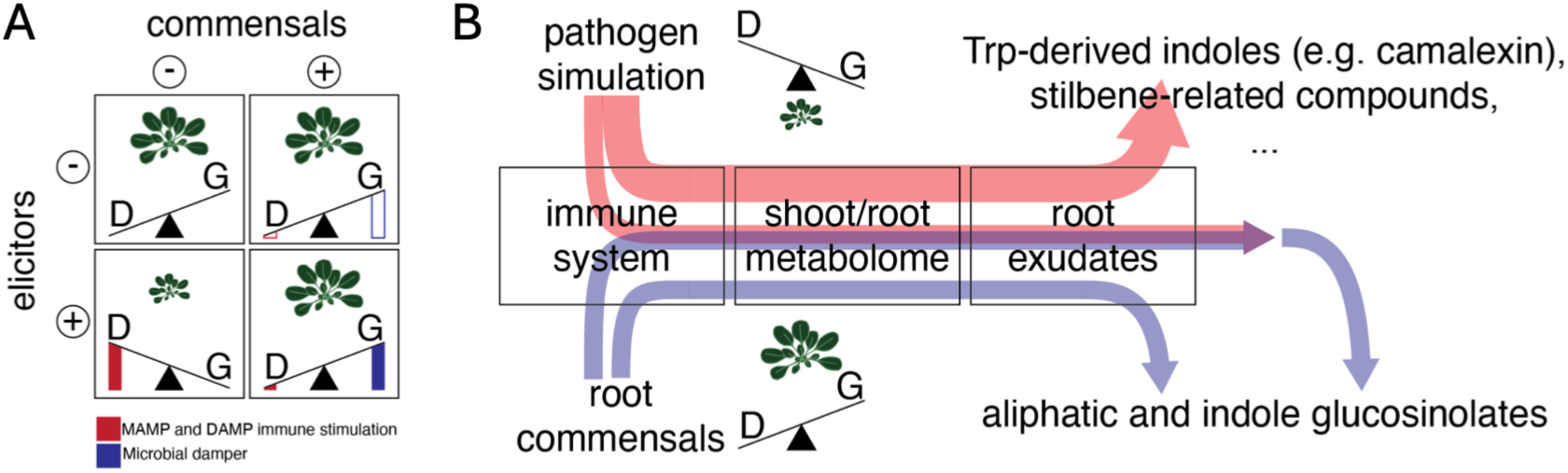
Root commensal communities dampen growth and metabolome responses to immune simulation and thereby, maintain growth-defence homeostasis. **(A**) Growth-defence trade-off and **(B)** metabolome responses of elicitor-stimulated plants in presence and absence of root commensal bacteria. Root-associated commensal communities containing immunogenic MAMPs partially activate plant defence ‘D’ responses, as reflected by increased glucosinolate levels in root exudates, while plant growth ‘G’ is maintained. Even under additional exposure to high levels of pure MAMPs and DAMPs, defence responses are dampened and growth is sustained. Hence, root commensals dampen plant responsiveness to immune elicitors recognised by plant cell surface receptors and shift the growth – defence homeostasis towards growth.

### The underlying cause of metabolite changes in response to elicitors

Prolonged exposure to elicitors suppressed plant growth and extensively rewired primary and secondary metabolite profiles of tissues and exudates (**Figs. 1-4**). These responses, at least in part, reflect key immune-associated processes, like reduced photosynthesis and protein synthesis, increased carbohydrate catabolism, altered defence signalling, and the induction of secondary defence metabolites (Kliebenstein, 2016; Li et al., 2016; Rojas et al., 2014). For example, the reduction of sugars in shoots, roots and exudates indicates photosynthesis downregulation. Similarly, increased amino acid levels in exudates (**Fig. 4**) may be due to a metabolic backlog caused by growth reduction (Halford et al., 2012; Lea et al., 2007). This is supported by high levels of asparagine in roots and root exudates, which accumulates as a nitrogen storage in plant tissues under reduced protein synthesis upon pathogen stress (**Fig. 4**, **Fig. S5B;** Halford et al., 2012; Lea et al., 2007). Additionally, fluxes in amino acids could also be due to their roles as precursors for various defence or immune signalling compounds. For example, changes in lysine and related compounds (**Fig. 4**) in exudates suggest involvement of N-hydroxypipecolic acid, a long-distance defence signal (Hartmann and Zeier, 2018), in exudate/root elicitor responses. Reduced phenylalanine and tyrosine levels may be due to the enhanced phenylpropanoid synthesis (**Figs. 3**, **4**) while increased exudation of tryptophan, camalexin and other tryptophan-derived indoles may likewise indicate an increased flux into indole metabolites known to accumulate in plant tissues upon immune stimulation and for their contribution to plant defence (Böttcher et al., 2014; Cabre et al., 2024; Lassowskat et al., 2014; Millet et al., 2010; Somssich et al., 2025; Stahl et al., 2016). In exudates, these patterns suggest that exudation largely mirrors tissue-level responses. Consistent with this, metabolite intensities in exudates and roots often followed the same trends (**Fig. S15**). However, some metabolites, such as scopoletin, exhibited opposite patterns in exudates and roots, indicating that there is no general leakage of root tissue metabolites into the rhizosphere.

### Differences in defence signatures in exudates between elicitors and commensals

We show that exudate responses to elicitors and commensals overlap mainly in a few metabolites that respond negatively to both treatments, but that each condition leads to the accumulation of mostly distinct sets of secondary defence metabolites (**Fig. 4**, **Fig. 7B**). The overlap in exudate responses can be interpreted as an overlap in PTI activation through MAMPs present in bacterial communities and the elicitor treatment. This would be analogous to the “general non-self response” reported in leaves, where colonisation with phyllosphere bacteria leads to transcriptomic and metabolomic responses that overlap with pure MAMP-induced PTI (Keppler et al., 2024; Maier et al., 2021). In accordance with this, we found increased levels of indole-3-carboxylic acid, which is one of the core metabolites associated with the general non-self response in leaves, in exudates in response to both elicitors and commensal bacteria. Similarly, under both conditions, the coumarin scopoletin was reduced in exudates, which may reflect active immune responses in several ways. First, coumarins contribute to iron acquisition (Stassen et al., 2021), while MAMPs can suppress iron deficiency responses, including coumarin exudation (Cao et al., 2024). Second, reduced scopoletin levels may result from its incorporation into lignin following increased lignification during immune activation (del Río et al., 2022). Third, lower scopoletin levels in exudates may reflect its potential role in root-to-shoot immune signalling (Stassen et al., 2021).

On the other hand, the presence of distinct sets of defence-associated secondary metabolites between elicitor treatment (i.e., camalexin, other indoles, phenylpropanoids) and the presence of commensals (i.e., aliphatic and indole glucosinolates) suggests not only quantitative but also qualitative differences in immune outputs between the two conditions. This agrees with a nuanced regulation of PTI, depending on the type and number of detected elicitors (Bjornson et al., 2021; Cabre et al., 2024), rather than the classical notion of PTI where multiple signals converge into the same response. Here, the DMC9 community comprised strains carrying known immunogenic MAMPs (Joller et al., 2026) but likely presented a lower overall abundance of these patterns, also contained non-immunogenic patterns that may interfere with the perception of immunogenic MAMPs by occupying the same receptors (Stevens et al., 2024), and lacked DAMPs compared with the elicitor mix used to artificially induce immune responses. Hence, even in the absence of bacterial modulation of plant immunity, varying degrees of plant surface receptor activation could explain qualitative differences in exuded secondary defence metabolites in response to elicitors vs. commensals.

### Bacteria as modifiers of the exudate landscape

Considering exudation changes in the presence of commensal communities is not straightforward, as they might reflect alterations in plant metabolism or production/degradation by associated bacteria. For example, reduced scopoletin in exudates in the presence of commensals may also simply reflect bacterial degradation instead of a change in plant metabolism (Gu et al., 2023; Thoenen et al., 2024). Some of the metabolites increased in the presence of commensals could also be of bacterial origin. Xanthine, for example, is a metabolite that we have previously associated as an exudate metabolite associated with the presence of bacteria that is likely of bacterial and not plant origin (Joller et al., 2026), although the distinction between plant- and microbe-derived compounds remains challenging, except for compounds that are only produced by one of the two organisms.

A curious finding was that two distinct root-associated microbial communities sharing only one abundant taxon (microbial soil extract-derived and DMC9) induced convergent exudate responses (**Figs. 2, 4**). One explanation is that plant-derived carbon is channelled into similar bacterial metabolic pathways, resulting in the accumulation of the same compounds in exudates despite differences in community composition. Alternatively, structurally distinct bacterial metabolites may have been taken up by the plant and subsequently metabolised (Türksoy et al., 2025). Importantly, plant metabolism and exudation in the presence of commensals are also influenced by “active” bacterial modulation of plant responses through, e.g., the production of phytohormones or secreted effectors that interfere with plant signalling (Levy et al., 2018; Nakano et al., 2022; Ofek-Lalzar et al., 2014). From that perspective, convergent exudate landscapes in the presence of different bacterial communities could indicate that commensal bacterial communities shape exudation in a way that is generally favourable for bacterial establishment and survival.

### Bacteria as modifiers of plant immunity

In our setup, the observed near-complete suppression of elicitor-induced growth reduction and metabolic responses by both microbial soil extract-derived and DMC9 communities (**Figs. 1-4**, **Fig. 7A**) likely presents such a modification of plant responses by bacteria. Since, at least in the case of the DMC9, the suppression of responses to elicitors was not caused by elicitor degradation (**Fig. 6**), we hypothesise that communities acted on plant PTI recognition and/or signalling.

The persistence of a residual response to elicitor treatment of inoculated plants (**Figs. 2, 3**) suggests that the suppression was either incomplete, spatially restricted, restricted to specific signalling branches, or occurred only after immune activation had already been initiated, i.e., did not act on early PTI. These hypotheses could be tested by studying microbial molecules impacting PTI, studying colonization patterns on the root system, investigating the presence of microbial compounds affecting plant hormone signalling, and the timing of the response.

The prevalence of elicitor-response suppression by both the DMC9 and soil extract-derived communities suggests that the capacity to modulate basal plant immunity is a common and dominant trait of root-associated bacterial communities. This is consistent with studies showing that suppression of growth inhibition induced by individual MAMPs or DAMPs is widespread among root-associated bacteria (Eastman et al., 2024; Ma et al., 2021). However, the prevalence of this trait at the community level has remained unclear. For example, Ma and colleagues found that adding individual immune-suppressive strains to small communities of non-suppressors resulted in intermediate phenotypes, whereas Ordon and colleagues (2025) showed that a single suppressive strain could render a mini-SynCom of non-suppressors fully suppressive. Our results suggest that PTI modulation is the rule rather than the exception in root-associated communities. Moreover, the observed synergies in PTI modulation indicate that this capacity does not necessarily depend on individual immune-suppressive strains.

Whether the reduced responsiveness to elicitors is deleterious for plants remains to be investigated. But these microbial feedbacks on plant immunity are likely beneficial as they may prevent autoimmunity and maintain growth-defence homeostasis (Cheng et al., 2024; Eastman et al., 2024; Lv et al., 2022; Ma et al., 2021; Song et al., 2023; Yu et al., 2019b). If plants have evolved as holobionts that can rely on their microbiome for first-line pathogen defence (Pieterse, 2025; Vannier et al., 2019), microbial suppression of plant immunity represents an extension of the recently proposed “microbial damper” framework, in which plant-associated microbes buffer growth–defence trade-offs by simultaneously enhancing nutrient acquisition and pathogen resilience (Liu et al., 2026; **Fig. 7A**). The effect certainly warrants further exploration in the context of plant microbiome dysbiosis, disease and microbiome homeostasis. This could be approached by systematically exploring microbiome establishment and disease progression in plants inoculated with communities with or without strains with immune-modulating capacities.

## Materials and Methods

### Plant growth conditions

Arabidopsis Col-0 seeds were surface-sterilised in 70% (v/v) ethanol for 5 min, 12 min in 10% (v/v) bleach and rinsed 4x in sterile ultrapure water. Seeds were sown on 0.5×Murashige and Skoog (MS) (M0221.0050, Duchefa) plates supplied with 1% (w/v) phytoagar (P1003.1000, Duchefa) and adjusted to pH 5.7. Plates were stratified for 3 – 4 days in the dark at 4°C and placed vertically in a phytochamber (Percival, CFL Plant Climatics, Wertingen, Germany) set to short days with 10 h light (220 µmol m^−2^ s^−1^, 21°C), and 14 h darkness (18°C).

### Preparation of microbial inocula

DMC9 strains (Chinchilla et al., in preparation) were cultured on tryptic soy agar (TSA: TSB, 22092, Sigma-Aldrich with 1.5% agar, A1296 Sigma-Aldrich; F041, F042, F112, F125, F201, F233, F242, F247) or Luria/Miller agar (LB, X968.3, Carl Roth with 1.5% agar, A1296 Sigma-Aldrich; F004). Plates were incubated up to one week at 28°C. The DMC9 mix was prepared as described previously (McLaughlin et al., 2023). Single strains were mixed in equal volumes and inoculated at a final OD_600_ of 0.002 in 0.5×MS. The same volume of 0.5×MS was added to axenic controls.

Microbial soil extracts (SE) were obtained by mixing 45 g of a 2 mm sieved Swiss agricultural soil with 1 L of sterile water followed by stirring for 30 min and sedimentation of larger soil particles for 10 min. The supernatant was concentrated on a 0.2 µM filter and resuspended in 35 mL 0.5×MS by vortexing with an intermittent 5 min sonication step. This suspension was centrifuged for 2 min at 500 g and diluted 100× in 0.5×MS before inoculation. Sterile-filtered 100× diluted soil extracts were used for axenic controls.

The sterility of axenic samples and colony-forming units (CFU) of inoculated samples were tested by spotting dilutions on TSA. For soil extracts, TSA was complemented with 100 µg mL^−1^ cycloheximide to suppress fungal growth. CFU in soil extract inocula were approximately 100 – 1000× lower compared to DMC9 inocula (∼ 3 × 10^2^ CFU versus ∼ 6 × 10^5^ CFU) but resulted in comparable CFU numbers in microcosm substrate solutions at the end of experiments (**Fig. S16A**). Fresh inoculum was prepared for each nutrient solution exchange. All communities were profiled showing that different time points were comparable (**Figs. S16B, C**).

### Microcosm assays

After 7 d, seedlings were transferred to fresh 0.5×MS agar plates and grown for two more weeks. Microcosms were prepared as described (McLaughlin et al., 2023) with 850 mL glass jars with glass lids (5743922, Weck glass and packaging GmbH, Bonn, Germany) and 150 mL 5 mm glass beads. Microcosms were supplied with 35 mL of 0.5×MS and 3 Arabidopsis plants were added. One day later, microcosms were inoculated with DMC9 or soil extract. Sterility was tested for all microcosms prior to inoculation. After 3 – 4 days, elicitors were applied 2 – 3 times within the following 6 days. For root treatments, growth solutions were replaced with 0.5×MS containing 1 µM flg22 (QRLSTGSRINSAKDDAAGLQIA, Selleckchem, Chinchilla et al., 2006; Felix et al., 1999), 1 µM elf18 (SKEKFERTKPHVNVGTIG, Selleckchem, Kunze et al., 2004), and 5 µM Pep1 (ATKVKAKQRGKEKVSS-GRPGQHN, Selleckchem or Scilight-Peptide, Huffaker et al., 2006) with or without microorganisms. For leaf treatments, elicitors were dissolved in sterile 0.5×MS. Three 10 µL drops were added to three wounded (crushing with sterile tweezers) adult leaves of each plant (**Fig. S17**). For repeated treatments, elicitors were applied to different leaves if possible.

### qPCR with reverse transcription

Plants were grown in microcosms as described above and treated with elicitors 4 d after transfer. Roots were flash-frozen in liquid nitrogen 24 h after treatment and tissues were homogenized with glass beads under liquid nitrogen in 10 s pulses at 30 Hz in a tissue lyser (Retsch® MM400, Haan, Germany). Total RNA was extracted using the Rneasy® Plant Mini Kit (74904, Qiagen, Hilden, Germany) with on-column DNase treatment with the RNase-Free DNase Set (79256, Qiagen, Hilden, Germany) according to the manufacturer’s instructions. RNA quality and integrity were assessed with NanoDrop One (ThermoFisher Scientific, Waltham, MA) and by gel electrophoresis. 1 µg of RNA was processed for first-strand cDNA synthesis using the GoScript^TM^ Reverse Transcriptase kit (A5001, Promega, Madison, USA) following the manufacturer’s instructions. Quantitative PCR reactions contained 10 ng of template cDNA, 1× KAPA SYBR® FAST (KK4611, ROCHE, Basel, Switzerland) and 200 nM of forward and reverse primers and were prepared in technical duplicates. Reactions were performed in LightCycler® 480 (ROCHE, Basel, Switzerland) following the manufacturer’s instructions for cycling conditions with annealing at 60°C. Raw data were processed in LinReg to obtain primer efficiency-corrected values (Ruijter et al., 2009). Normalised relative expressions were calculated in comparison to the expression of the reference gene ExpG (At4g26410). Primers used for qPCR are indicated in **Table S4**.

### Metabolomics

Full methods for sample preparation and analysis are listed in *Supplementary Materials and Methods*. In brief, exudates were collected after a total of 2 weeks in microcosms and 3 – 4 days since the last replacement of elicitor treatments, as described previously (McLaughlin et al., 2023). Roots and shoots of each plant within a jar were harvested separately. Exudates and tissue extracts were prepared for metabolomics analysis as described previously (McLaughlin et al., 2023). The procedures applied for different experiments are indicated in **Table S5**. Metabolomics analyses were performed by FIA-MS or by LC-MS. ClassyFire was used to classify putatively annotated metabolites into chemical classes using the top annotation match and metabolite Kegg IDs converted into international chemical identifiers (InChi; Djoumbou Feunang et al., 2016).

### Bacterial community profiling

Full methods are listed in *Supplementary Materials and Methods*. DNA extraction was performed as described for root bacterial profiles (Joller et al., 2026), and root slurries were used to enumerate CFUs. DNA was extracted from root powders with the QIAGEN® MagAttract® PowerSoil® DNA KF Kit (Qiagen, Germany) and the KingFisher™ Flex™ Purification System (ThermoFisher Scientific, Waltham, MA) following manufacturer’s instructions. The two-step PCR protocol for library preparation was modified from published host-associated microbiome hamPCR (Lundberg et al., 2021). Primer sequences are listed in **Table S6**. Barcodes were added in a second PCR (Janse van Rensburg et al., 2025). Libraries were paired end sequenced on an Illumina MiSeq with the chemistries listed in **Table S7**. The quality of MiSeq reads was checked, barcodes were removed from sequences and primers were removed from demultiplexed data (Martin, 2011). Quality filtering was done according to published protocols (Gfeller et al., 2023) (Oksanen et al., 2024). Taxonomic assignments were performed with the SILVA v132 database (Quast et al., 2013, Wright, 2016).

### Elicitor inactivation assay

The ability of the DMC9 to inactivate elicitors in our experimental conditions was assessed using an adapted seedling growth inhibition assay (Gómez-Gómez et al., 1999). Elicitors (1 µM flg22, 1 µM elf18, and 5 µM Pep1) and DMC9 were mixed in 0.5×MS in the same concentrations as for microcosm assays, including elicitor-free and bacteria-free controls. Four replicates were prepared and incubated for 24 h in 50 mL Erlenmeyer shake flasks at 21°C (daytime temperature in phytochamber) and 180 rpm. Cultures were centrifuged at 4000 g for 5 min and 250 µL of sterile-filtered supernatant were mixed 1:1 with fresh 0.5×MS 2% sucrose (1% final concentration) in a randomised layout in a 48-well plate. One six-day-old seedling was added to each well. Per replicate, 12 seedlings were prepared. Plates were sealed with micropore tape and seedlings were grown for 1 week under short-day conditions before fresh weight determination.

### Screening for suppression of elicitor-induced growth reduction

The method to suppress elicitor-induced growth reduction was adapted from Ma et al. (2021). Briefly, strains were cultured to saturation in TSB at 28°C and 180 rpm up to 48 h and diluted 1:10 for overnight culture. These were washed 3x with 10 mM MgCl_2_ and pelleted by centrifugation at 10’000 g for 5 min. Cell suspensions were adjusted to an OD_600_ of 0.1 and mixed 1:1 for DMC9. 150 µL of bacterial suspensions were added to 50 mL 0.5×MS agar medium at 43 °C and supplied with elicitors at concentrations used in microcosms (1 µM flg22, 1 µM elf18, 5 µM Pep1). Six sterile, 4 d old seedlings were placed per plate. Depending on the experiment, the medium was supplemented with 1% sucrose for seedling germination or 0.5 g L^−1^ 2-(N-morpholino)ethanesulfonic acid (MES) for the assay (Conway et al., 2022). Plates were placed vertically in a phytochamber (see *Plant growth conditions*). After 18 – 20 days, plates were scanned and fresh weights of roots and shoots determined. To enumerate root CFU, root slurries were prepared and plated as described above.

### Statistical analyses

Statistical analyses were performed in R version 4.5.3 in Rstudio (R Core Team, 2026). Student’s t-tests, Kruskal-Wallis tests and Analysis of Variance (ANOVA) were used to assess statistical significance with a significance threshold of *p* < 0.05. Boxplots show the median with first and third quartiles. Hinges extend to 1.5 times the interquartile range of the data. Full methods for metabolomics and amplicon sequencing are listed in *Supplementary Materials and Methods*.

In brief, metabolite signals were kept when median intensities in biological samples were at least 2 times higher compared to experimental or extraction blanks. Ion intensities were normalized by Probabilistic Quotient Normalisation (PQN; Xia and Wishart, 2011) and scaled by autoscaling for multivariate analysis (van den Berg et al., 2006). Heatmaps were based on Ward’s minimum variance method and Permutational Multivariate Analysis of Variance (PERMANOVA) were based on 999 permutations and Euclidean distances (Oksanen et al., 2024). Tukey’s HSD (honestly significant difference) was used for ANOVA post-hoc analysis or Student’s t-tests. Raw *p-*values were corrected for multiple testing using FDR *p*-value correction.

Amplicon sequencing data were rarefied (Weiss et al., 2017). Median reads per sample and rarefaction thresholds used for each experiment are listed in **Table S7** and are visualized in **Fig. S15D**. The microbial load was calculated as the ratio of bacterial ASV abundance to host abundance (Lundberg et al., 2021). Microbial load values were used to calculate Bray-Curits dissimilarities and visualised in Constrained Principal Coordinate Analysis (CAP).

## Data and code availability

The source data and scripts used for the data analysis performed in this study are available on GitHub (https://github.com/PMI-Basel/Joller_et_al_Elicitors_Microbiota). The raw sequencing data are stored at the European Nucleotide Archive (https://www.ebi.ac.uk/ena) under the study accessions PRJEB107228 (experiment 1) and PRJEB123738 (experiments 2 and 3). The raw metabolomics are available on MetaboLights (https://www.ebi.ac.uk/metabolights/).

## Acknowledgements

This work was supported by a Plant Science Centre-Syngenta research fellowship awarded to K.S. and J.S., supporting C.J..

## Author Contributions

C.J., K.S. and J.S. designed the experiments and wrote the manuscript. C.J. performed the experiments. J.W. performed bioinformatics analysis of amplicon sequencing data and protein homology search. N.Z. generated and annotated FIA-MS metabolomics data. G.G. performed LCMS analysis and E. D. annotated the resulting mass spectra. C.J. and J.W. analysed the data. K.S. and J.S. supervised the project.

## Supplementary material

### Supplementary Results

#### Belowground elicitor-treated, inoculated plants retain a weak exudate response

Investigating the hypothesis that elicitor-induced exudate changes may be partially retained under inoculated conditions (**Fig. 2C**), we searched for the metabolite ions that were enriched upon belowground elicitor treatment under both axenic and inoculated conditions when compared to their corresponding non-treated controls (axenic or inoculated). Four out of the 21 elicitor-enriched putative metabolites in axenic conditions remained significantly enriched in exudates of inoculated plants (**Fig. S17A**). These 4 metabolite ions were annotated as asparagine, diaminopimelate, (sn-)glycerol(-3-)phosphor(-1-)inositol and (N-)acetyl-glutamate (**Fig. S17B**), which ranked among the elicitor-responsive metabolites with the strongest log2 fold increases under axenic conditions across all 3 experiments (**Fig. S17C**). Compared with axenic, elicitor-treated conditions, inoculated, elicitor-treated conditions exhibited only intermediate normalised metabolite peak intensities (**Fig. S17B**). Note that (N- )acetyl-glutamate was an exception, as this putative metabolite ion was more abundant under inoculated than elicitor-treated conditions and exhibited a cumulative response to elicitor treatment and inoculation, indicating that this metabolite was responsive to both elicitor treatment and the presence of microbes.

Thus, only three elicitor-responsive exudate metabolite ions retained a detectable, albeit attenuated, elicitor response in the presence of the microbiota. Their persistence may be explained by their particularly strong induction under axenic conditions, especially for asparagine and diaminopimelate. However, other metabolite ions that were also strongly induced by elicitor treatment under axenic conditions, such as the phenylpropanoid piceid, showed a complete loss of elicitor responsiveness in the presence of the microbiota.

#### Marker metabolites associated with shoot metabolic responses to below- and aboveground elicitor treatments

We identified a set of 29 enriched and 30 depleted putative shoot metabolites characteristic of responses to both below- and aboveground elicitor treatments (**Fig. 3C, S4B**). Note that since the high-throughput flow injection analysis mass spectrometry (FIA-MS) approach used to characterise metabolic profiles lacks chromatographic separation and detailed MS/MS characterization, metabolites were putatively annotated solely based on accurate mass and isotopic patterns. The 29 enriched marker metabolites included ions annotated as the defence signalling hormone salicylic acid ((4-)hydroxybenzoate, SA) and related compounds ((5- )nitrodalicylate, salicin, **Fig. S4B**). Additionally, these markers comprised putative secondary defence-associated metabolites such as the indole glucosinolate (4- )methoxyglucobrassicin (Halkier and Gershenzon, 2006), the basic coumarin umbelliferone (Liu et al., 2024; Zaynab et al., 2024), the hydroxycinnamic acid amide coumaroylagmatine (Dobritzsch et al., 2016), brucein, which is structurally closely related to brusatol (Dhokane et al., 2016; Wittek et al., 2014) as well as flavonoid (Chen et al., 2019; Kumar et al., 2024) and alkaloid metabolites. In contrast, the 30 depleted marker metabolites contained several ions annotated as primary metabolites, notably sugars (pentose, tetrose, deoxyhexose), amino acids (asparagine, serine, glycine), pyrimidines (uracil, dihydrouracil, thiouracil, barbiturate) and metabolites related to central lipid metabolism (phosphodimethylethanolamine, mevalonate). Interestingly, many of these metabolite ions responded to elicitor treatment in the opposite direction in roots. For example, SA and (4- )methoxyglucobrassicin were reduced, while asparagine and serine were increased in roots after elicitor treatment. This suggests potential root to shoot/shoot to root fluxes of these metabolites. Metabolite ions that responded in the same direction in roots and shoots included sugars, flavonoids, brucein or coumaroylagmatine. In exudates, only a small fraction of the marker metabolites were detected and they rather followed the trends observed in roots than shoots.

#### Exudate responses specific to belowground elicitor-treatment or the presence of commensals

To determine putative exudate metabolites characteristic of belowground elicitor-induced conditions or of the presence of microbiota, we performed hierarchical clustering of normalised ion intensities for the 49 metabolites that were shared in the exudate data of the three replicated experiments and performed pairwise comparisons to axenic controls (main **Fig. 4**).

Exudate metabolite ions that specifically increased upon elicitor treatment grouped in clusters 3 and 4 (main **Fig. 4**). They included ions annotated as amino acids (tryptophan, histidine, valine, asparagine), metabolites related to lysine metabolism (aminoadipate, diaminopimelate and (2,3,4,5-)tetrahydrodipicolinate), and a metabolite annotated as piceid, a stilbene phenylpropanoid derivative associated with biotic and abiotic stress resilience (Aleynova et al., 2024; Liu et al., 2011). The annotation of a compound as piceid highlights the limitation of nontargeted metabolomic approaches, as Arabidopsis lacks the stilbene synthase (STS), which is required for the conversion of coumaric acid to resveratrol, the aglycon of piceid (Yu et al., 2006). This ion likely corresponds to a structurally related phenylpropanoid compound that is currently missing in metabolomics databases. Of other phenylpropanoids, flavonoid overall intensities also increased in response to elicitor treatment (**Fig. S7**). Flavonoids are a large class of plant secondary metabolites with diverse roles (Saito et al., 2013), including the interaction with root-associated microbiota (He et al., 2022; Jacoby et al., 2018; Kudjordjie et al., 2021). Metabolites that were reduced upon elicitor treatment were carbohydrates, vitamins (pantothenate, (4-)pyridoxate), and the aromatic amino acids tyrosine and phenylalanine (clusters 2,6-8, main **Fig. 4, S7**). Overall, summed amino acid intensities, however, were elevated upon elicitor treatment. Several of these patterns were confirmed by reverse-phase and/or HILIC LC-MS (**Fig. S8-10**). For example, LC-MS highlighted tryptophan-derived indole compounds, including indole-3-carboxylic acid and, putatively, camalexin, among the most prominent features induced in exudates of elicitor-treated plants (**Fig. S8, S9**). Both these indole compounds are known to accumulate in plant tissues and exudates upon immune stimulation and contribute to defence (Böttcher et al., 2014; Somssich et al., 2025; Stahl et al., 2016; Strehmel et al., 2017). LC-MS furthermore supported the reduction of other aromatic amino acids (tyrosine, phenylalanine) and vitamins (**Fig. S10**). Moreover, we detected a feature whose closest database match was resveratrol, the aglycon of piceid, as a putative marker that decreased upon PTI induction (**Fig. S8, S9**). Finally, LC-MS corroborated the differential exudation of lysin-related metabolites (**Fig. S9, S10**). Intriguingly, an ion annotated as the lysin-derived pipecolic acid, a direct precursor of the defence signalling hormone N-hydroxy-pipecolic acid, was reduced in exudates of immune-stimulated plants (**Fig. S9**). Similarly, several benzoic acid-related compounds, including salicylic acid (SA), were reduced in LC-MS exudate profiles of immune-stimulated plants (**Fig. S8**, **S10**).

Exuded metabolites that increased specifically in exudates in the presence of commensals grouped in clusters 2 and 5 (main **Fig. 4**), which included putative metabolites that we have previously linked with exudate responses to DMC9 inoculation and that we also confirmed by LC-MS here (xanthine, (N-)acetyl-glutamate, glutamate, phosphoserine; (Joller et al., 2026). In accordance with our previous results, aliphatic and indole glucosinolates were associated with the presence of commensals (cluster 5, glucohirsutin, (8-)methylthiooctyl glucosinolate, (4-)methoxyglucobrassicin), although this was not consistent across replicates and was significant for (8-)methylthiooctyl glucosinolate only. Nevertheless, LC-MS confirmed significantly higher levels of aliphatic and indole glucosinolate intensities in the presence of commensal microbiota ((7-)methylthioheptyl glucosinolate, (8-)methylsulfinyloctyl glucosinolate, glucobrassicin, neoglucobrassicin). In contrast to elicitor-treated conditions, our analysis did not highlight indoles as prominent exudate features in the presence of microbiota besides indole glucosinolates. An exception was indole-3-carboxylic acid (**Fig. S11**), which is notable as this metabolite has previously been associated with a general non-self-response induced by single non-pathogenic leaf-colonising bacteria (Keppler et al., 2024; Maier et al., 2021).

### Supplementary Materials and Methods

#### Metabolomics

##### FIA-MS sample preparation and analysis

Full methods for sample preparation and analysis are listed in Supplemental methods. In brief, After a total of 2 weeks in microcosms and 3 – 4 days since the last replacement of elicitor treatments, exudates were collected under sterile conditions by replacing the growth medium with 35 mL of an exudate collection solution equimolar to 0.5×MS (20 mM sterile-filtered ammonium acetate) for 2 h at midday as described previously (McLaughlin et al., 2023). Collected exudate solutions were centrifuged at 5’000 g and 4°C for 5 min and stored at -80°C. Roots and shoots of each plant within a jar were harvested separately, weighed and stored at -80°C until further use.

Exudates and tissue extracts were prepared for metabolomics analysis by flow injection – time of flight mass spectrometry (FIA-MS) as described previously with few modifications (McLaughlin et al., 2023). Depending on the experiment, exudates were gently thawed on ice and diluted according to the shoot area with exudate collection buffer (20 mM ammonium acetate) to a total volume of 100 µL or lyophilised and then resuspended according to the root fresh weight in exudate collection buffer, resulting in an approximately 10-fold concentrated sample. The procedures applied for different experiments are indicated in **Table S5**.

Tissue metabolites were extracted in methanol: acetonitrile: ultrapure water 2:2:1 (v/v, MeOH:ACN:H_2_O) from roots and shoots ground to a powder under liquid nitrogen. Powders were extracted twice on ice for 1 h with intermittent vortexing. Extracts were centrifuged at 10’000 g and 4°C for 5 min. The supernatants of both extraction rounds were pooled, dried under vacuum and resuspended in methanol: ultrapure water 1:1 (v/v, MeOH:H_2_O) according to the tissue fresh weight (200 µL per 70 mg of tissue). For metabolite analysis, tissue extracts were diluted 150 times in methanol: ultrapure water 1:1 (v/v, MeOH:H_2_O).

Metabolomics analysis by FIA-MS was performed on a platform consisting of an Agilent 1200 pump coupled to a Gerstel MPS2 autosampler and an Agilent 6550 QTOF mass spectrometer (Agilent, Santa Clara, USA) operating in negative ionisation mode with settings as published (Fuhrer et al., 2011). Briefly, the mobile phase supplied at a rate of 150 µL min^−1^ consisted of isopropanol:water 60:40% (v/v) buffered with 5 mM ammonium fluoride. The mobile phase was supplemented with homoserine and Hexakis(1H, 1H, 3H-tetrafluoropropoxy)-phosphazine for online mass axis correction. Mass spectra in the range of 50-1000 *m/z* were recorded at a frequency of 1.4 spectra s^−1^ using the highest available resolving power. Source temperature was set to 325°C, with 5 L min^−1^ drying gas and a nebulizer pressure of 30 spig. Fragmentor, skimmer, and octupole voltages were set to 175 V, 65 V, and 750 V, respectively. Samples were injected in a randomised order with blank injections between different sample groups (exudates versus tissues) to limit sample carry-over from high- to low-concentrated samples. Quality controls (QC) consisted of technical blanks (exudate collection buffer and tissue extract reconstitution buffer), sample pools and a standard mixture of 1 µM amino acids.

Spectral data was processed and annotated as published (Fuhrer et al., 2011; Joller et al., 2026). Importantly, as we did not employ chromatographic separation or in-depth MS/MS characterization, it is not possible to distinguish between compounds with identical molecular formula. The confidence of the annotation reflects Level 4. ClassyFire was used to classify putatively annotated metabolites into chemical classes using the top annotation match and metabolite Kegg IDs converted into international chemical identifiers (InChi; Djoumbou Feunang et al., 2016).

##### LC-MS sample preparation and analysis

Exudate samples from elicitor-treated plants (set 1) and plants inoculated with a microbial soil extract (set 2) used for liquid chromatography-mass spectrometry (LC-MS) were harvested from additional experiments and analysed by LC-MS separately. The methods applied for these two experiments and how the setups differed from the main manuscript are outlined below.

#### Set 1 LC-MS analysis of exudates from elicitor-treated plants

Axenic plants were pre-grown and transferred to microcosms as outlined in the main manuscript. Instead of 3 times, they were treated twice with elicitors at 3 and 6 days after transfer to microcosms and exudates were harvested on day 7. The following parameters were adapted in the exudate sampling protocol to increase the concentration of exudate samples for LC-MS: increased exudation collection time, sample volumes and number of plants per microcosm to 8 h (during the day), 30 mL and 5 plants, respectively. Larger exudate volumes were subsequently dried via lyophilisation and resuspended according to root fresh weight in a minimum of 250 µL of mobile phase used for LC-MS. Note that for this procedure, exudates were collected in ultrapure water instead of 20 mM ammonium acetate. This resulted in approximately 80-110x concentrated samples (depending on the root weight). Dried blank exudates (microcosms without plants) were resuspended in the lowest volume used for exudate resuspension.

Untargeted reverse-phase metabolomics was performed according to Defossez and colleagues (2023) with minor adjustments (Defossez et al., 2023). A 2.5 µL volume of the extract was injected into an Acquity UPLC I-Class (Waters) interfaced with a Synapt XS QTOF (Waters) equipped with an electrospray ionization (ESI) source operating in negative (ESI-) ionization mode. Chromatography was done on a Waters Acquity UPLC™ HSS T3 column (100 × 2.1 mm, 1.8 μm) at 40°C with mobile phases consisting of H_2_O + 0.05% formic acid (solvent A) and acetonitrile + 0.05% formic acid (solvent B). A gradient from 0 to 100% B in 5.0 min followed by a hold at 100% B for 2.0 min at a flow rate of 0.5 mL min^−1^ was applied. MS detection was performed using data-dependent acquisition (DDA). The mass range for both MS and MS/MS was 50-1200 Da. Scan times for MS and MS/MS were 0.1 and 0.05 s, respectively. The top 7 precursor ions were selected for MS/MS with an intensity threshold of 15000 counts per second. An exclusion list of the 150 most intense background ions was generated from a blank sample run just before the plant samples, and a dynamic exclusion of 1.5 s was applied after each MS/MS acquisition. For MS/MS acquisition, a ramped collision energy of 5-40 V (at *m/z* 50) and 20-70 V (at *m/z* 1200) was set. The entire system and method were controlled by MassLynx 4.2 (Waters). Raw profile data were centroided and further converted to MzML using the microapp DataConnect (Waters). We used MZmine 4.5 for feature detection, deconvolution, and alignment of DDA (data-dependent acquisition) data, with noise thresholds set to 2000 for MS1 and 50 for MS2 (Schmid et al., 2023). The resulting peak table and MS/MS spectral data were exported and annotated using SIRIUS 6.2 (Dührkop et al., 2019), including CSI:FingerID for structural identification and CANOPUS for the prediction of compound classes, superclasses, and biosynthetic pathways. Taxonomically informed reannotation of molecular features was performed using the Tima R package version 2.11.0 (Rutz, 2024) and chemical diversity clusters were visualized in Cytoscape.

For semi-targeted HILIC metabolomics, the setup was the same as above except that the column was an Atlantis Premier BEH Z-HILIC (100 × 2.1 mm, 1.7 μm) maintained at 30°C and mobile phases were H_2_O + 0.05% formic acid + 10 mM ammonium formate (A) and acetonitrile + 0.05% formic acid (B). The gradient started at 95% B and linearly increased to 50% B in 10 min. The flow rate was 0.4 mL min^−1^. The MS conditions were identical to those above except that the mass range was 50-600 Da and the top 5 precursor ions were selected for MS/MS in DDA. An in-house database of 98 compounds for which reference standards were available was used for compound annotation (**Table S8**).

#### Set 2 LC-MS analysis of exudates from plants colonised with a microbial soil extract

Plants were pre-grown on plates, transferred to microcosms (3 plants per microcosm) and inoculated with a microbial soil extract using soil from the same Swiss agricultural site as described in the main manuscript but with adapted growth chamber settings (10 h light, 220 µmol m^−2^ s^−1^, 28°C and 14 h darkness 25°C for pre-growth and the first 3 days in microcosms; standard growth chamber parameters for the remaining 5 days in microcosms). Exudates were harvested after a total of 8 days in microcosms for 2 h in 35 mL of exudate collection solution (20 mM sterile-filtered ammonium acetate) at midday as outlined in the main manuscript. Exudates from two microcosms were pooled, lyophilised and resuspended according to root fresh weight in a minimum of 146 µL of mobile phase used for LC-MS. This resulted in approximately 80-200x concentrated samples (depending on the root weight). Dried blank exudates (microcosms without plants) were resuspended in the lowest volume used for exudate resuspension.

For untargeted reverse-phase metabolomics, parameters were identical to those applied to set 1 except that the UHPLC gradient went from 0% to 100% B in 10.0 min, and 1.0 µL was injected onto the column. For untargeted HILIC metabolomics, only the injection volume differed (1 µL *vs* 2.5 µL). Ions were putatively annotated using the same pipeline as for set 1 with the exception that we used MZmine version 4.8 and SIRIUS version 6.4.

#### Statistical analyses of metabolomic data

To remove metabolite background noise, peak tables were filtered to only contain metabolites whose median intensities in biological samples were at least 2 times higher than the median intensities in experimental blank samples (unplanted microcosms for exudates) or extraction blanks MeOH:H_2_O 1:1 for tissues). To remove ions associated with belowground elicitor treatments, exudate peak tables were additionally filtered against unplanted, elicitor-treated microcosm samples using the same formula. Exudate and tissue ion intensities were normalized by Probabilistic Quotient Normalisation (PQN; Xia and Wishart, 2011) and for multivariate analysis, metabolites were scaled by autoscaling (van den Berg et al., 2006).

To visualise the variation in metabolite profiles between experimental groups, Principal Component Analysis (PCA) was performed. Heatmaps were created using ComplexHeatmap (Gu, 2022) and Ward’s minimum variance method for hierarchical clustering of metabolites and samples. The appropriate number of metabolite clusters was estimated using the elbow method and k-means. The effect of experimental factors on metabolite composition was quantified using Permutational Multivariate Analysis of Variance (PERMANOVA) with 999 permutations and Euclidean distances with the adonis function from the vegan R package (Oksanen et al., 2024). For univariate analysis, PQN-normalised metabolite ion intensities were compared using ANOVA with Tukey’s HSD (honestly significant difference) for post-hoc analysis or Student’s t-tests. Raw *p-*values were corrected for multiple testing using FDR *p*-value corrections.

#### Bacterial community profiling

##### DNA extraction

We proceeded as previously described to obtain root bacterial profiles (Joller et al., 2026). In short, plants were gently taken out of microcosms and cut at the root – shoot junction. 1 – 2 out of 3 roots per microcosm were kept for microbiome analysis, whilst the remaining tissues were stored away for other purposes. Loosely adhering microbes were removed from roots by tapping them dry with paper towels. Then a slurry was created for CFU enumeration and community sequencing by beating roots with 750 µL of MgCl_2_ 10 mM and sterile glass beads (∅ 1.7 – 2.1 mm) in a Silamat® S6 (Ivoclar Vivadent, CH) at 50 – 60 Hz for twice 30 s. Root slurries were kept on ice between bead beating to avoid sample heating. After serial dilutions, the root slurries were stored at -80°C, lyophilized and ground to a powder under liquid nitrogen. DNA was extracted from root powders and pelleted inocula in 96-well plates with the QIAGEN® MagAttract® PowerSoil® DNA KF Kit (Qiagen, Germany) and the KingFisher™ Flex™ Purification System (ThermoFisher Scientific, Waltham, MA) following manufacturer’s instructions. DNA concentrations were measured with the AccuClear® Ultra High Sensitivity dsDNA Quantitation Kit (Biotium, Fermont, USA) and adjusted to 2 ng µL^−1^ with a Myra Liquid Handler (Bio Molecular Systems, Upper Coomera; Australia).

##### Library preparation

The two-step PCR protocol for library preparation was modified from published host-associated microbiome hamPCR (Lundberg et al., 2021). The bacterial 16S V5 – V7 variable gene region and a host-specific *GIGANTEA* (AT1G22770.1) gene sequence were amplified in a first, 10-cycle PCR performed with settings as published in previous work (Janse van Rensburg et al., 2025). PCR reactions contained up to 10 ng of DNA, 0.8× Platinum™ II Hot-Start PCR Master Mix (14000013, ThermoFisher Scientific, Waltham, USA) and 300 nM of each primer. Primer sequences are listed in **Table S6**. After PCR clean-up with the ChargeSwitch® PCR Clean-Up Kit (Invitrogen, Waltham, USA) on the KingFisher™ Flex™ Purification System (ThermoFisher Scientific, Waltham, USA), barcodes were added to amplicons in a second 25-cycle PCR, consisting of 5 µL purified PCR product, 0.8× Platinum™ II Hot-Start PCR Master Mix (14000013, ThermoFisher Scientific, Waltham, USA) and 400 nM Fluidigm Access Array barcoding primers (Standard BioTools, CA, USA). Again, conditions of the second PCR corresponded to previously published settings (Janse van Rensburg et al., 2025). The final PCR product was purified as before and quantified using the AccuClear® Ultra High Sensitivity dsDNA Quantitation Kit (Biotium, Fermont, USA). 100 ng of each sample was taken to create library sample pools. Libraries were paired end sequenced on an Illumina MiSeq instrument at the NGS platform of the University of Bern (https://www.ngs.unibe.ch) with the chemistries listed in **Table S7**.

##### Bioinformatics

The quality of MiSeq reads was checked with FastQC v0.11.8 (Babraham Institute, Cambridge, United Kingdom). Barcodes were removed from sequences and written to sequence headers by the sequencing platform. Primers were removed from demultiplexed data using cutadapt v3.4 (Martin, 2011). We followed previously published methods (Gfeller et al., 2023) for quality filtering, read merging and amplicon sequence variant (ASV) inferring with the dada2 package v1.26.0 (Oksanen et al., 2024) in R v4.2.0 (R Core Team, 2024). Taxonomic assignments were performed using the naïve Bayesian classifier with a DADA2-formatted version of the SILVA v132 database (Quast et al., 2013), and further refined with the IDTAXA classifier utilizing the SILVA r138 2019 via DECIPHER v2.26.0 (Wright, 2016). Assignments were replaced wherever IDTAXA assigned more taxonomic levels than the naïve Bayesian classifier. ASVs assigned as Eukarya were aligned with the *GIGANTEA* sequence (AGAGTATGGAGCTGGGATTGACTCGGCAATTAGTCATACGCGCCGAATTTTGGCAATCCTAGAGGCACTCTTTTCATTAAAACCATCTTCTGTGGGGACTCCATGGAGTTACAGTTCTAGTGAGATAGTTGCTGCGGCCATGGTTGCAGCTCATATTTCCGAACTGTTCAGACGTTCAAAGGCCTTGACGCATGCATTGTCTGGGTTGATGAGATGTAAGTGGGATAAGGAAATTCATAAAAGAGCATCATCATTATATAACCTCATAGATGTTCACAGCAAAGTTGTTGCCTCCA) and discarded if the sequence similarity was < 99%. This yielded a single GIGANTEA ASV, designated as ‘host’. Remaining ASVs annotated as Eukarya and ASVs annotated as Archaea, Cyanobacteria or Mitochondria were removed. ASVs were attributed to DMC9 strains if their sequences matched 100% with the 16S V5–V7 gene amplicon sequences of a given strain (Joller et al., 2026).

##### Statistical analyses of amplicon sequencing data

Statistical analyses of amplicon sequencing data were performed using vegan (Oksanen et al., 2024) and phyloseq (McMurdie and Holmes, 2013) R packages. The data were rarefied to account for differences in sequencing depths between sample groups (Weiss et al., 2017). Median reads per sample and rarefaction thresholds used for each experiment are listed in **Table S7**. Rarefaction curves show that the sequencing depth was sufficient to cover the diversity of the data (**Fig. S15D**). The microbial load was calculated as the ratio of bacterial ASV abundance to host abundance (Lundberg et al., 2021). Microbial load values of individual amplicon sequencing variants (ASVs) of the soil extract-derived community and individual strains of the DMC9 were used to calculate Bray-Curits dissimilarities, which were visualised in Constrained Principal Coordinate Analysis (CAP). Effects of experimental factors on Bray-Curits dissimilarities were quantified by PERMANOVA with 999 permutations.

### Supplementary Figures

**Fig. S1.**
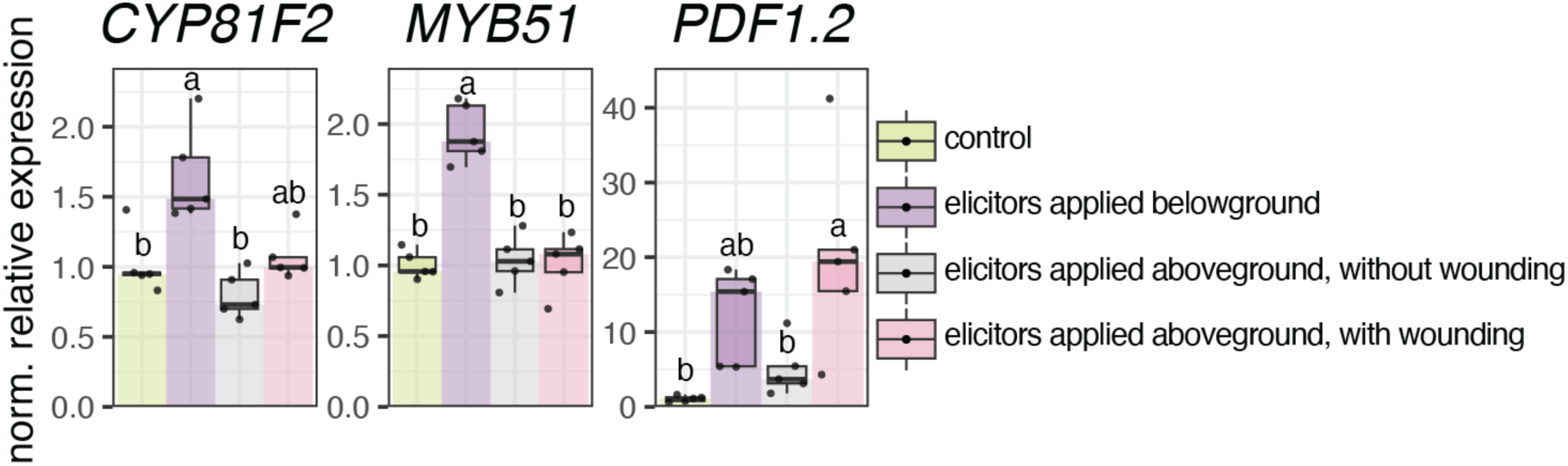
Elicitor treatment induces defence marker genes in roots. Axenic plants grown in glass microcosms were mock treated (green, ultrapure water) or treated with elicitors (1 µM flg22, 1 µM elf18, and 5 µM Pep1) belowground (purple) or aboveground as drops on wounded (pink) or unwounded (grey) leaves. The plot shows normalised relative expression levels of defence-associated genes in roots 24 h after elicitor treatments. Single data points of five jars with three pooled plants are shown (N = 5). Significant differences between treatments are indicated with letters (one-way Analysis of Variance (ANOVA) and Tukey’s Honestly Significant Difference (HSD); *p-*values: *CYP81F2* = 0.005, *MYB51* = 1.7 1 × 10^−6^, *PDF1.2* = 9.5 × 10^−4^).

**Fig. S2.**
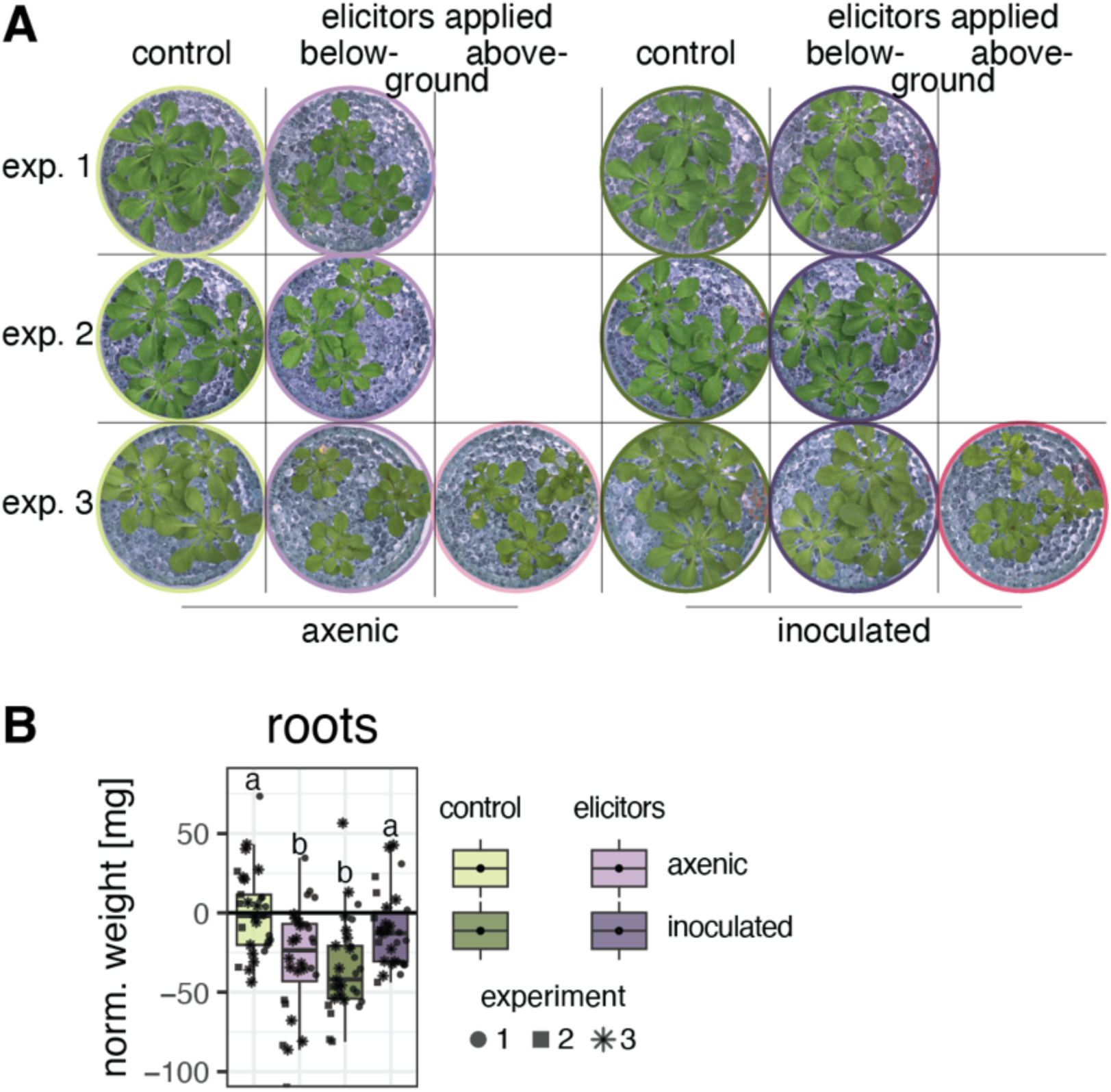
Elicitor treatment induces growth reduction under axenic conditions. Axenic plants (light colours) and plants root-inoculated with either a microbial soil extract (experiment 1, N = 10) or the DMC9 (experiments 2 and 3, exp. 2, N = 5; exp. 3, N = 14; dark colours) in glass microcosms were mock-treated (green, ultrapure water) or treated with elicitors (purple, 1 µM flg22, 1 µM elf18, and 5 µM Pep1) directly to the growth medium (belowground). **A** Representative pictures of Arabidopsis rosettes in microcosms. **B** Differences in normalized root weights in response to elicitor treatments and inoculation from the three experiments. Tissue weights were normalized within experiments by subtracting mean axenic control values. Plotted data points correspond to the sum of three plants per microcosm. Significant differences between treatments are indicated with letters (three-way ANOVA and Tukey’s HSD, *p-*values: elicitors= 0.01, inoculation = 0.04, elicitors:inoculation = 1 × 10^−6^, experiment = 0.02).

**Fig. S3.**
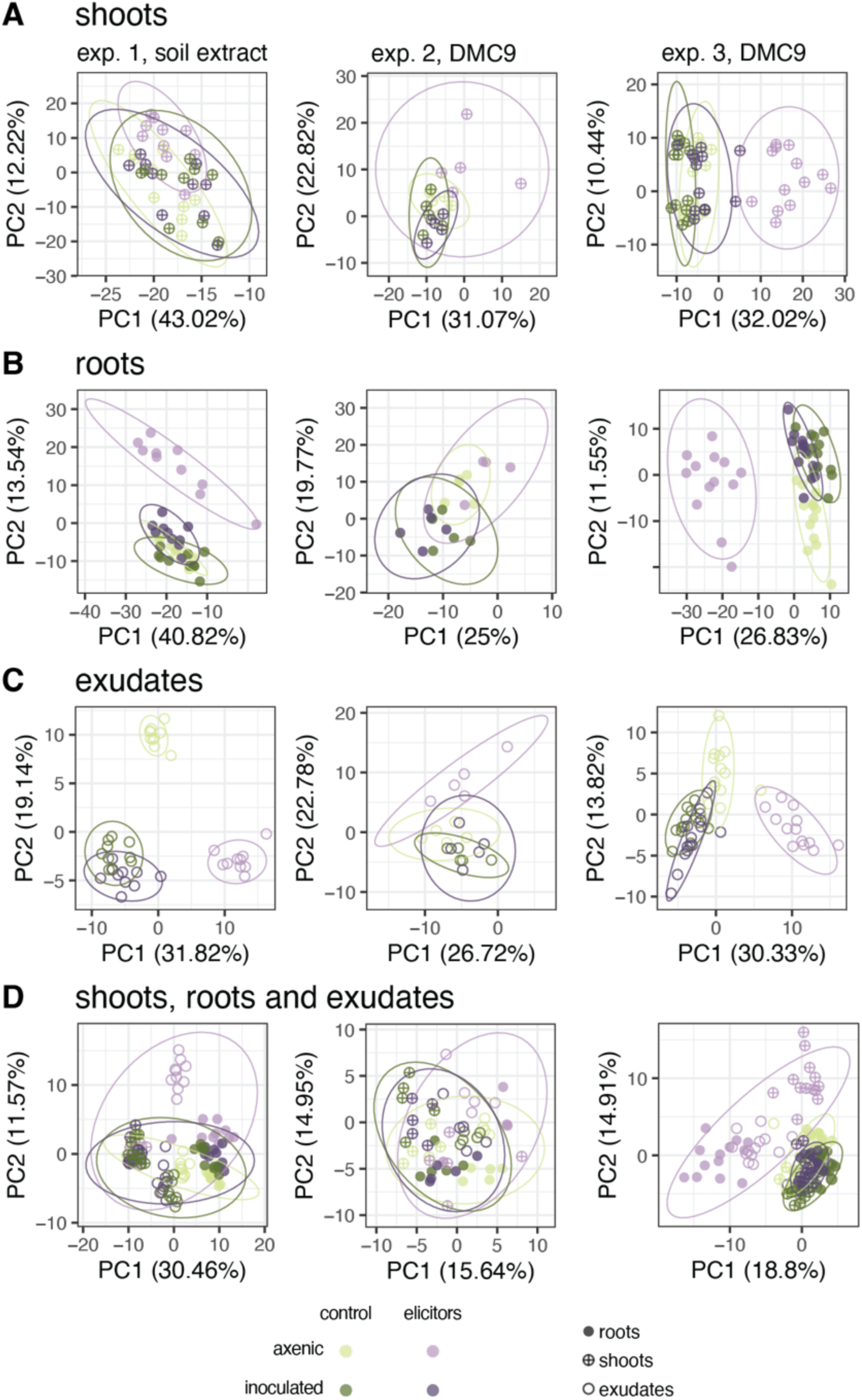
Shoot, root and exudate metabolome shifts in response to elicitor treatment and inoculation are significant and comparable between independent experiments. Principal component analysis (PCA) based on Euclidean distances and normalised metabolite intensities of A shoot, B root and C exudate metabolic profiles after belowground elicitor treatments (1 µM flg22, 1 µM elf18, and 5 µM Pep1, green: control, purple: elicitors) and inoculation (axenic: light colours, inoculated: dark colours). The analysis was done on filtered exudate and tissue metabolite lists (the number of metabolites per data set is listed in Table S2). Ellipses represent 95% confidence intervals (exp. 1 N = 10, exp. 2 N = 5, exp. 3 N = 14).

**Fig. S4.**
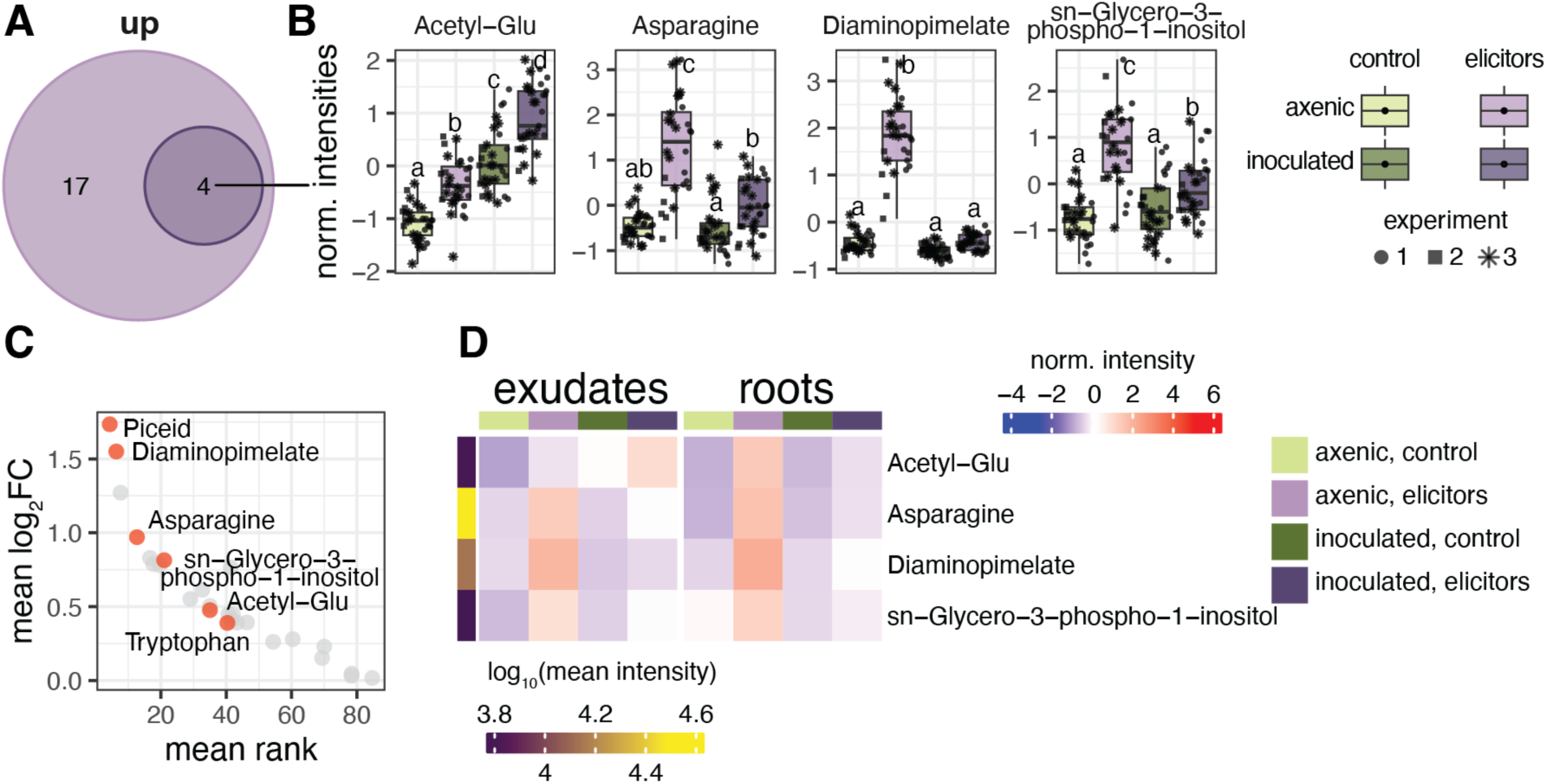
Subtle exudate elicitor responses in the presence of microbiota. Comparison of metabolites with a significant increase upon belowground elicitor treatments (1 µM flg22, 1 µM elf18, and 5 µM Pep1) under axenic (light colours) and inoculated conditions (dark colours) across three experiments (exp. 1: soil extract, exp. 2 and 3: DMC9; exp. 1 N = 10, exp. 2 N = 5, exp. 3 N = 14). The analysis is based on metabolites found in exudates above threshold values across experiments (49 metabolites). **A** Euler diagram showing the number of metabolites significantly increased in axenic or inoculated root elicitor-treated exudate metabolomes in pairwise comparisons to their respective untreated controls (axenic or inoculated; two-way ANOVA considering the factors *elicitors* and *experiment* with FDR *p-*value correction, *p*_adjusted_<=0.05). **B** Boxplot showing normalised intensities of the four shared metabolites highlighted in A across all experimental conditions. Symbols indicate different experiments. Letters show significant differences between treatments (ANOVA with FDR *p*-value correction and Tukey’s HSD for post-hoc analysis, *p*_adjusted_<=0.05). **C** Dot plot of the mean log2 fold change against the mean ranked log2 fold change of axenic elicitor-treated versus axenic untreated conditions across experiments for metabolites increased under axenic elicitor-treated conditions (mean of the 3 experiments; a rank of 1 means that the metabolite had the strongest intensity change of all metabolites in response to the elicitor treatment). Metabolites depicted in A, B and D as well as piceid (representing the upper significant ranks) and tryptophane (representing the lower significant ranks) are highlighted in red. **D** Unclustered heatmap showing mean normalised intensities (with scaling) of selected metabolites in exudates and roots. The bar on the left of the heatmap indicates unscaled log_10_ metabolite peak intensities (abundance) averaged across all samples.

**Fig. S5.**
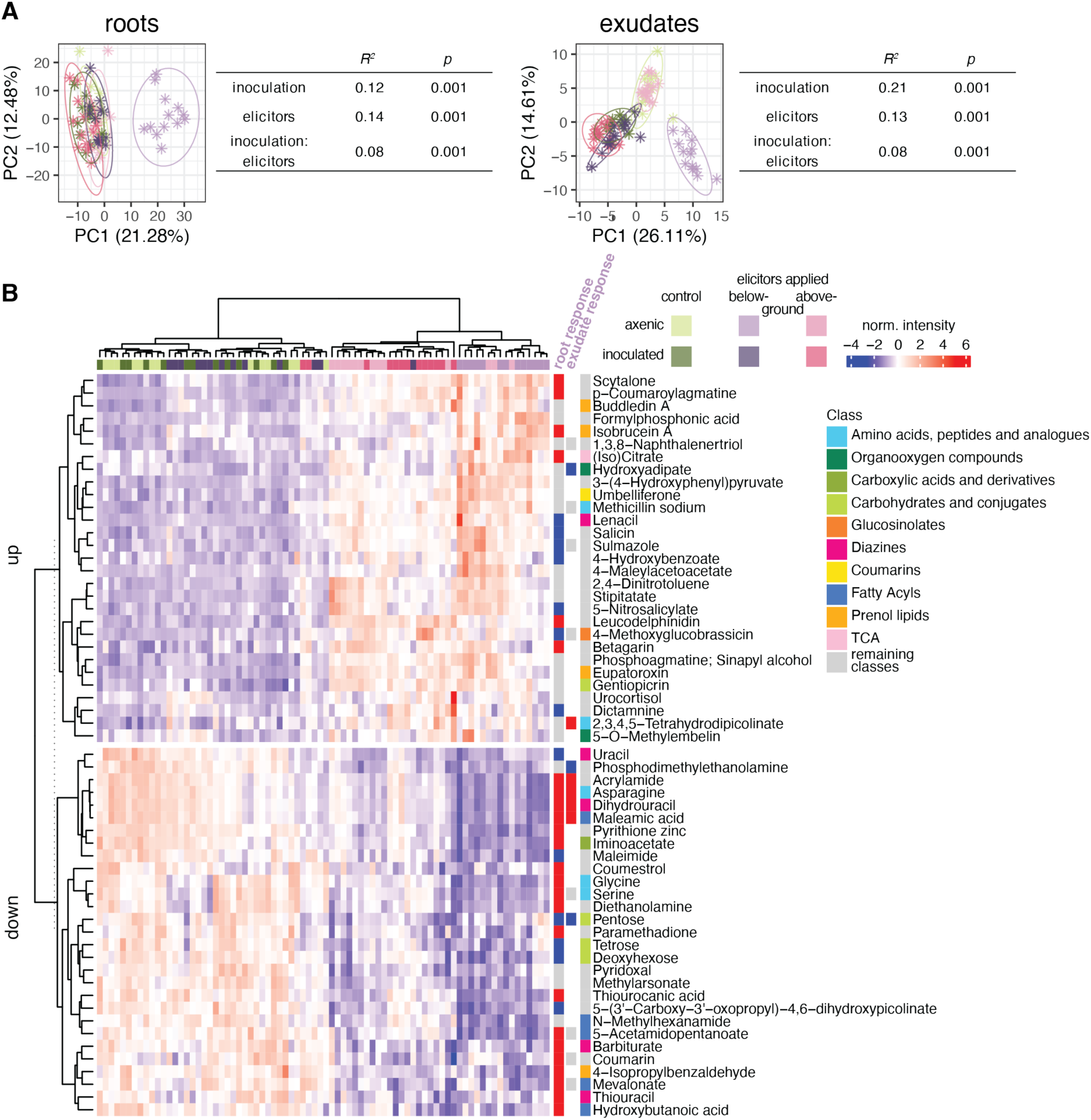
Exudate and root metabolic profiles and normalised intensities of shoot elicitor marker metabolites in shoot metabolic profiles across all samples of exp. 3. Metabolic responses to elicitor treatments (1 µM flg22, 1 µM elf18, and 5 µM Pep1, green: control, purple: belowground, pink: aboveground) and inoculation (axenic: light colours, inoculated: dark colours; exp. 3: DCM9, N = 14). A PCA and PERMANOVA based on Euclidean distances and normalised metabolite intensities of root (left) and exudate (right) metabolic profiles using metabolites found above threshold values in roots (555 metabolites) and exudates (112) in exp. 3. B Heatmap based on hierarchical clustering (Ward’s method with Euclidean distances) of normalised shoot elicitor marker metabolite intensities in shoot metabolomes (with scaling; markers up: 29 metabolites, markers down: 30 metabolites). Metabolites are depicted in rows and samples in columns. The first two columns on the right of the heatmap show if the same metabolites remained unchanged (grey) increased (red) or decreased (blue) in roots (left) and exudates (right) upon belowground elicitor treatment under axenic conditions (light purple; Student’s t-test and FDR *p*-value correction for multiple testing, low, N = 14, *p*_adjusted_ ≤ 0.05; white spaces indicate that a metabolite was not present in either the root or the exudate dataset). Metabolite classifications (ClassyFire) and top annotations are indicated in the outermost right column next to the heatmap.

**Fig. S6.**
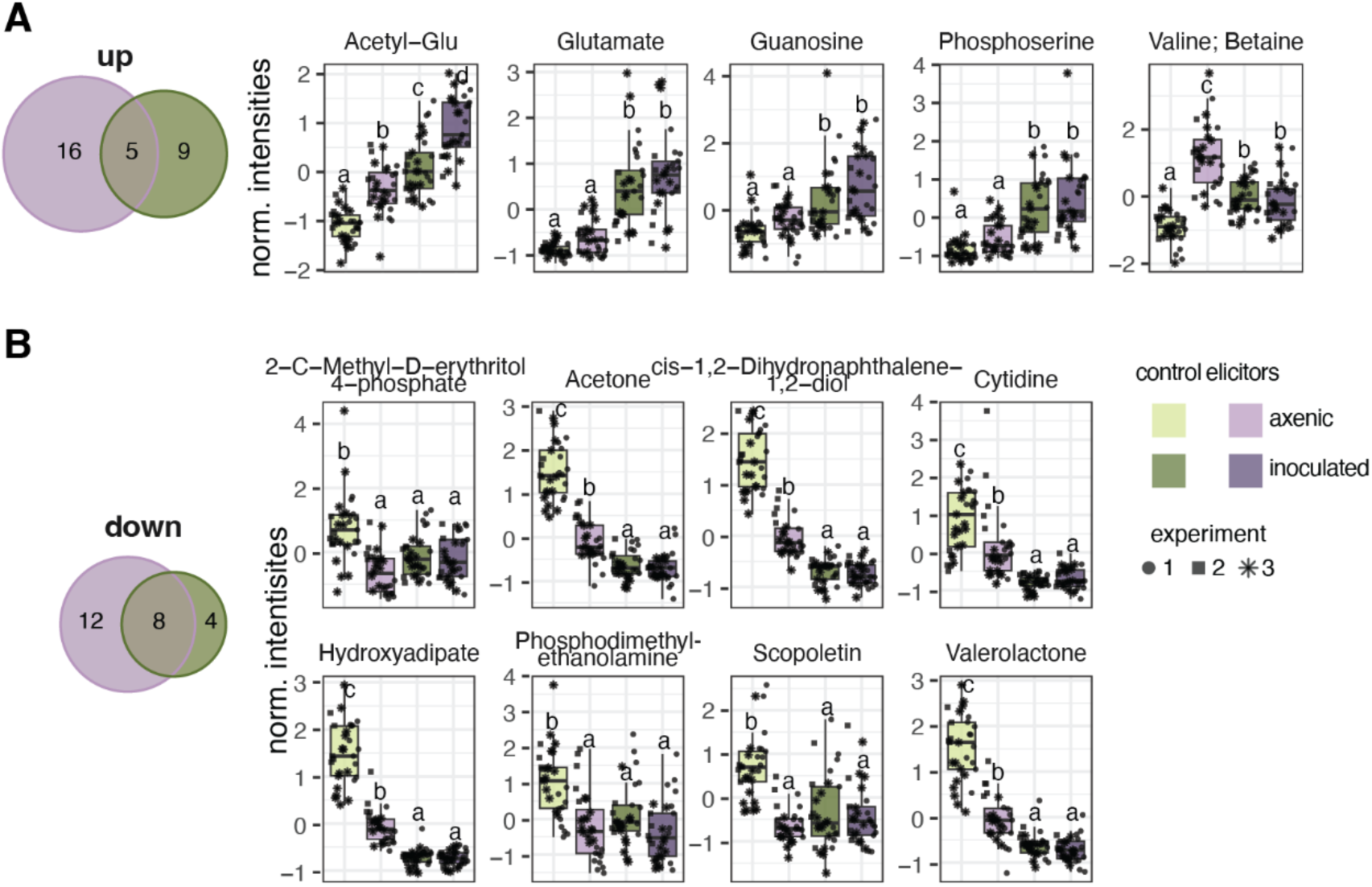
Metabolite intensities of exudate metabolites that are differentially abundant in exudates of belowground elicitor-treated AND colonised plants. Venn diagrams showing the number of metabolites significantly differentially abundant between elicitor treatment (1 µM flg22, 1 µM elf18, and 5 µM Pep1, purple) or in the presence of microbiota (green) relative to axenic untreated controls and normalised peak intensities of metabolites increased (up, A) and decreased (down, B) in both conditions across 3 experiments (exp. 1: soil extract, exp. 2 and 3: DMC9; exp. 1 N = 10, exp. 2 N = 5, exp. 3 N = 14). The analysis is based on the 49 exudate metabolites found above threshold values in all experiments. Symbols indicate different experiments. Letters show significant differences between treatments (ANOVA with FDR *p*-value correction and Tukey’s HSD for post-hoc analysis, *p*_adjusted_ ≤ 0.05, see Table S9 for exact *p-*values). Boxplots show the median with first and third quartiles. Hinges show the extent of the data within 1.5 times the interquartile range (IQR).

**Fig. S7.**
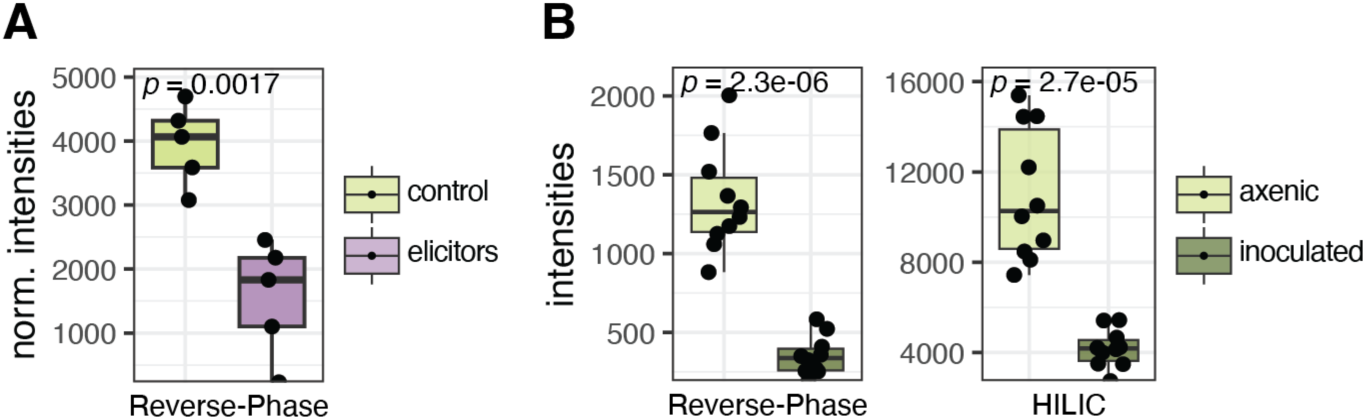
Scopoletin intensities in exudates are reduced upon both belowground elicitor treatment and the presence of commensal communities. Scopoletin normalised peak intensities in exudates measured by reverse phase or HILIC untargeted chromatography operating in negative ionisation mode in two independent experiments investigating the effects of A elicitor treatments (1 µM flg22, 1 µM elf18, and 5 µM Pep1) or B the presence of root microbiota. Statistical significance was determined by Student’s t-test.

**Fig. S8.**
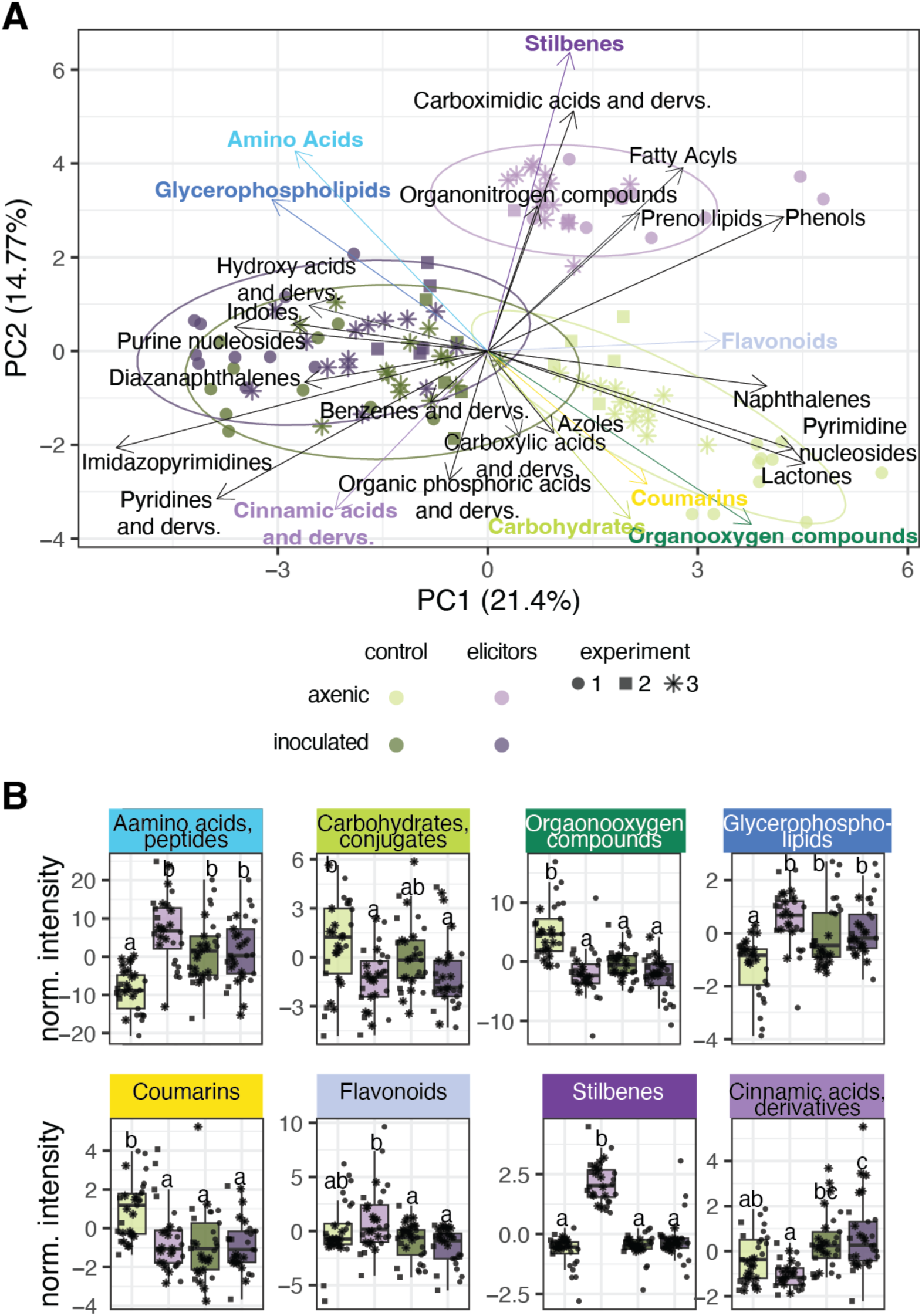
Common and distinct metabolic responses to belowground elicitor treatment and inoculation on the metabolic class level. Differences in summed normalised metabolite intensities of metabolic classes (ClassyFire) with significant changes in response to elicitor treatments (1 µM flg22, 1 µM elf18, and 5 µM Pep1, green: control, purple: belowground), inoculation (axenic: light colours, inoculated: dark colours, exp. 1: soil extract, exp. 2 and 3: DMC9) or the interaction between the two terms (N = 26 classes). **A** PCA based on Euclidean distances of scaled, summed and normalised metabolite intensities. Ellipses represent 95% confidence intervals. **B** Summed normalised intensities of selected primary (top row) and secondary (bottom row) metabolite classes. Letters indicate significant changes in summed intensities (three-way ANOVA, FDR *p*-value correction for multiple testing, *p* ≤ 0.05 and Tukey’s HSD, exp.1 N = 10, exp. 2 N = 5, exp. 3 N = 14, **Table S10**).

**Fig. S9.**
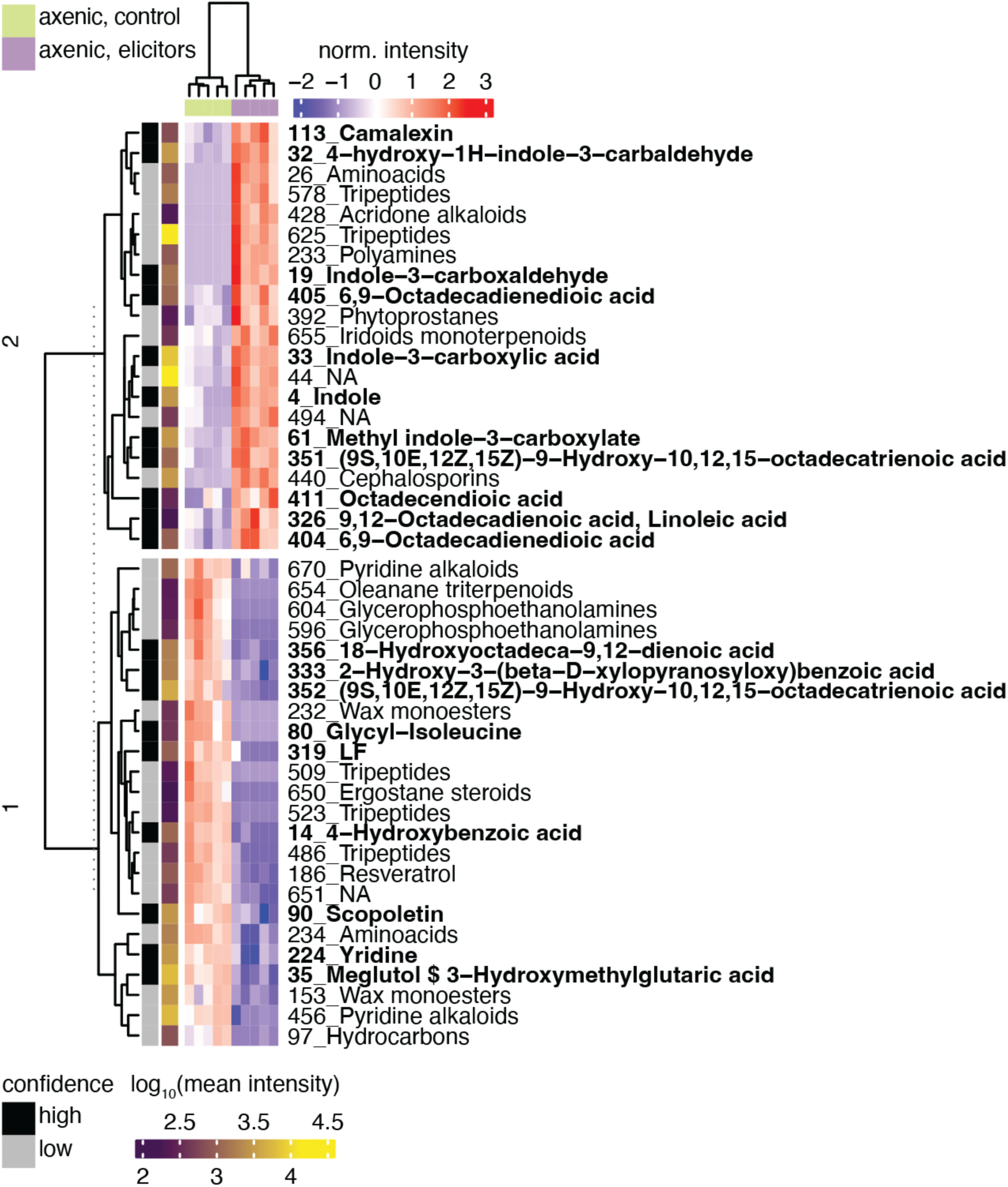
Analysis of belowground elicitor treatment-induced exudate responses under axenic conditions by untargeted reverse-phase metabolomics. Heatmap based on hierarchical clustering (Ward’s method with Euclidean distances) of normalised exudate metabolite intensities (with scaling) for metabolites with significant differences between control and belowground elicitor-treated samples under axenic conditions, analysed by reverse phase chromatography (Student’s t-test and FDR p-value correction for multiple testing, red: high, blue: low, N = 5, *p*_adjusted_ ≤ 0.05). Cluster assignments, metabolite annotation confidence (grey: low, black: high) and log_10_ mean normalised metabolite intensities across all samples (without scaling, dark purple: low, yellow: high) are indicated on the left. The top bars indicate the elicitor treatments (1 µM flg22, 1 µM elf18, and 5 µM Pep1, green: control, purple: belowground elicitor treatment). Metabolites are annotated with the metabolite ID and, if available, the best matching annotation and are highlighted in bold if the annotation confidence is high.

**Fig. S10.**
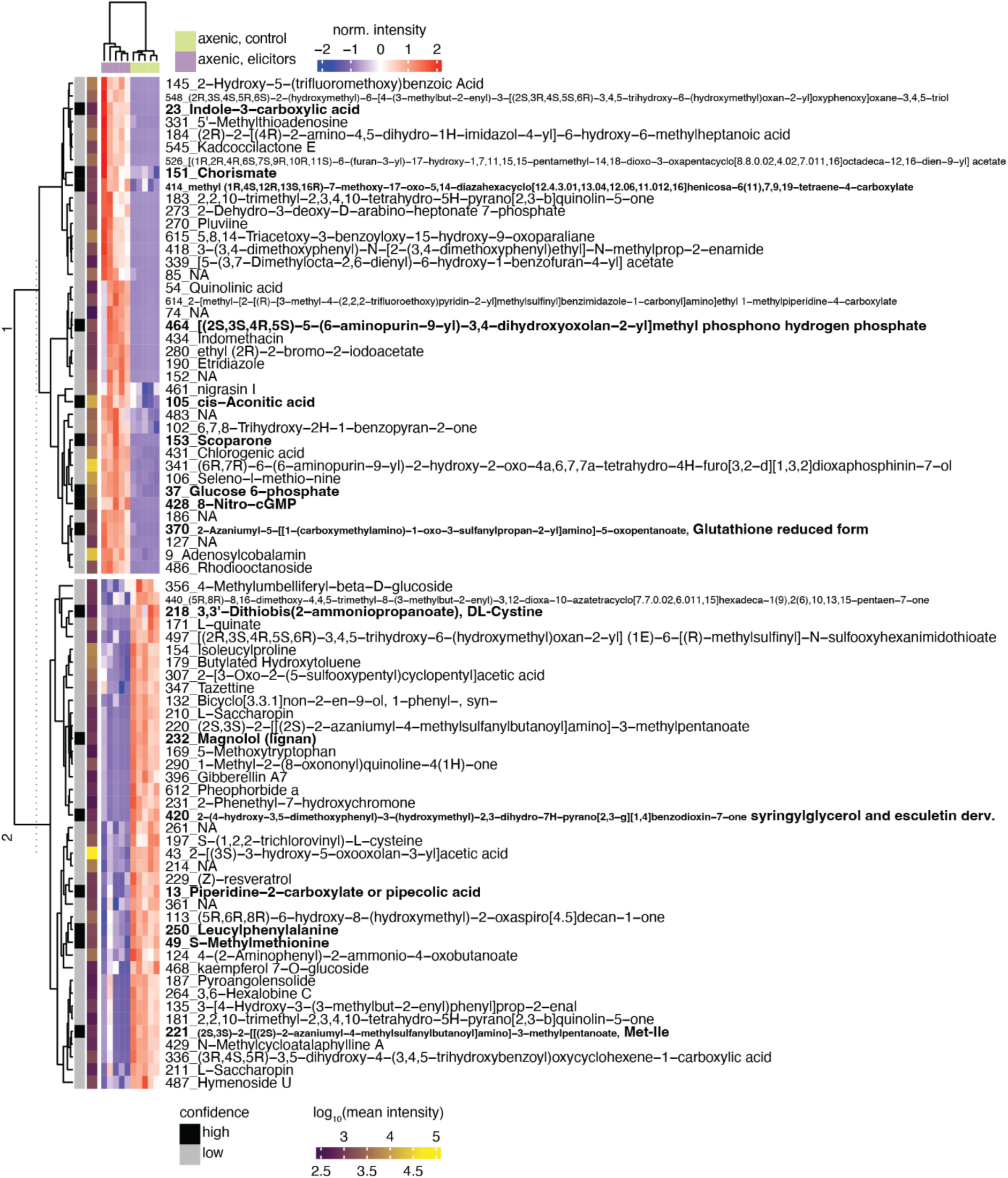
Analysis of belowground elicitor treatment-induced exudate responses under axenic conditions by untargeted HILIC metabolomics. Heatmap based on hierarchical clustering (Ward’s method with Euclidean distances) of normalised exudate metabolite intensities (with scaling) for metabolites with significant differences between control and belowground elicitor-treated samples under axenic conditions analysed by HILIC chromatography (Student’s t-test and FDR *p*-value correction for multiple testing, red: high, blue: low, N = 5, *p*_adjusted_ ≤ 0.05). Cluster assignments, metabolite annotation confidence (grey: low, black: high) and log_10_ mean normalised metabolite intensities across all samples (without scaling, dark purple: low, yellow: high) are indicated on the left. The top bars indicate the elicitor treatments (1 µM flg22, 1 µM elf18, and 5 µM Pep1, green: control, purple: belowground elicitor treatment). Metabolites are annotated with the metabolite ID and if available the best matching annotation and are highlighted in bold if the annotation confidence is high.

**Fig. S11.**
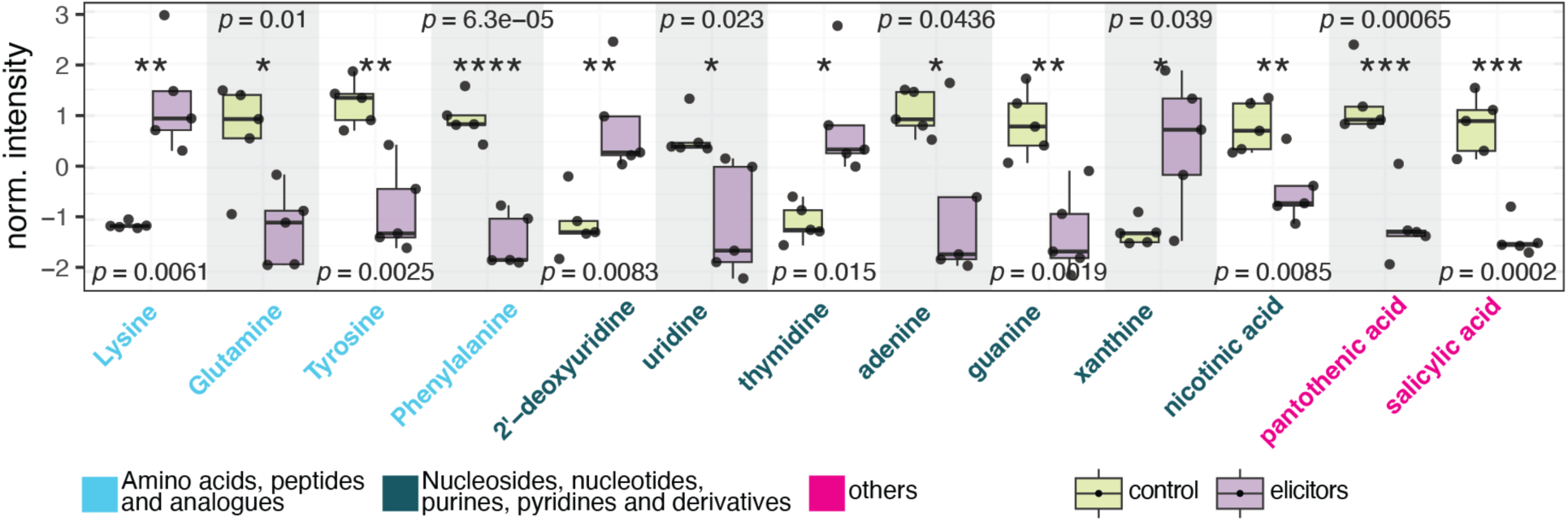
Significant exudate responses to belowground elicitor treatment under axenic conditions for ions annotated in semi-targeted HILIC chromatography using an in-house metabolite database. Normalised intensities of exudate metabolites annotated with in-house database (Table S8 database, Table S11 filtered exudate metabolites annotated with database) with significant responses to elicitor treatment (1 µM flg22, 1 µM elf18, and 5 µM Pep1, green: control, purple: belowground elicitor application) under axenic conditions (Student’s t-test, * *p* ≤ 0.05 ** *p* ≤ 0.01 *** *p* ≤ 0.001, N = 5).

**Fig. S12.**
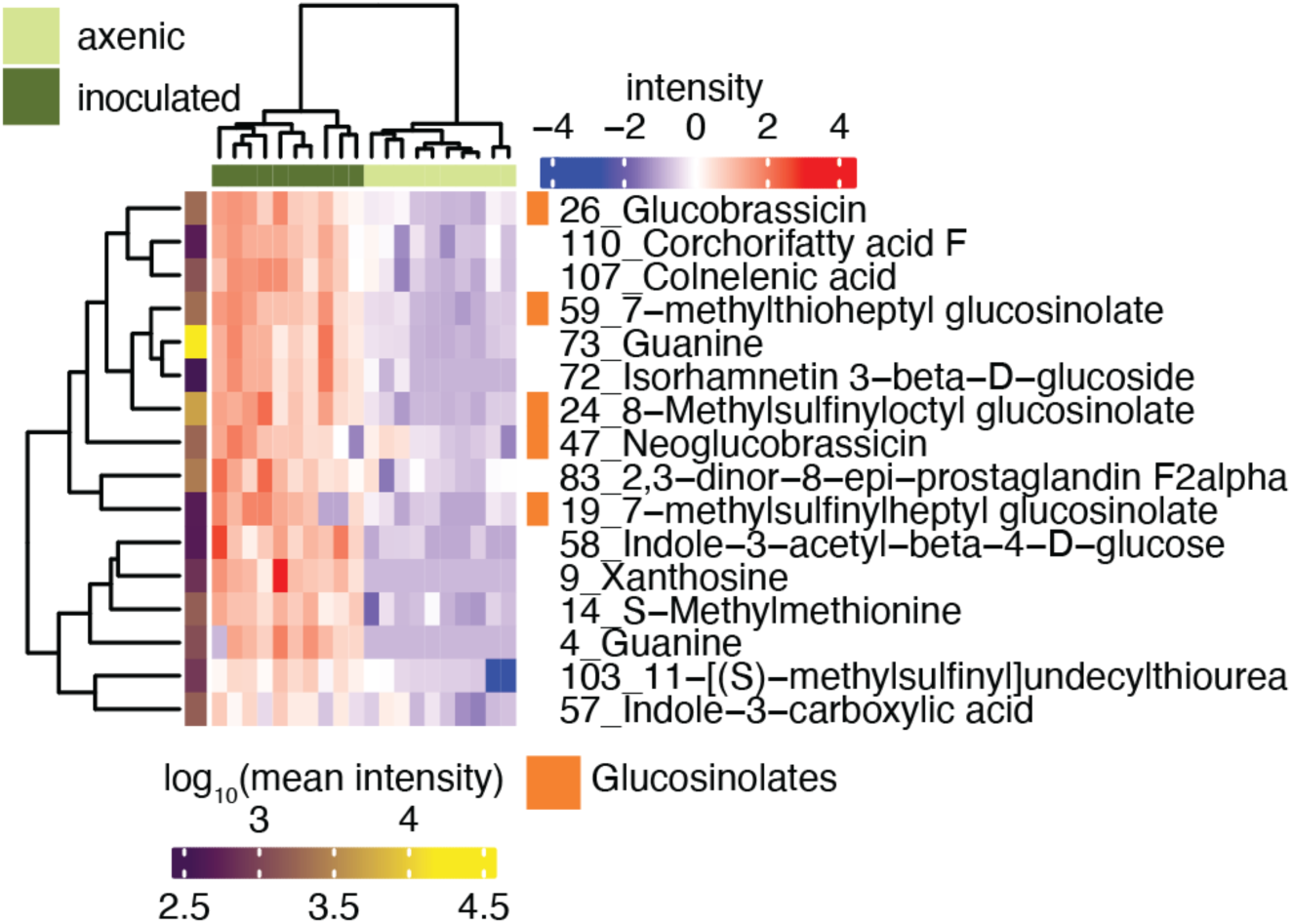
Analysis of exudate responses to the presence of microbiota by untargeted reverse-phase metabolomics. Heatmap based on hierarchical clustering (Ward’s method with Euclidean distances) of normalised exudate metabolite intensities (with scaling) for metabolites that were significantly increased in inoculated vs. control samples, analysed by reverse-phase metabolomics (Student’s t-test and FDR *p*-value correction for multiple testing, red: high, blue: low, N = 10, *p*_adjusted_ ≤ 0.05). Log_10_ mean normalised metabolite intensities across all samples (without scaling, dark purple: low, yellow: high) are indicated on the left. top bars indicate the treatments (light: control, dark: inoculated). Metabolites are annotated with the metabolite ID and, if available, the best matching annotation. Orange indicates metabolite classification as glucosinolates.

**Fig. S13.**
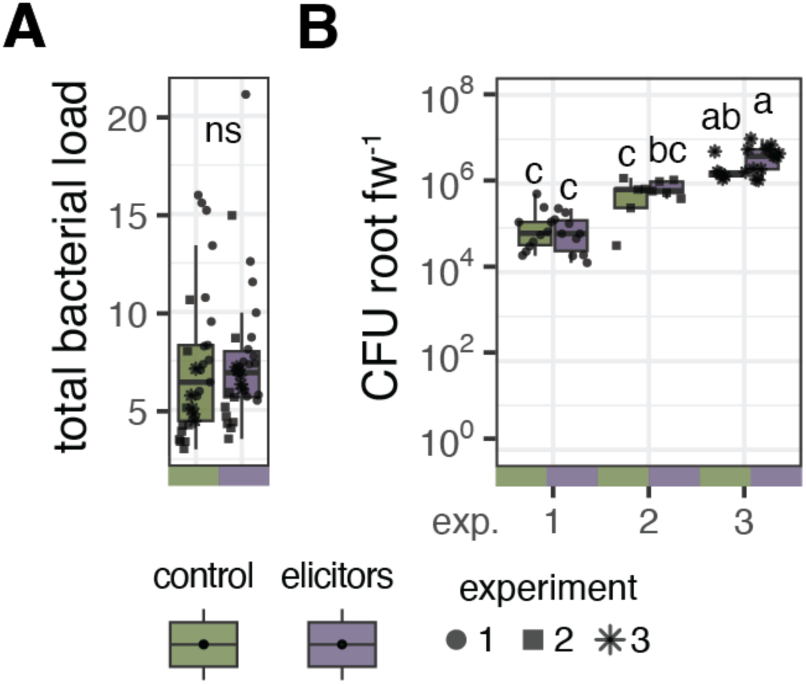
No difference in the total bacterial load in response to elicitor treatment. Summed bacterial loads (**A**) and normalised colony-forming units CFU (**B**) on roots of control (green) and belowground elicitor-treated (1 µM flg22, 1 µM elf18, and 5 µM Pep1, purple) plants inoculated with either a bacterial soil extract (experiment 1, exp. 1 N = 10) or the DMC9 (experiments 2 and 3, exp. 2 N = 5, exp. 3 N = 14). Significant differences are indicated with letters (two-way ANOVA and Tukey’s HSD, **A** *p-*values: elicitors = 0.8, experiment = 3.7 × 10^−4^/ **B** *p-*values: elicitors = 0.004, experiment = 8.6 × 10^−8^).

**Fig. S14.**
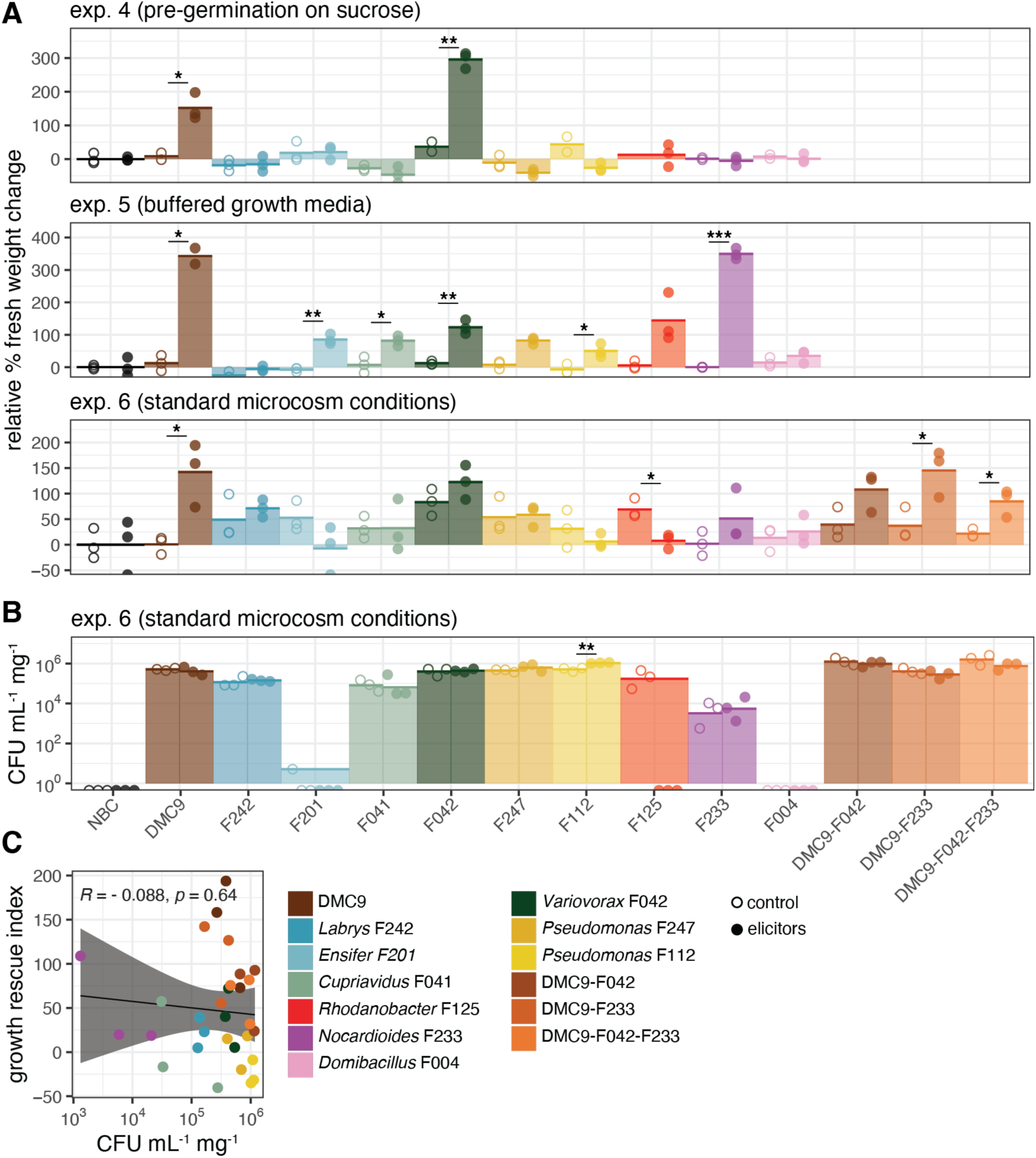
Suppression of pattern-triggered immunity by single DMC9 strains. **A** Percent change of fresh weights compared to no-bacteria controls (NBC) in control- and elicitor-treated conditions of Arabidopsis plants cultured for three weeks on agar plates in mono-associations with single DMC9 members in the presence and absence of elicitors (1 µM flg22, 1 µM elf18, and 5 µM Pep1, control: empty circles, elicitors: full circles, NBC: no bacteria control). Results of 3 independent experiments are shown: exp. 4 seedlings were pre-germinated on plates containing 1% sucrose; exp. 5 the assay was carried out in medium buffer to pH 5.7 with 0.5 g L^−1^ MES hydrate; and exp. 6 the experiment was carried out using the standard media for pre-germination and further growth as in microcosm assays. Single data points correspond to the mean of six seedlings per plate (N = 3). Horizontal bars show the mean across replicates. **B** Colony-forming units (CFUs) normalized by root fresh weight and millilitre of root slurry reported for exp (CFU mL^−1^ mg^−1^). 6. Asterisks indicate significant differences between the control and elicitor treatment (Student’s t-test, * *p* ≤ 0.05 **, *p* ≤ 0.01 ***, *p* ≤ 0.001, N = 3). **C** Pearson correlation analysis between single strain and DMC growth rescue index (Fig. 6) and CFU mL^−1^ mg^−1^.

**Fig. S15.**
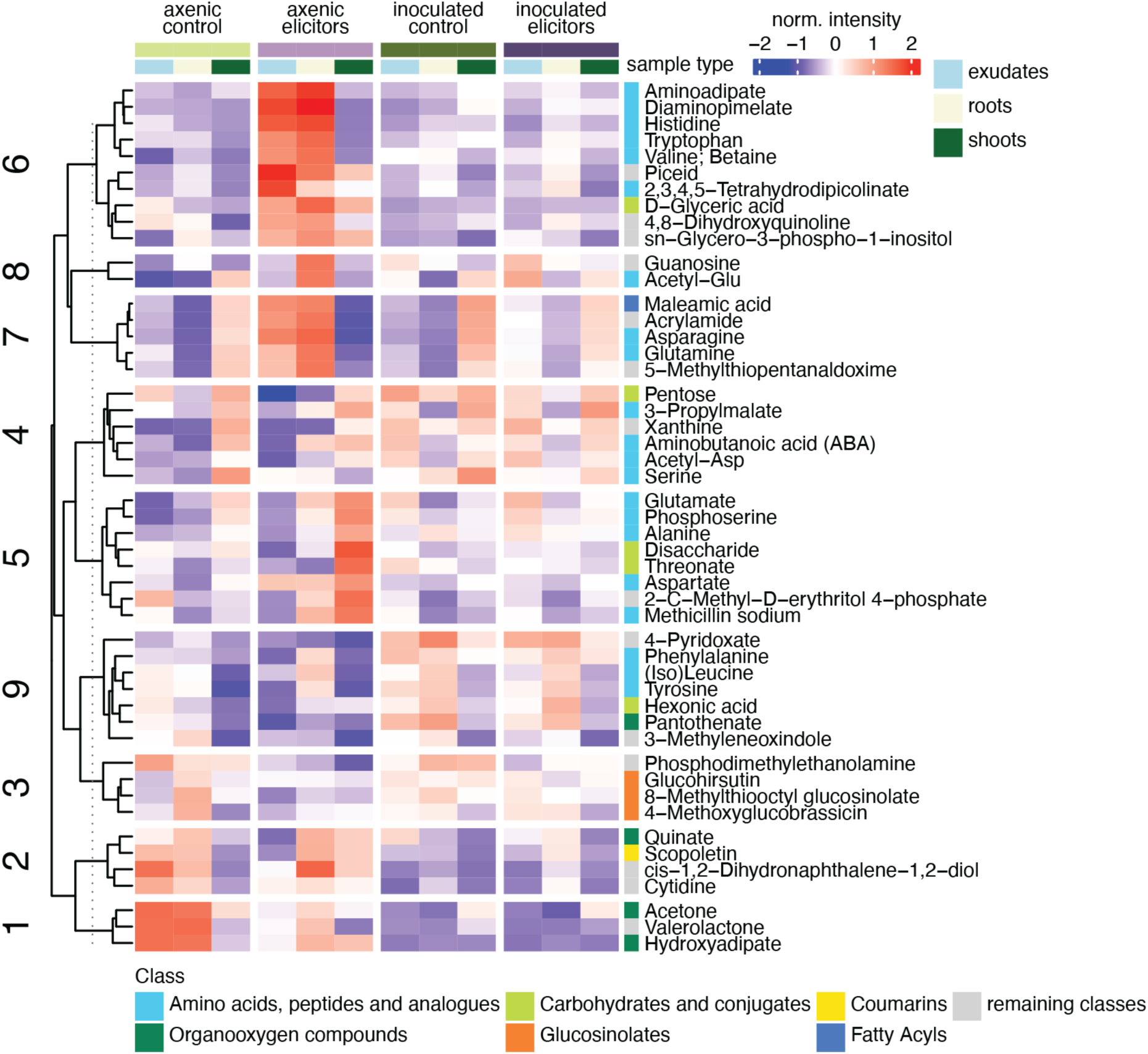
Metabolite intensity patterns largely overlap between exudates and roots but not shoots. Heatmap based on hierarchical clustering (Ward’s method with Euclidean distances) of mean normalised exudate (light blue), root (beige) and shoot (green) metabolite intensities across 3 experiments (exp. 1 N = 10, exp. 2 N = 5, exp. 3 N = 14; 49 metabolites found above threshold values in all 3 experiments). Metabolites are depicted in rows and samples in columns. Metabolite classifications (ClassyFire) and top annotations are indicated on the right of the heatmap. The top bars indicate elicitor treatments (1 µM flg22, 1 µM elf18, and 5 µM Pep1, green: control, purple: belowground elicitor treatment) as well as inoculation (axenic: light colours, inoculated: dark colours, exp. 1: microbial soil extract, exp. 2 and 3: DMC9).

**Fig. S16.**
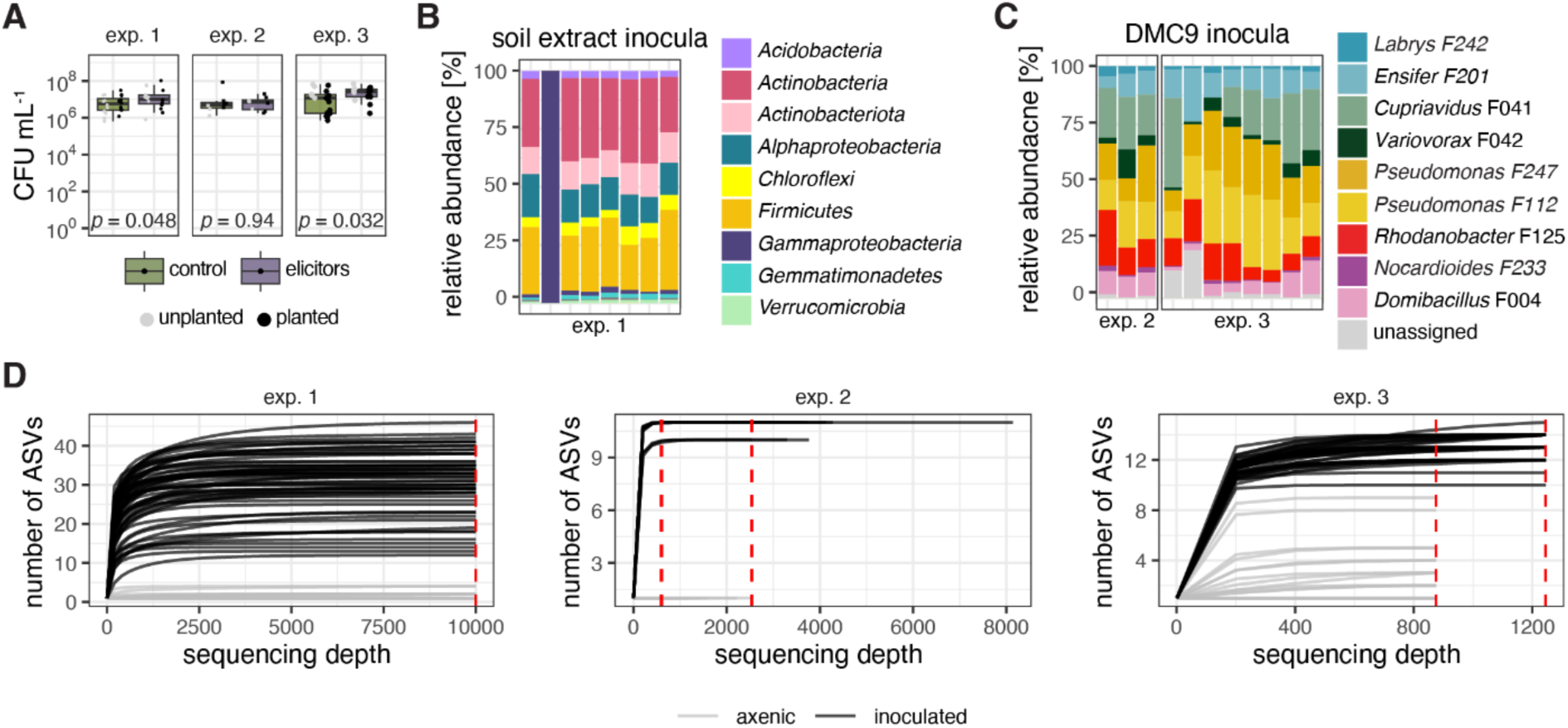
Description of microcosm bacterial inocula and sequencing depth. Microcosms were mock-inoculated or inoculated with a soil extract (experiment 1, exp. 1 N=10) or the DMC9 (experiments 2 and 3, exp. 2 N = 5, exp. 3 N = 14). After 14 days root and substrate samples were collected for bacterial community analysis by host-associated microbe PCR (hamPCR, Lundberg et al., 2021). **A** Bacterial CFU per millilitre substrate solution retrieved from inoculated microcosms with or without elicitor treatment (green: control, purple: elicitors). Microcosms were either planted (black dots) or unplanted (grey dots). *P-*values indicate statistical differences according to Student’s t-tests. **B, C** Relative abundances of bacterial phyla in soil extracts (**B**) or DMC9 (**C**) members in the bacterial suspensions prepared to inoculate microcosms. **D** Rarefaction curves of amplicon sequencing samples from inoculated microcosms shown in Fig. 5 (black) as well as axenic control samples (grey). The red dotted line indicates rarefaction thresholds used for normalization (exp. 1 = 10 000/ exp. 2 axenic = 600, exp. 2 inoculated = 2535/ exp. 3 axenic = 875, exp.3 inoculated = 1245). ASV: Amplicon sequencing variant.

**Fig. S17.**
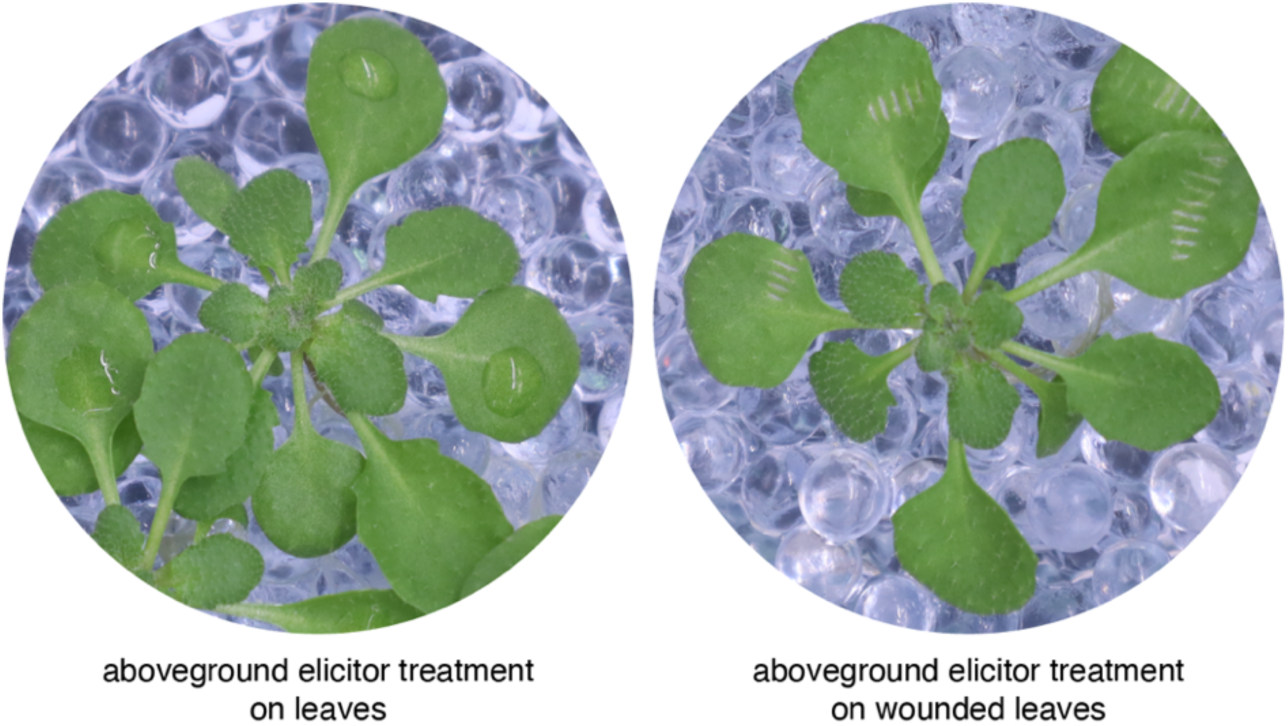
Representative pictures showing aboveground elicitor treatments without (left panel) or with (right panel) wounding.

### Supplementary Tables

**Table S1.** PERMANOVA results for exudate, root and shoot metabolomics profiles for three independent experiments (1-3). Effects of the elicitor treatment, inoculation with a soil extract (exp. 1 N = 10) or the DMC9 (exp. 2 and 3, exp.2 N = 5, exp. 3 N = 14) and the interaction term are shown.

| **term** | **df** | **SumOfSqs** | **R<sup>2</sup>** | **statistic** | ***p*-value** | **type** | **experiment** |
|---|---|---|---|---|---|---|---|
| inoculation | 1 | 1841.229525 | 0.258871199 | 19.21778888 | 0.001 | exudates | 1 |
| elicitors | 1 | 1116.16622 | 0.156929532 | 11.64995807 | 0.001 | exudates | 1 |
| inoculation:elicitors | 1 | 706.0258948 | 0.099265066 | 7.369128293 | 0.001 | exudates | 1 |
| Residual | 36 | 3449.109746 | 0.484934204 |  |  | exudates | 1 |
| Total | 39 | 7112.531385 | 1 |  |  | exudates | 1 |
| inoculation | 1 | 390.7136784 | 0.197006723 | 5.110913147 | 0.001 | exudates | 2 |
| elicitors | 1 | 223.91616 | 0.112903621 | 2.929040137 | 0.003 | exudates | 2 |
| inoculation:elicitors | 1 | 145.469575 | 0.073349068 | 1.902882863 | 0.043 | exudates | 2 |
| Residual | 16 | 1223.151064 | 0.616740587 |  |  | exudates | 2 |
| Total | 19 | 1983.250477 | 1 |  |  | exudates | 2 |
| inoculation | 1 | 1346.182617 | 0.217302705 | 18.76981529 | 0.001 | exudates | 3 |
| elicitors | 1 | 704.4284387 | 0.113709836 | 9.821841044 | 0.001 | exudates | 3 |
| inoculation:elicitors | 1 | 486.6026346 | 0.078548087 | 6.784697304 | 0.001 | exudates | 3 |
| Residual | 51 | 3657.75115 | 0.590439372 |  |  | exudates | 3 |
| Total | 54 | 6194.964841 | 1 |  |  | exudates | 3 |
| inoculation | 1 | 2278.185468 | 0.110205663 | 5.684494816 | 0.001 | roots | 1 |
| elicitors | 1 | 2709.260539 | 0.131058624 | 6.760106982 | 0.001 | roots | 1 |
| inoculation:elicitors | 1 | 1256.89474 | 0.060801423 | 3.136185237 | 0.004 | roots | 1 |
| Residual | 36 | 14427.78637 | 0.69793429 |  |  | roots | 1 |
| Total | 39 | 20672.12712 | 1 |  |  | roots | 1 |
| inoculation | 1 | 1155.121515 | 0.222116988 | 5.872027859 | 0.001 | roots | 2 |
| elicitors | 1 | 590.8257855 | 0.113609211 | 3.003446328 | 0.003 | roots | 2 |
| inoculation:elicitors | 1 | 503.823052 | 0.096879555 | 2.56117037 | 0.005 | roots | 2 |
| Residual | 15 | 2950.739189 | 0.567394246 |  |  | roots | 2 |
| Total | 18 | 5200.509541 | 1 |  |  | roots | 2 |
| inoculation | 1 | 4270.920358 | 0.144675902 | 10.86612861 | 0.001 | roots | 3 |
| elicitors | 1 | 3886.139582 | 0.13164159 | 9.887164579 | 0.001 | roots | 3 |
| inoculation:elicitors | 1 | 2497.197253 | 0.084591665 | 6.35340026 | 0.001 | roots | 3 |
| Residual | 48 | 18866.34924 | 0.639090843 |  |  | roots | 3 |
| Total | 51 | 29520.60643 | 1 |  |  | roots | 3 |
| inoculation | 1 | 1721.976678 | 0.093959523 | 4.245567833 | 0.001 | shoots | 1 |
| elicitors | 1 | 1154.302481 | 0.062984425 | 2.845955781 | 0.001 | shoots | 1 |
| inoculation:elicitors | 1 | 849.1306105 | 0.046332746 | 2.093548451 | 0.019 | shoots | 1 |
| Residual | 36 | 14601.38263 | 0.796723306 |  |  | shoots | 1 |
| Total | 39 | 18326.7924 | 1 |  |  | shoots | 1 |
| inoculation | 1 | 594.99376 | 0.19223193 | 5.033802177 | 0.001 | shoots | 2 |
| elicitors | 1 | 218.1633358 | 0.070484704 | 1.845718642 | 0.048 | shoots | 2 |
| inoculation:elicitors | 1 | 390.8351231 | 0.126271895 | 3.306566935 | 0.001 | shoots | 2 |
| Residual | 16 | 1891.194732 | 0.611011471 |  |  | shoots | 2 |
| Total | 19 | 3095.186951 | 1 |  |  | shoots | 2 |
| inoculation | 1 | 2507.4962 | 0.149349106 | 11.274495 | 0.001 | shoots | 3 |
| elicitors | 1 | 2534.512034 | 0.150958197 | 11.39596672 | 0.001 | shoots | 3 |
| inoculation:elicitors | 1 | 1072.081107 | 0.063854276 | 4.82041531 | 0.001 | shoots | 3 |
| Residual | 48 | 10675.40654 | 0.63583842 |  |  | shoots | 3 |
| Total | 51 | 16789.49588 | 1 |  |  | shoots | 3 |

df = degrees of freedom, SumOfSqs = sum of squares

**Table S2.** Number of filtered metabolites present above threshold values in exudates, roots, shoots or all sample types.

| **experiment** | **exudates** | **roots** | **shoots** | **all sample types** |
|---|---|---|---|---|
| 1 | 180 | 824 | 824 | 168 |
| 2 | 180 | 332 | 253 | 102 |
| 3 | 112 | 555 | 332 | 90 |
| all | 49 | 201 | 140 | 33 |

**Table S3.** ANOVA results comparing the effects of the factors elicitor and experiment on the load of single DMC9 strains in root-associated communities. load ∼ elicitors + experiment

| **DMC9 strain** | **term** | **df** | **sumsq** | **meansq** | **statistic** | ***p*-value** | **sign. level** | ***p*-adj.** | **sign. level adj.** |
|---|---|---|---|---|---|---|---|---|---|
| F112 | elicitors | 1 | 0.085709962 | 0.085709962 | 22.90239711 | 2.88719E-05 | *** | 7.76734E-05 | *** |
| F112 | experiment | 1 | 0.012157134 | 0.012157134 | 3.248484795 | 0.079867381 | ns | 0.102686633 | ns |
| F247 | elicitors | 1 | 0.025646725 | 0.025646725 | 10.77926343 | 0.00228907 | ** | 0.003433605 | ** |
| F247 | experiment | 1 | 0.054152637 | 0.054152637 | 22.7602369 | 3.02063E-05 | *** | 7.76734E-05 | *** |
| Host | elicitors | 1 | 8.26162E-06 | 8.26162E-06 | 0.005893492 | 0.939232323 | ns | 0.939232323 | ns |
| Host | experiment | 1 | 0.016555846 | 0.016555846 | 11.81024621 | 0.001501769 | ** | 0.002703183 | ** |
| F201 | elicitors | 1 | 0.000194796 | 0.000194796 | 0.252971949 | 0.618053581 | ns | 0.695310278 | ns |
| F201 | experiment | 1 | 0.024218064 | 0.024218064 | 31.45078036 | 2.32204E-06 | *** | 1.04492E-05 | *** |
| F125 | elicitors | 1 | 4.8021E-05 | 4.8021E-05 | 0.169257437 | 0.683211669 | ns | 0.723400591 | ns |
| F125 | experiment | 1 | 0.014393515 | 0.014393515 | 50.73215957 | 2.268E-08 | *** | 2.0412E-07 | *** |
| F041 | elicitors | 1 | 0.012263353 | 0.012263353 | 5.1863735 | 0.02880683 | * | 0.03988638 | * |
| F041 | experiment | 1 | 0.03298085 | 0.03298085 | 13.94814303 | 0.000648732 | *** | 0.001297464 | ** |
| F233 | elicitors | 1 | 0.000242051 | 0.000242051 | 20.24459505 | 6.85802E-05 | *** | 0.000154305 | *** |
| F233 | experiment | 1 | 0.000451656 | 0.000451656 | 37.77546656 | 4.43448E-07 | *** | 2.66069E-06 | *** |
| F242 | elicitors | 1 | 0.000135424 | 0.000135424 | 10.85727832 | 0.002216304 | ** | 0.003433605 | ** |
| F242 | experiment | 1 | 0.000295038 | 0.000295038 | 23.65397823 | 2.27816E-05 | *** | 7.76734E-05 | *** |
| F042 | elicitors | 1 | 1.18515E-05 | 1.18515E-05 | 2.145545541 | 0.151663425 | ns | 0.18199611 | ns |
| F042 | experiment | 1 | 0.00050868 | 0.00050868 | 92.08968631 | 1.84608E-11 | *** | 3.32294E-10 | *** |

df = degrees of freedom, sumsq = sum of squares, meansq = mean squared, *p*-adj. = FDR adjusted *p*-value for multiple testing

**Table S4.**
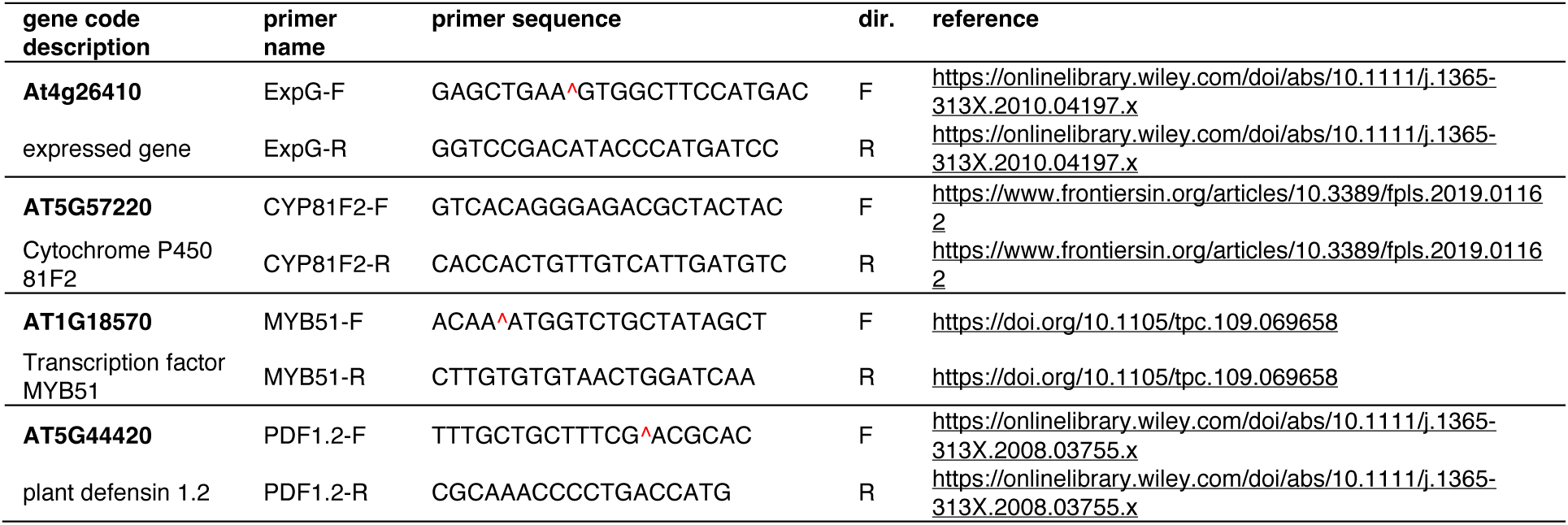
Primers used for qPCR.

**Table S5.**
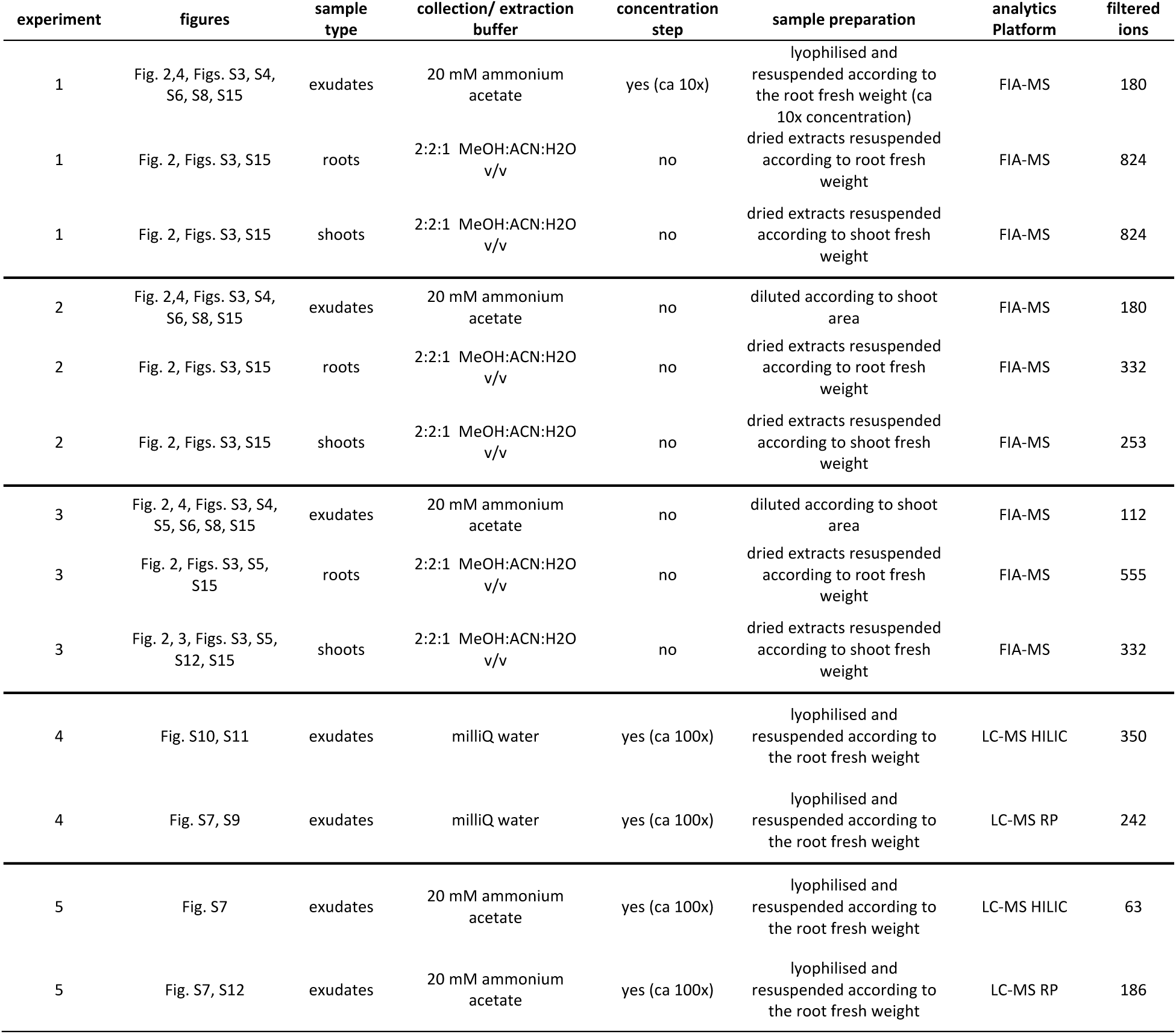
Metabolomics data sets included in the study.

| **experiment** | **figures** | **sample type** | **collection/ extraction buffer** | **concentration step** | **sample preparation** | **analytics Platform** | **filtered ions** |
|---|---|---|---|---|---|---|---|
| 1 | Fig. 2,4, Figs. S3, S4, S6, S8, S15 | exudates | 20 mM ammonium acetate | yes (ca 10x) | lyophilised and resuspended according to the root fresh weight (ca 10x concentration) | FIA-MS | 180 |
| 1 | Fig. 2, Figs. S3, S15 | roots | 2:2:1 MeOH:ACN:H2O v/v | no | dried extracts resuspended according to root fresh weight | FIA-MS | 824 |
| 1 | Fig. 2, Figs. S3, S15 | shoots | 2:2:1 MeOH:ACN:H2O v/v | no | dried extracts resuspended according to shoot fresh weight | FIA-MS | 824 |
| 2 | Fig. 2,4, Figs. S3, S4, S6, S8, S15 | exudates | 20 mM ammonium acetate | no | diluted according to shoot area | FIA-MS | 180 |
| 2 | Fig. 2, Figs. S3, S15 | roots | 2:2:1 MeOH:ACN:H2O v/v | no | dried extracts resuspended according to root fresh weight | FIA-MS | 332 |
| 2 | Fig. 2, Figs. S3, S15 | shoots | 2:2:1 MeOH:ACN:H2O v/v | no | dried extracts resuspended according to shoot fresh weight | FIA-MS | 253 |
| 3 | Fig. 2, 4, Figs. S3, S4, S5, S6, S8, S15 | exudates | 20 mM ammonium acetate | no | diluted according to shoot area | FIA-MS | 112 |
| 3 | Fig. 2, Figs. S3, S5, S15 | roots | 2:2:1 MeOH:ACN:H2O v/v | no | dried extracts resuspended according to root fresh weight | FIA-MS | 555 |
| 3 | Fig. 2, 3, Figs. S3, S5, S12, S15 | shoots | 2:2:1 MeOH:ACN:H2O v/v | no | dried extracts resuspended according to shoot fresh weight | FIA-MS | 332 |
| 4 | Fig. S10, S11 | exudates | milliQ water | yes (ca 100x) | lyophilised and resuspended according to the root fresh weight | LC-MS HILIC | 350 |
| 4 | Fig. S7, S9 | exudates | milliQ water | yes (ca 100x) | lyophilised and resuspended according to the root fresh weight | LC-MS RP | 242 |
| 5 | Fig. S7 | exudates | 20 mM ammonium acetate | yes (ca 100x) | lyophilised and resuspended according to the root fresh weight | LC-MS HILIC | 63 |
| 5 | Fig. S7, S12 | exudates | 20 mM ammonium acetate | yes (ca 100x) | lyophilised and resuspended according to the root fresh weight | LC-MS RP | 186 |

**Table S6.**
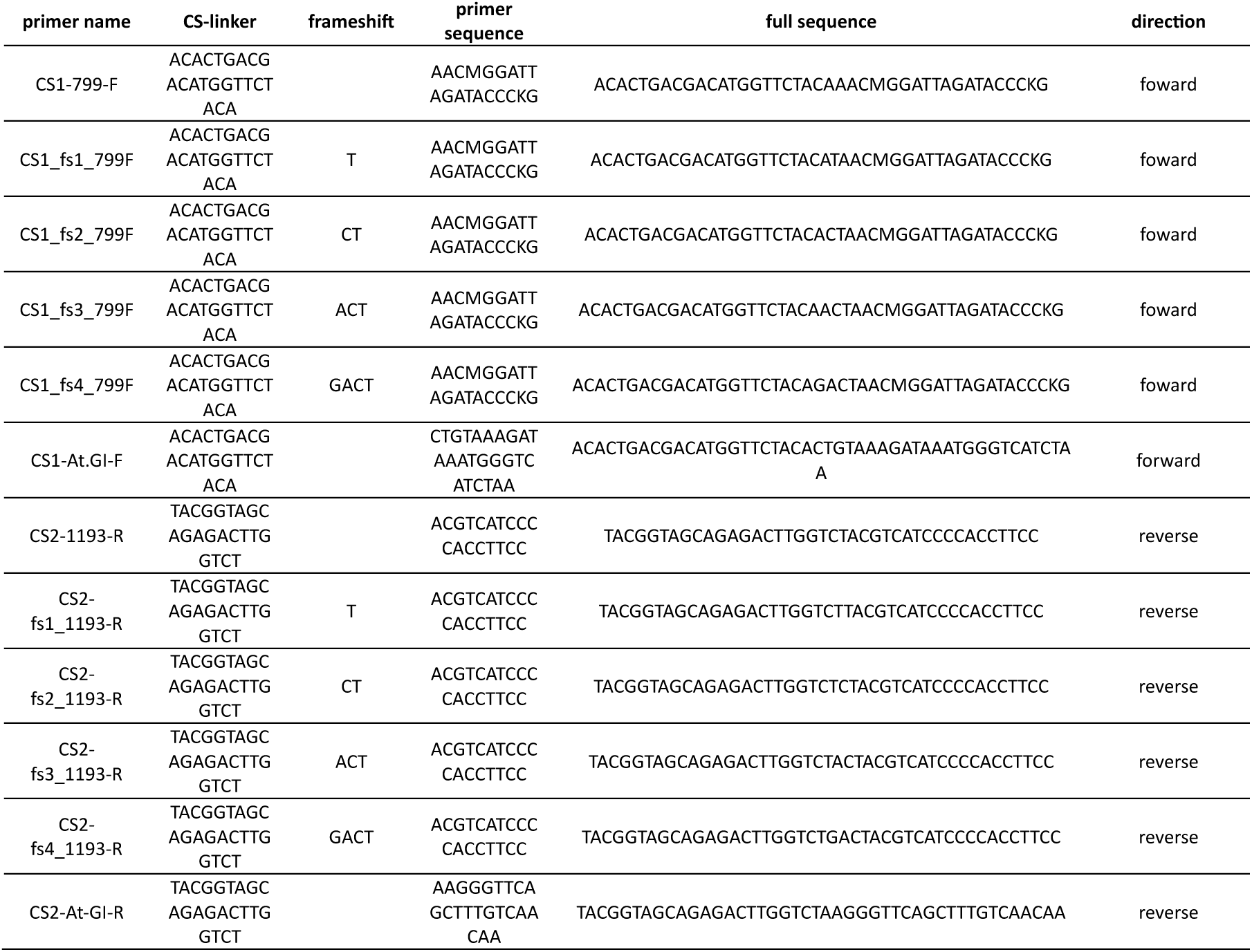
Primers used for hamPCR (Lundberg et al., 2021) library preparation.

**Table S7.** 16S rRNA gene amplicon sequencing data sets included in the study.

| **library** | **experiment** | **figures** | **instrument** | **sequencing chemistry** | **median reads/sample** | **rarefaction threshold** |
|---|---|---|---|---|---|---|
| 1 | 1 (soil extract) | Fig. 5, Figs. S13, S16 | Illumina MiSeq | v3 600 cycles, paired-end | 20841 | 10000 |
| 2 | 2 (DMC9) | Fig. 5,Figs. S13, S16 | Illumina MiSeq | v2 500 cycles, paired-end | 1612 | 2535 |
| 2 | 3 (DMC9) | Fig. 5, Figs. S13, S16 | Illumina MiSeq | v2 500 cycles, paired-end | 3598 | 1245 |

**Table S8.** In-house data base used to annotate exudate metabolites in semi-targeted HILIC metabolomics.

| **name** | **neutral mass** | **mz** | **M+H** | **rt** |
|---|---|---|---|---|
| 2-aminoisobutyric acid | 103.063 | 102.0552 | 104.070276 | 5.39 |
| 2'-deoxycytidine | 227.0906 | 226.0828 | 228.097876 | 3.99 |
| 2'-deoxyuridine | 228.075 | 227.0672 | 229.082276 | 2.41 |
| 2-Hydroxyphenylacetic acid | 152.047 | 151.0397 | 153.0543 | 1.51 |
| 2-Oxoglutarate / alphaKetoGlutarate | 146.022 | 145.0142 | 147.029276 | 5.39 |
| 4-aminobutyric acid (GABA) | 103.0633 | 102.0555 | 104.070576 | 5.37 |
| 5-Aminovaleric acid | 117.079 | 116.0712 | 118.086276 | 4.29 |
| Aconitic acid 1 | 174.0164 | 173.0086 | 175.023676 | 4.91 |
| Aconitic acid 2 | 174.0164 | 173.0086 | 175.023676 | 6.1 |
| adenine | 135.0545 | 134.0467 | 136.061776 | 2.88 |
| adenosine | 267.0967 | 266.0889 | 268.103976 | 2.99 |
| adenosine 5'-monophosphate | 347.0631 | 346.0553 | 348.070376 | 6.87 |
| Alanine | 89.0477 | 88.0399 | 90.054976 | 5.75 |
| Allantoin | 158.044 | 157.0362 | 159.051276 | 4.35 |
| Arginine | 174.1117 | 173.1039 | 175.118976 | 7.65 |
| Asparagine | 132.0535 | 131.0457 | 133.060776 | 6.26 |
| Aspartate | 133.0375 | 132.0297 | 134.044776 | 7.09 |
| biotin | 244.0881 | 243.0803 | 245.095376 | 2.04 |
| Caffeic acid | 180.0422 | 179.0344 | 181.049476 | 2.06 |
| cellobiose | 342.1162 | 341.1084 | 343.123476 | 6.18 |
| Cinnamic acid | 148.0524 | 147.0451 | 149.0597 | 0.74 |
| Citrulline | 175.0957 | 174.0879 | 176.102976 | 6.56 |
| cyclic AMP | 329.0525 | 328.0447 | 330.059776 | 5.41 |
| cyclic gmp | 345.0474 | 344.0396 | 346.054676 | 6.76 |
| Cysteine | 121.02 | 120.0122 | 122.027276 | 5.45 |
| Cystine | 240.024 | 239.0162 | 241.031276 | 7.84 |
| cytidine | 243.0855 | 242.0777 | 244.092776 | 4.49 |
| cytidine monophosphate | 323.0519 | 322.0441 | 324.059176 | 7.81 |
| cytosine | 111.0432 | 110.0354 | 112.050476 | 4.02 |
| ferulic acid 1 | 194.0579 | 193.0506 | 195.0652 | 0.98 |
| folic acid | 441.1397 | 440.1319 | 442.146976 | 5.51 |
| Fumarate | 116.0109 | 115.0031 | 117.018176 | 5.73 |
| gibberellic acid | 346.1416 | 345.1338 | 347.1495 | 1.56 |
| Glucosamine-6-phosphate | 259.0457 | 258.0379 | 260.052976 | 8.59 |
| Glucosamine-6-phosphate | 259.0457 | 258.0384 | 260.053 | 8.59 |
| Glucose | 180.0634 | 179.0556 | 181.070676 | 5.46 |
| Glucose-1-phosphate | 260.0297 | 259.0219 | 261.036976 | 8.25 |
| Glucuronic Acid | 194.0426 | 193.0348 | 195.049876 | 7.57 |
| Glutamic acid | 147.0531 | 146.0453 | 148.060376 | 6.41 |
| Glutamine | 146.0691 | 145.0613 | 147.076376 | 6.15 |
| Glycerol 1-phosphate | 172.0137 | 171.0059 | 173.020976 | 7.56 |
| guanine | 151.0494 | 150.0416 | 152.056676 | 4.04 |
| guanosine | 283.0916 | 282.0838 | 284.098876 | 4.56 |
| Guanosine monophosphate | 363.058 | 362.0502 | 364.065276 | 8.4 |
| Histidine | 155.0695 | 154.0617 | 156.076776 | 7.42 |
| Homoserine | 119.0582 | 118.0504 | 120.065476 | 5.98 |
| Hydroxyproline | 131.0582 | 130.0504 | 132.065476 | 5.66 |
| hypoxanthine | 136.0385 | 135.0307 | 137.045776 | 2.98 |
| indole 3 acetic acid | 175.0633 | 174.0555 | 176.0712 | 1.09 |
| indole 3 butyric acid | 203.0946 | 202.0868 | 204.1025 | 0.82 |
| Isoleucine | 131.0946 | 130.0868 | 132.101876 | 4.23 |
| Lactic acid | 90.0317 | 89.0239 | 91.038976 | 2 |
| Leucine | 131.0946 | 130.0868 | 132.101876 | 4.07 |
| linoleic acid | 278.225 | 277.2177 | 279.2323 | 0.62 |
| Lysine | 146.1055 | 145.0977 | 147.112776 | 7.79 |
| maleic acid | 116.011 | 115.0032 | 117.018276 | 3.16 |
| malic acid | 134.0215 | 133.0137 | 135.028776 | 3.59 |
| malonic acid | 104.011 | 103.0032 | 105.018276 | 4.26 |
| maltose | 342.1162 | 341.1084 | 343.123476 | 6.37 |
| Mannitol | 182.079 | 181.0712 | 183.086276 | 5.15 |
| Methionine | 149.051 | 148.0432 | 150.058276 | 4.52 |
| myo-inositol | 180.0634 | 179.0556 | 181.070676 | 6.4 |
| N-Acetyl-D-Glucosamine 1 | 221.0899 | 220.0821 | 222.097176 | 4.37 |
| N-Acetyl-D-Glucosamine 2 | 221.0899 | 220.0821 | 222.097176 | 4.95 |
| nicotinic acid | 123.032 | 122.0242 | 124.039276 | 1.8 |
| Oleic acid | 282.256 | 281.2487 | 283.2633 | 0.58 |
| Ornithine | 132.0899 | 131.0821 | 133.097176 | 6.54 |
| Orotic acid | 156.0171 | 155.0093 | 157.024376 | 5.26 |
| palmitic acid 1 | 256.24 | 255.2327 | 257.2473 | 0.58 |
| pantothenic acid | 219.1106 | 218.1028 | 220.117876 | 2.03 |
| Phenylalanine | 165.079 | 164.0712 | 166.086276 | 4.01 |
| Proline | 115.0633 | 114.0555 | 116.070576 | 4.89 |
| quinic acid | 192.0634 | 191.0556 | 193.070676 | 7.5 |
| quinic acid | 192.0634 | 191.0561 | 193.0706 | 7.5 |
| RAFFINOSE | 504.169 | 503.1612 | 505.176276 | 6.98 |
| Rhamnose 1 | 164.0684 | 163.0606 | 165.075676 | 3.36 |
| Rhamnose 2 | 164.0684 | 163.0606 | 165.075676 | 3.51 |
| riboflavin | 376.1383 | 375.1305 | 377.145576 | 3.1 |
| Ribose | 150.0528 | 149.0455 | 151.0601 | 3.02 |
| Ribose 5-phosphate | 230.0192 | 229.0114 | 231.026476 | 8.03 |
| salicylic acid | 138.0317 | 137.0239 | 139.038976 | 1.65 |
| Serine | 105.0426 | 104.0348 | 106.049876 | 6.3 |
| shikimic acid | 174.0528 | 173.045 | 175.060076 | 3.59 |
| stearic acid 1 | 284.272 | 283.2647 | 285.2793 | 0.57 |
| Succinate | 116.011 | 115.0032 | 117.018276 | 3.16 |
| sucrose | 342.1162 | 341.1084 | 343.123476 | 6.03 |
| syringic acid | 198.0528 | 197.0455 | 199.0601 | 0.97 |
| thiamine | 265.1123 | 264.1045 | 266.119576 | 4.66 |
| Threonine | 119.0582 | 118.0504 | 120.065476 | 5.83 |
| thymidine | 242.0902 | 241.0824 | 243.097476 | 2.08 |
| thymine | 126.0429 | 125.0351 | 127.050176 | 1.51 |
| Tryptophan | 204.0898536 | 203.0826 | 205.0971 | 4.39 |
| Tyrosine | 181.0739 | 180.0661 | 182.081176 | 5.11 |
| uracil | 112.0273 | 111.0195 | 113.034576 | 1.94 |
| uridine | 244.0695 | 243.0617 | 245.076776 | 3.08 |
| Uridine 5'-monophosphate | 324.0358 | 323.028 | 325.043076 | 7.05 |
| Valine | 117.079 | 116.0712 | 118.086276 | 4.79 |
| xanthine | 152.0334 | 151.0256 | 153.040676 | 2.98 |
| xanthosine | 284.0757 | 283.0679 | 285.082976 | 3.89 |
| xylitol | 152.0684 | 151.0606 | 153.075676 | 4.39 |

mz = mass-to-charge ratio, M + H = neutral mass plus one proton, rt = retention time

**Table S9.** ANOVA results comparing the effects of the factors elicitor, inoculation and experiment on normalised exudate ion intensities. intensity ∼ elicitors * inoculation + experiment

| **KEGG** | **term‡** | **df** | **sumsq** | **meansq** | **statistic** | ***p*-value** | **sign. level** | ***p*-adj.** | **sign. level adj.** | **top annotation** |
|---|---|---|---|---|---|---|---|---|---|---|
| C00207 | eli | 1 | 20.5024803 | 20.5024803 | 104.2058745 | 1.42519E-17 | *** | 1.26971E-16 | *** | Acetone |
| C00207 | inoc | 1 | 54.0621411 | 54.0621411 | 274.7761543 | 1.44789E-31 | *** | 7.09466E-30 | *** | Acetone |
| C00207 | exp | 2 | 2.225535943 | 1.112767972 | 5.655752763 | 0.004602606 | ** | 0.009495904 | ** | Acetone |
| C00207 | eli:inoc | 1 | 17.30653673 | 17.30653673 | 87.96217666 | 1.11797E-15 | *** | 8.76491E-15 | *** | Acetone |
| C01659 | eli | 1 | 27.44729856 | 27.44729856 | 46.73279166 | 4.89714E-10 | *** | 2.08661E-09 | *** | Acrylamide |
| C01659 | inoc | 1 | 9.105121243 | 9.105121243 | 15.50271817 | 0.000145529 | *** | 0.000390737 | *** | Acrylamide |
| C01659 | exp | 2 | 5.169950918 | 2.584975459 | 4.401275386 | 0.014514875 | * | 0.025862868 | * | Acrylamide |
| C01659 | eli:inoc | 1 | 7.917097493 | 7.917097493 | 13.47994473 | 0.000375217 | *** | 0.000919281 | *** | Acrylamide |
| C00041 | eli | 1 | 1.126986484 | 1.126986484 | 2.256339872 | 0.135959797 | ns | 0.177654135 | ns | Alanine |
| C00041 | inoc | 1 | 11.28899417 | 11.28899417 | 22.60169756 | 6.13193E-06 | *** | 1.97026E-05 | *** | Alanine |
| C00041 | exp | 2 | 4.887567658 | 2.443783829 | 4.892700109 | 0.009229052 | ** | 0.018648393 | * | Alanine |
| C00041 | eli:inoc | 1 | 2.823753664 | 2.823753664 | 5.653437794 | 0.019162906 | * | 0.031829912 | * | Alanine |
| C02240 | eli | 1 | 20.03314744 | 20.03314744 | 96.71638346 | 1.01953E-16 | *** | 8.68818E-16 | *** | Valerolactone |
| C02240 | inoc | 1 | 55.97487082 | 55.97487082 | 270.2364711 | 2.77583E-31 | *** | 1.08813E-29 | *** | Valerolactone |
| C02240 | exp | 2 | 3.383823098 | 1.691911549 | 8.168240493 | 0.000494904 | *** | 0.001197544 | ** | Valerolactone |
| C02240 | eli:inoc | 1 | 15.11764983 | 15.11764983 | 72.98525716 | 8.76476E-14 | *** | 5.72631E-13 | *** | Valerolactone |
| C00334 | eli | 1 | 3.698239761 | 3.698239761 | 5.827087444 | 0.017447394 | * | 0.029808387 | * | Aminobutanoic acid (ABA) |
| C00334 | inoc | 1 | 35.83094866 | 35.83094866 | 56.45660761 | 1.69793E-11 | *** | 7.92366E-11 | *** | Aminobutanoic acid (ABA) |
| C00334 | exp | 2 | 0.590833688 | 0.295416844 | 0.465470033 | 0.629082072 | ns | 0.692697113 | ns | Aminobutanoic acid (ABA) |
| C00334 | eli:inoc | 1 | 0.05669128 | 0.05669128 | 0.089324941 | 0.765606179 | ns | 0.815537017 | ns | Aminobutanoic acid (ABA) |
| C00065 | eli | 1 | 1.716447525 | 1.716447525 | 2.596604711 | 0.109984927 | ns | 0.14866928 | ns | Serine |
| C00065 | inoc | 1 | 1.214461825 | 1.214461825 | 1.837211596 | 0.178080122 | ns | 0.225185187 | ns | Serine |
| C00065 | exp | 2 | 0.259218956 | 0.129609478 | 0.196070417 | 0.822243609 | ns | 0.857232698 | ns | Serine |
| C00065 | eli:inoc | 1 | 1.150974988 | 1.150974988 | 1.74117008 | 0.189755552 | ns | 0.236892282 | ns | Serine |
| C00258 | eli | 1 | 4.950883665 | 4.950883665 | 8.633274638 | 0.004029129 | ** | 0.008401163 | ** | D-Glyceric acid |
| C00258 | inoc | 1 | 34.66622685 | 34.66622685 | 60.45043215 | 4.53082E-12 | *** | 2.26769E-11 | *** | D-Glyceric acid |
| C00258 | exp | 2 | 2.767468716 | 1.383734358 | 2.412934649 | 0.094321557 | ns | 0.130190318 | ns | D-Glyceric acid |
| C00258 | eli:inoc | 1 | 2.990618156 | 2.990618156 | 5.214993853 | 0.024331311 | * | 0.039089647 | * | D-Glyceric acid |
| C01596 | eli | 1 | 23.09427122 | 23.09427122 | 43.596421 | 1.51901E-09 | *** | 6.20264E-09 | *** | Maleamic acid |
| C01596 | inoc | 1 | 12.8477826 | 12.8477826 | 24.25351872 | 3.02574E-06 | *** | 1.00516E-05 | *** | Maleamic acid |
| C01596 | exp | 2 | 8.455820902 | 4.227910451 | 7.981276492 | 0.000582425 | *** | 0.001392138 | ** | Maleamic acid |
| C01596 | eli:inoc | 1 | 11.86695159 | 11.86695159 | 22.40194604 | 6.68356E-06 | *** | 2.11287E-05 | *** | Maleamic acid |
| C00183 | eli | 1 | 26.80677346 | 26.80677346 | 52.95052062 | 5.5677E-11 | *** | 2.48016E-10 | *** | Valine; Betaine |
| C00183 | inoc | 1 | 1.005586754 | 1.005586754 | 1.986301792 | 0.161574774 | ns | 0.205640621 | ns | Valine; Betaine |
| C00183 | exp | 2 | 0.340056388 | 0.170028194 | 0.335850989 | 0.715466575 | ns | 0.770502466 | ns | Valine; Betaine |
| C00183 | eli:inoc | 1 | 35.2015227 | 35.2015227 | 69.53238728 | 2.52481E-13 | *** | 1.41389E-12 | *** | Valine; Betaine |
| C00123 | eli | 1 | 4.149674063 | 4.149674063 | 4.927319084 | 0.028505659 | * | 0.044342136 | * | (Iso)Leucine |
| C00123 | inoc | 1 | 0.00012138 | 0.00012138 | 0.000144127 | 0.990443348 | ns | 0.990443348 | ns | (Iso)Leucine |
| C00123 | exp | 2 | 0.4122697 | 0.20613485 | 0.244764327 | 0.783318154 | ns | 0.829893828 | ns | (Iso)Leucine |
| C00123 | eli:inoc | 1 | 0.446370199 | 0.446370199 | 0.530019555 | 0.468159708 | ns | 0.536604109 | ns | (Iso)Leucine |
| C00152 | eli | 1 | 35.61725175 | 35.61725175 | 84.02630628 | 3.40047E-15 | *** | 2.46849E-14 | *** | Asparagine |
| C00152 | inoc | 1 | 14.11094482 | 14.11094482 | 33.2897827 | 7.54126E-08 | *** | 2.84248E-07 | *** | Asparagine |
| C00152 | exp | 2 | 9.719160122 | 4.859580061 | 11.46446013 | 3.0284E-05 | *** | 8.72893E-05 | *** | Asparagine |
| C00152 | eli:inoc | 1 | 12.61386643 | 12.61386643 | 29.75795582 | 3.08975E-07 | *** | 1.12147E-06 | *** | Asparagine |
| C00049 | eli | 1 | 5.495328751 | 5.495328751 | 6.882950538 | 0.00994914 | ** | 0.019307242 | * | Aspartate |
| C00049 | inoc | 1 | 5.561157368 | 5.561157368 | 6.965401495 | 0.009527589 | ** | 0.019055177 | * | Aspartate |
| C00049 | exp | 2 | 2.195975387 | 1.097987693 | 1.375239832 | 0.257129592 | ns | 0.31498375 | ns | Aspartate |
| C00049 | eli:inoc | 1 | 3.232814096 | 3.232814096 | 4.049129822 | 0.046660361 | * | 0.068249483 | ns | Aspartate |
| C01620 | eli | 1 | 4.432051291 | 4.432051291 | 5.450532301 | 0.021394188 | * | 0.035237486 | * | Threonate |
| C01620 | inoc | 1 | 7.08049381 | 7.08049381 | 8.707584295 | 0.003879945 | ** | 0.008177089 | ** | Threonate |
| C01620 | exp | 2 | 4.395196733 | 2.197598367 | 2.702604301 | 0.071523405 | ns | 0.100132768 | ns | Threonate |
| C01620 | eli:inoc | 1 | 0.003600643 | 0.003600643 | 0.004428067 | 0.94706685 | ns | 0.956830426 | ns | Threonate |
| C02796 | eli | 1 | 2.799157394 | 2.799157394 | 3.90185668 | 0.050760771 | ns | 0.073697119 | ns | 3-Methyleneoxindole |
| C02796 | inoc | 1 | 0.048851194 | 0.048851194 | 0.06809562 | 0.794622393 | ns | 0.832866251 | ns | 3-Methyleneoxindole |
| C02796 | exp | 2 | 1.240630197 | 0.620315099 | 0.864681856 | 0.424054135 | ns | 0.491802429 | ns | 3-Methyleneoxindole |
| C02796 | eli:inoc | 1 | 0.097136451 | 0.097136451 | 0.135402357 | 0.71360876 | ns | 0.770502466 | ns | 3-Methyleneoxindole |
| C00064 | eli | 1 | 8.319788968 | 8.319788968 | 9.114209348 | 0.003158862 | ** | 0.006803703 | ** | Glutamine |
| C00064 | inoc | 1 | 6.12379821 | 6.12379821 | 6.708533006 | 0.010906168 | * | 0.020436282 | * | Glutamine |
| C00064 | exp | 2 | 5.109268091 | 2.554634046 | 2.798564914 | 0.065279268 | ns | 0.092048465 | ns | Glutamine |
| C00064 | eli:inoc | 1 | 2.136333878 | 2.136333878 | 2.340323087 | 0.128960428 | ns | 0.169639221 | ns | Glutamine |
| C00025 | eli | 1 | 1.853724425 | 1.853724425 | 4.089279635 | 0.045605067 | * | 0.067716615 | ns | Glutamate |
| C00025 | inoc | 1 | 53.83551352 | 53.83551352 | 118.7600844 | 3.77857E-19 | *** | 4.35647E-18 | *** | Glutamate |
| C00025 | exp | 2 | 1.722679366 | 0.861339683 | 1.900098406 | 0.15447454 | ns | 0.197888953 | ns | Glutamate |
| C00025 | eli:inoc | 1 | 0.017205198 | 0.017205198 | 0.037954328 | 0.845897542 | ns | 0.87722708 | ns | Glutamate |
| C17245 | eli | 1 | 13.20155892 | 13.20155892 | 14.60046628 | 0.000221423 | *** | 0.000578653 | *** | 5-Methylthiopentanaldoxime |
| C17245 | inoc | 1 | 2.403714521 | 2.403714521 | 2.65842489 | 0.105889044 | ns | 0.144126754 | ns | 5-Methylthiopentanaldoxime |
| C17245 | exp | 2 | 4.722856282 | 2.361428141 | 2.61165762 | 0.078002704 | ns | 0.108429291 | ns | 5-Methylthiopentanaldoxime |
| C17245 | eli:inoc | 1 | 2.171217476 | 2.171217476 | 2.401291222 | 0.124133835 | ns | 0.164393457 | ns | 5-Methylthiopentanaldoxime |
| C00121 | eli | 1 | 38.49869418 | 38.49869418 | 71.15140867 | 1.53337E-13 | *** | 9.10726E-13 | *** | Pentose |
| C00121 | inoc | 1 | 32.67347821 | 32.67347821 | 60.38552866 | 4.62793E-12 | *** | 2.26769E-11 | *** | Pentose |
| C00121 | exp | 2 | 7.761411863 | 3.880705932 | 7.172131407 | 0.001185117 | ** | 0.002700964 | ** | Pentose |
| C00121 | eli:inoc | 1 | 10.10070435 | 10.10070435 | 18.66762909 | 3.44835E-05 | *** | 9.65539E-05 | *** | Pentose |
| C00385 | eli | 1 | 0.44480794 | 0.44480794 | 2.505244816 | 0.116365174 | ns | 0.156216261 | ns | Xanthine |
| C00385 | inoc | 1 | 72.44696713 | 72.44696713 | 408.0354069 | 1.21756E-38 | *** | 7.95475E-37 | *** | Xanthine |
| C00385 | exp | 2 | 0.2579486 | 0.1289743 | 0.726408337 | 0.485969251 | ns | 0.553778914 | ns | Xanthine |
| C00385 | eli:inoc | 1 | 0.21580611 | 0.21580611 | 1.215461979 | 0.272681373 | ns | 0.331959932 | ns | Xanthine |
| C00135 | eli | 1 | 21.24737873 | 21.24737873 | 59.06348193 | 7.14178E-12 | *** | 3.41412E-11 | *** | Histidine |
| C00135 | inoc | 1 | 51.92235414 | 51.92235414 | 144.3338053 | 1.09636E-21 | *** | 1.79072E-20 | *** | Histidine |
| C00135 | exp | 2 | 0.848093988 | 0.424046994 | 1.178766204 | 0.311548744 | ns | 0.376935518 | ns | Histidine |
| C00135 | eli:inoc | 1 | 25.97179468 | 25.97179468 | 72.19641752 | 1.11408E-13 | *** | 6.82374E-13 | *** | Histidine |
| C05637 | eli | 1 | 3.217823257 | 3.217823257 | 5.806540199 | 0.017641698 | * | 0.029808387 | * | 4,8-Dihydroxyquinoline |
| C05637 | inoc | 1 | 34.58682072 | 34.58682072 | 62.41168293 | 2.39647E-12 | *** | 1.26948E-11 | *** | 4,8-Dihydroxyquinoline |
| C05637 | exp | 2 | 4.093999 | 2.0469995 | 3.693796686 | 0.028043334 | * | 0.043971947 | * | 4,8-Dihydroxyquinoline |
| C05637 | eli:inoc | 1 | 3.206146703 | 3.206146703 | 5.785469936 | 0.017843306 | * | 0.02989135 | * | 4,8-Dihydroxyquinoline |
| C00956 | eli | 1 | 30.95537239 | 30.95537239 | 73.56031812 | 7.36358E-14 | *** | 4.97677E-13 | *** | Aminoadipate |
| C00956 | inoc | 1 | 25.73647842 | 25.73647842 | 61.15848053 | 3.59695E-12 | *** | 1.85527E-11 | *** | Aminoadipate |
| C00956 | exp | 2 | 10.65577311 | 5.327886553 | 12.66084041 | 1.13705E-05 | *** | 3.5375E-05 | *** | Aminoadipate |
| C00956 | eli:inoc | 1 | 22.57736786 | 22.57736786 | 53.65137723 | 4.38173E-11 | *** | 1.99725E-10 | *** | Aminoadipate |
| C00478 | eli | 1 | 18.47230671 | 18.47230671 | 126.5015219 | 6.025E-20 | *** | 7.38062E-19 | *** | Hydroxyadipate |
| C00478 | inoc | 1 | 60.04957994 | 60.04957994 | 411.229814 | 8.69678E-39 | *** | 7.95475E-37 | *** | Hydroxyadipate |
| C00478 | exp | 2 | 0.992304026 | 0.496152013 | 3.39773401 | 0.037030023 | * | 0.055403699 | ns | Hydroxyadipate |
| C00478 | eli:inoc | 1 | 17.00668475 | 17.00668475 | 116.4646915 | 6.59246E-19 | *** | 6.46061E-18 | *** | Hydroxyadipate |
| C04314 | eli | 1 | 17.87806068 | 17.87806068 | 134.3323023 | 9.99948E-21 | *** | 1.39993E-19 | *** | cis-1,2-Dihydronaphthalene-1,2-diol |
| C04314 | inoc | 1 | 59.5321515 | 59.5321515 | 447.3131125 | 2.23089E-40 | *** | 4.37255E-38 | *** | cis-1,2-Dihydronaphthalene-1,2-diol |
| C04314 | exp | 2 | 1.751299486 | 0.875649743 | 6.579463401 | 0.002005951 | ** | 0.004519153 | ** | cis-1,2-Dihydronaphthalene-1,2-diol |
| C04314 | eli:inoc | 1 | 15.62880901 | 15.62880901 | 117.4318587 | 5.21069E-19 | *** | 5.67386E-18 | *** | cis-1,2-Dihydronaphthalene-1,2-diol |
| C00079 | eli | 1 | 8.425619062 | 8.425619062 | 14.12353633 | 0.000276913 | *** | 0.000695834 | *** | Phenylalanine |
| C00079 | inoc | 1 | 26.20438488 | 26.20438488 | 43.92538744 | 1.34739E-09 | *** | 5.61889E-09 | *** | Phenylalanine |
| C00079 | exp | 2 | 0.813526264 | 0.406763132 | 0.681841159 | 0.507828647 | ns | 0.575343438 | ns | Phenylalanine |
| C00079 | eli:inoc | 1 | 0.161010686 | 0.161010686 | 0.269895928 | 0.604454961 | ns | 0.669339957 | ns | Phenylalanine |
| C13482 | eli | 1 | 21.56422762 | 21.56422762 | 27.43729559 | 7.9808E-07 | *** | 2.79328E-06 | *** | Phosphodimethylethanolamine |
| C13482 | inoc | 1 | 7.58030703 | 7.58030703 | 9.644821426 | 0.002420512 | ** | 0.00539114 | ** | Phosphodimethylethanolamine |
| C13482 | exp | 2 | 5.938737982 | 2.969368991 | 3.778083599 | 0.025916276 | * | 0.04129748 | * | Phosphodimethylethanolamine |
| C13482 | eli:inoc | 1 | 3.855398601 | 3.855398601 | 4.905425451 | 0.028852901 | * | 0.044528886 | * | Phosphodimethylethanolamine |
| C03972 | eli | 1 | 40.80896342 | 40.80896342 | 116.5408181 | 6.47129E-19 | *** | 6.46061E-18 | *** | 2,3,4,5-Tetrahydrodipicolinate |
| C03972 | inoc | 1 | 30.16612547 | 30.16612547 | 86.14737174 | 1.86187E-15 | *** | 1.40356E-14 | *** | 2,3,4,5-Tetrahydrodipicolinate |
| C03972 | exp | 2 | 2.624407457 | 1.312203729 | 3.747345762 | 0.026672255 | * | 0.042159371 | * | 2,3,4,5-Tetrahydrodipicolinate |
| C03972 | eli:inoc | 1 | 32.62255157 | 32.62255157 | 93.16234796 | 2.66118E-16 | *** | 2.1733E-15 | *** | 2,3,4,5-Tetrahydrodipicolinate |
| C01042 | eli | 1 | 0.257654119 | 0.257654119 | 0.700170182 | 0.404557291 | ns | 0.471983507 | ns | Acetyl-Asp |
| C01042 | inoc | 1 | 48.84379411 | 48.84379411 | 132.7320843 | 1.43641E-20 | *** | 1.87691E-19 | *** | Acetyl-Asp |
| C01042 | exp | 2 | 0.209421379 | 0.10471069 | 0.284549314 | 0.752910391 | ns | 0.806395829 | ns | Acetyl-Asp |
| C01042 | eli:inoc | 1 | 2.238445135 | 2.238445135 | 6.082932207 | 0.015207289 | * | 0.026852511 | * | Acetyl-Asp |
| C02123 | eli | 1 | 1.221698068 | 1.221698068 | 2.126165387 | 0.14767798 | ns | 0.19042687 | ns | 3-Propylmalate |
| C02123 | inoc | 1 | 10.80476444 | 10.80476444 | 18.80392282 | 3.24447E-05 | *** | 9.21617E-05 | *** | 3-Propylmalate |
| C02123 | exp | 2 | 9.862465298 | 4.931232649 | 8.582002749 | 0.000345749 | *** | 0.000857808 | *** | 3-Propylmalate |
| C02123 | eli:inoc | 1 | 2.096186278 | 2.096186278 | 3.648068888 | 0.058762463 | ns | 0.08468708 | ns | 3-Propylmalate |
| C00082 | eli | 1 | 10.79326825 | 10.79326825 | 17.79201638 | 5.11138E-05 | *** | 0.000141103 | *** | Tyrosine |
| C00082 | inoc | 1 | 9.204679068 | 9.204679068 | 15.17332813 | 0.000169542 | *** | 0.000449057 | *** | Tyrosine |
| C00082 | exp | 2 | 5.383007094 | 2.691503547 | 4.436772447 | 0.014046022 | * | 0.025257068 | * | Tyrosine |
| C00082 | eli:inoc | 1 | 4.185297891 | 4.185297891 | 6.899197435 | 0.009864563 | ** | 0.019307242 | * | Tyrosine |
| C00847 | eli | 1 | 0.013846563 | 0.013846563 | 0.021466841 | 0.883784961 | ns | 0.906604574 | ns | 4-Pyridoxate |
| C00847 | inoc | 1 | 46.89159838 | 46.89159838 | 72.69778639 | 9.56423E-14 | *** | 6.04706E-13 | *** | 4-Pyridoxate |
| C00847 | exp | 2 | 11.60182464 | 5.80091232 | 8.9933698 | 0.000242612 | *** | 0.000625684 | *** | 4-Pyridoxate |
| C00847 | eli:inoc | 1 | 0.975570116 | 0.975570116 | 1.512462581 | 0.221411568 | ns | 0.274662451 | ns | 4-Pyridoxate |
| C01005 | eli | 1 | 2.117129216 | 2.117129216 | 4.777167278 | 0.030979055 | * | 0.047436678 | * | Phosphoserine |
| C01005 | inoc | 1 | 34.19320199 | 34.19320199 | 77.15478321 | 2.51028E-14 | *** | 1.75719E-13 | *** | Phosphoserine |
| C01005 | exp | 2 | 3.737700735 | 1.868850367 | 4.216941864 | 0.017218786 | * | 0.029808387 | * | Phosphoserine |
| C01005 | eli:inoc | 1 | 0.014620153 | 0.014620153 | 0.032989444 | 0.856210464 | ns | 0.88324869 | ns | Phosphoserine |
| C00624 | eli | 1 | 17.96980635 | 17.96980635 | 63.60423757 | 1.63299E-12 | *** | 8.89075E-12 | *** | Acetyl-Glu |
| C00624 | inoc | 1 | 43.02569627 | 43.02569627 | 152.2897105 | 2.01038E-22 | *** | 3.58213E-21 | *** | Acetyl-Glu |
| C00624 | exp | 2 | 0.638245235 | 0.319122618 | 1.129536423 | 0.326936077 | ns | 0.390728483 | ns | Acetyl-Glu |
| C00624 | eli:inoc | 1 | 0.040840328 | 0.040840328 | 0.144554585 | 0.704534338 | ns | 0.767159612 | ns | Acetyl-Glu |
| C00666 | eli | 1 | 42.67427914 | 42.67427914 | 260.1340255 | 1.21566E-30 | *** | 3.40384E-29 | *** | Diaminopimelate |
| C00666 | inoc | 1 | 43.01181381 | 43.01181381 | 262.1915706 | 8.96925E-31 | *** | 2.92995E-29 | *** | Diaminopimelate |
| C00666 | exp | 2 | 1.583453559 | 0.79172678 | 4.826210974 | 0.00981 | ** | 0.019307242 | * | Diaminopimelate |
| C00666 | eli:inoc | 1 | 31.85846987 | 31.85846987 | 194.2029761 | 5.7819E-26 | *** | 1.41657E-24 | *** | Diaminopimelate |
| C01752 | eli | 1 | 14.01609992 | 14.01609992 | 30.88949693 | 1.95797E-07 | *** | 7.24081E-07 | *** | Scopoletin |
| C01752 | inoc | 1 | 5.072048975 | 5.072048975 | 11.1780768 | 0.00113516 | ** | 0.002617546 | ** | Scopoletin |
| C01752 | exp | 2 | 5.391916311 | 2.695958155 | 5.941509526 | 0.003554966 | ** | 0.007573622 | ** | Scopoletin |
| C01752 | eli:inoc | 1 | 12.5032727 | 12.5032727 | 27.55544025 | 7.60102E-07 | *** | 2.70873E-06 | *** | Scopoletin |
| C00296 | eli | 1 | 15.45443431 | 15.45443431 | 27.07229951 | 9.28105E-07 | *** | 3.19138E-06 | *** | Quinate |
| C00296 | inoc | 1 | 6.556768049 | 6.556768049 | 11.48581597 | 0.000977074 | *** | 0.002279839 | ** | Quinate |
| C00296 | exp | 2 | 4.827059535 | 2.413529768 | 4.227899867 | 0.017044557 | * | 0.029808387 | * | Quinate |
| C00296 | eli:inoc | 1 | 1.540642978 | 1.540642978 | 2.69882076 | 0.103304311 | ns | 0.141591923 | ns | Quinate |
| C00257 | eli | 1 | 9.179386043 | 9.179386043 | 14.33349831 | 0.000250912 | *** | 0.000638684 | *** | Hexonic acid |
| C00257 | inoc | 1 | 4.142606711 | 4.142606711 | 6.468629383 | 0.012381957 | * | 0.022680967 | * | Hexonic acid |
| C00257 | exp | 2 | 1.009597206 | 0.504798603 | 0.788236805 | 0.45721981 | ns | 0.527147546 | ns | Hexonic acid |
| C00257 | eli:inoc | 1 | 5.92722069 | 5.92722069 | 9.255282142 | 0.002942339 | ** | 0.006479759 | ** | Hexonic acid |
| C00078 | eli | 1 | 12.14865926 | 12.14865926 | 19.69932501 | 2.17845E-05 | *** | 6.46934E-05 | *** | Tryptophan |
| C00078 | inoc | 1 | 22.70018908 | 22.70018908 | 36.80886862 | 1.92201E-08 | *** | 7.53426E-08 | *** | Tryptophan |
| C00078 | exp | 2 | 0.284773231 | 0.142386616 | 0.230883109 | 0.794219482 | ns | 0.832866251 | ns | Tryptophan |
| C00078 | eli:inoc | 1 | 16.55174663 | 16.55174663 | 26.83903051 | 1.02234E-06 | *** | 3.45482E-06 | *** | Tryptophan |
| C11434 | eli | 1 | 14.89283093 | 14.89283093 | 23.82788806 | 3.6261E-06 | *** | 1.18452E-05 | *** | 2-C-Methyl-D-erythritol 4-phosphate |
| C11434 | inoc | 1 | 1.402949224 | 1.402949224 | 2.244658335 | 0.136967019 | ns | 0.177785005 | ns | 2-C-Methyl-D-erythritol 4-phosphate |
| C11434 | exp | 2 | 0.509600252 | 0.254800126 | 0.407669228 | 0.666208848 | ns | 0.72948008 | ns | 2-C-Methyl-D-erythritol 4-phosphate |
| C11434 | eli:inoc | 1 | 12.33190313 | 12.33190313 | 19.73051388 | 2.14857E-05 | *** | 6.46934E-05 | *** | 2-C-Methyl-D-erythritol 4-phosphate |
| C00864 | eli | 1 | 18.67070336 | 18.67070336 | 34.86499232 | 4.07117E-08 | *** | 1.56461E-07 | *** | Pantothenate |
| C00864 | inoc | 1 | 25.40018403 | 25.40018403 | 47.43137973 | 3.81837E-10 | *** | 1.66311E-09 | *** | Pantothenate |
| C00864 | exp | 2 | 3.103185534 | 1.551592767 | 2.897387895 | 0.059427625 | ns | 0.085020543 | ns | Pantothenate |
| C00864 | eli:inoc | 1 | 4.12348212 | 4.12348212 | 7.700040521 | 0.006499316 | ** | 0.013269437 | * | Pantothenate |
| C00475 | eli | 1 | 2.746106332 | 2.746106332 | 6.682507096 | 0.011056995 | * | 0.020445009 | * | Cytidine |
| C00475 | inoc | 1 | 47.06507469 | 47.06507469 | 114.5304142 | 1.05849E-18 | *** | 9.87928E-18 | *** | Cytidine |
| C00475 | exp | 2 | 2.597370754 | 1.298685377 | 3.160283396 | 0.04632605 | * | 0.068249483 | ns | Cytidine |
| C00475 | eli:inoc | 1 | 4.98242293 | 4.98242293 | 12.12446736 | 0.000717188 | *** | 0.001693601 | ** | Cytidine |
| C00387 | eli | 1 | 4.093955225 | 4.093955225 | 5.816410301 | 0.01754808 | * | 0.029808387 | * | Guanosine |
| C00387 | inoc | 1 | 26.59593098 | 26.59593098 | 37.78567141 | 1.32358E-08 | *** | 5.2943E-08 | *** | Guanosine |
| C00387 | exp | 2 | 0.793680721 | 0.39684036 | 0.563803519 | 0.570691099 | ns | 0.635542361 | ns | Guanosine |
| C00387 | eli:inoc | 1 | 0.001929283 | 0.001929283 | 0.002740992 | 0.958342069 | ns | 0.963256644 | ns | Guanosine |
| C01225 | eli | 1 | 30.37086084 | 30.37086084 | 70.58010823 | 1.82743E-13 | *** | 1.05346E-12 | *** | sn-Glycero-3-phospho-1-inositol |
| C01225 | inoc | 1 | 2.883581793 | 2.883581793 | 6.70127581 | 0.010948008 | * | 0.020436282 | * | sn-Glycero-3-phospho-1-inositol |
| C01225 | exp | 2 | 1.863021571 | 0.931510785 | 2.164776704 | 0.119685344 | ns | 0.159580458 | ns | sn-Glycero-3-phospho-1-inositol |
| C01225 | eli:inoc | 1 | 8.798241783 | 8.798241783 | 20.44660046 | 1.56652E-05 | *** | 4.79745E-05 | *** | sn-Glycero-3-phospho-1-inositol |
| C00089 | eli | 1 | 8.408783779 | 8.408783779 | 17.57357558 | 5.64183E-05 | *** | 0.000153583 | *** | Disaccharide |
| C00089 | inoc | 1 | 2.514621237 | 2.514621237 | 5.255324375 | 0.023799739 | * | 0.038551643 | * | Disaccharide |
| C00089 | exp | 2 | 2.735489865 | 1.367744932 | 2.858459627 | 0.061666135 | ns | 0.087583786 | ns | Disaccharide |
| C00089 | eli:inoc | 1 | 4.405530626 | 4.405530626 | 9.207149032 | 0.003014438 | ** | 0.006564777 | ** | Disaccharide |
| C13973 | eli | 1 | 4.113466533 | 4.113466533 | 6.246498771 | 0.013934667 | * | 0.025257068 | * | Methicillin sodium |
| C13973 | inoc | 1 | 3.128075264 | 3.128075264 | 4.750134258 | 0.031447984 | * | 0.047781434 | * | Methicillin sodium |
| C13973 | exp | 2 | 1.304130543 | 0.652065271 | 0.990192793 | 0.374821623 | ns | 0.445242655 | ns | Methicillin sodium |
| C13973 | eli:inoc | 1 | 3.087814501 | 3.087814501 | 4.688996333 | 0.032536465 | * | 0.049054979 | * | Methicillin sodium |
| C10275 | eli | 1 | 44.17069134 | 44.17069134 | 157.6448427 | 6.60812E-23 | *** | 1.4391E-21 | *** | Piceid |
| C10275 | inoc | 1 | 37.71287164 | 37.71287164 | 134.596936 | 9.42031E-21 | *** | 1.39993E-19 | *** | Piceid |
| C10275 | exp | 2 | 2.6649833 | 1.33249165 | 4.755651999 | 0.010467339 | * | 0.020012451 | * | Piceid |
| C10275 | eli:inoc | 1 | 43.33960911 | 43.33960911 | 154.6787169 | 1.22037E-22 | *** | 2.39192E-21 | *** | Piceid |
| C17254 | eli | 1 | 0.562081314 | 0.562081314 | 0.741718471 | 0.391001529 | ns | 0.461664456 | ns | 8-Methylthiooctyl glucosinolate |
| C17254 | inoc | 1 | 14.87500627 | 14.87500627 | 19.62895159 | 2.24744E-05 | *** | 6.57461E-05 | *** | 8-Methylthiooctyl glucosinolate |
| C17254 | exp | 2 | 1.717731486 | 0.858865743 | 1.133353075 | 0.325715937 | ns | 0.390728483 | ns | 8-Methylthiooctyl glucosinolate |
| C17254 | eli:inoc | 1 | 1.34565924 | 1.34565924 | 1.775722282 | 0.185454524 | ns | 0.233006966 | ns | 8-Methylthiooctyl glucosinolate |
| C08423 | eli | 1 | 0.019224916 | 0.019224916 | 0.019890932 | 0.88810244 | ns | 0.906604574 | ns | 4-Methoxyglucobrassicin |
| C08423 | inoc | 1 | 6.55056922 | 6.55056922 | 6.777503231 | 0.010516747 | * | 0.020012451 | * | 4-Methoxyglucobrassicin |
| C08423 | exp | 2 | 1.261554738 | 0.630777369 | 0.652629644 | 0.52269718 | ns | 0.588785329 | ns | 4-Methoxyglucobrassicin |
| C08423 | eli:inoc | 1 | 1.33965766 | 1.33965766 | 1.38606796 | 0.241634586 | ns | 0.297864018 | ns | 4-Methoxyglucobrassicin |
| C17271 | eli | 1 | 0.41298332 | 0.41298332 | 0.373153597 | 0.542562017 | ns | 0.607669459 | ns | Glucohirsutin |
| C17271 | inoc | 1 | 5.826081037 | 5.826081037 | 5.264191045 | 0.023684521 | * | 0.038551643 | * | Glucohirsutin |
| C17271 | exp | 2 | 0.194657068 | 0.097328534 | 0.08794179 | 0.915879096 | ns | 0.930115558 | ns | Glucohirsutin |
| C17271 | eli:inoc | 1 | 0.801107072 | 0.801107072 | 0.723845179 | 0.39675064 | ns | 0.465647458 | ns | Glucohirsutin |

df = degrees of freedom, sumsq = sum of squares, meansq = mean squared, *p*-adj. = FDR adjusted *p*-value for multiple testing
<sup>‡</sup>term of the model inclued elicitors (eli), inoculation (inoc), experiment (exp) and elicitors:inoculation (eli:inoc)

**Table S10.**
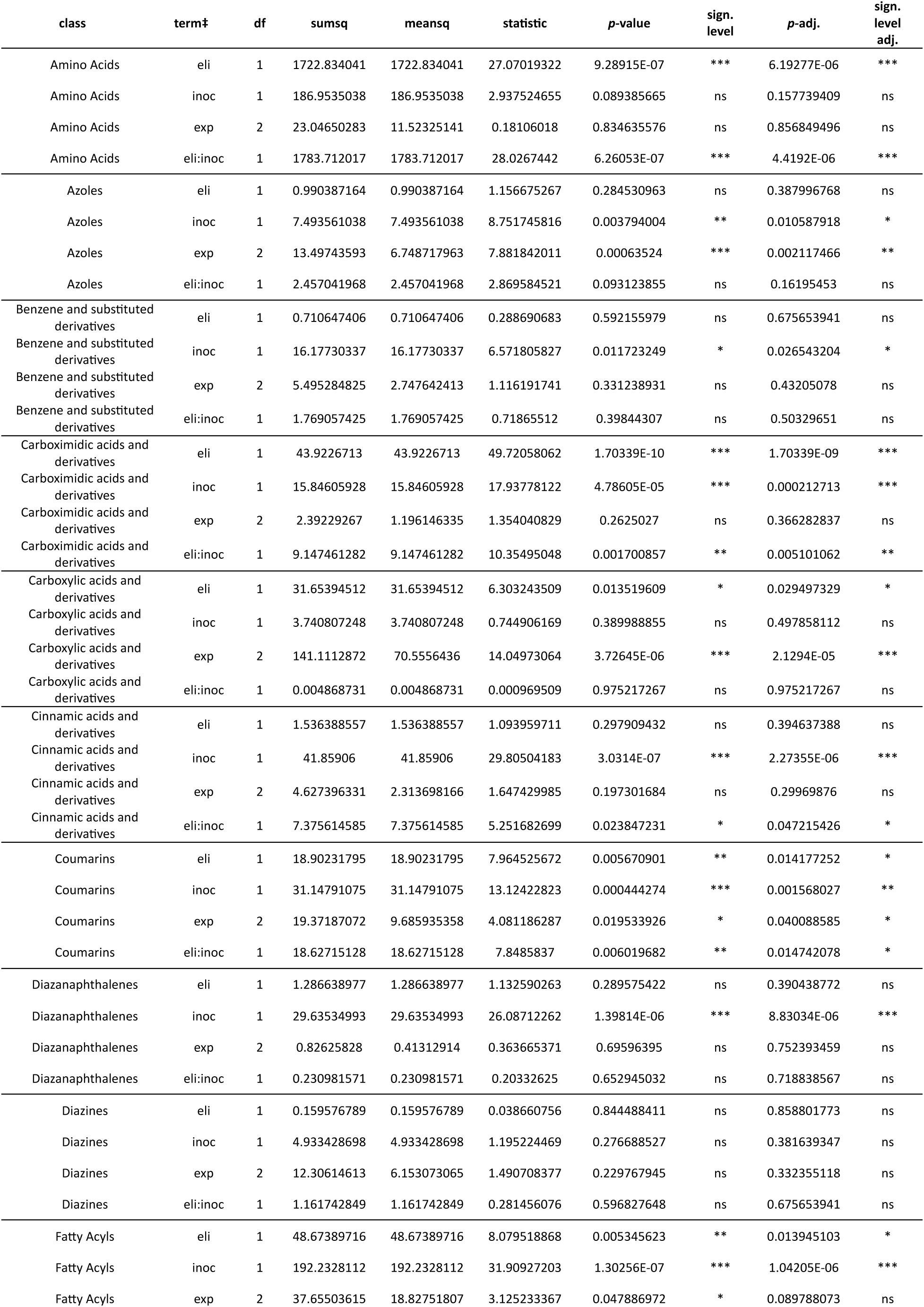
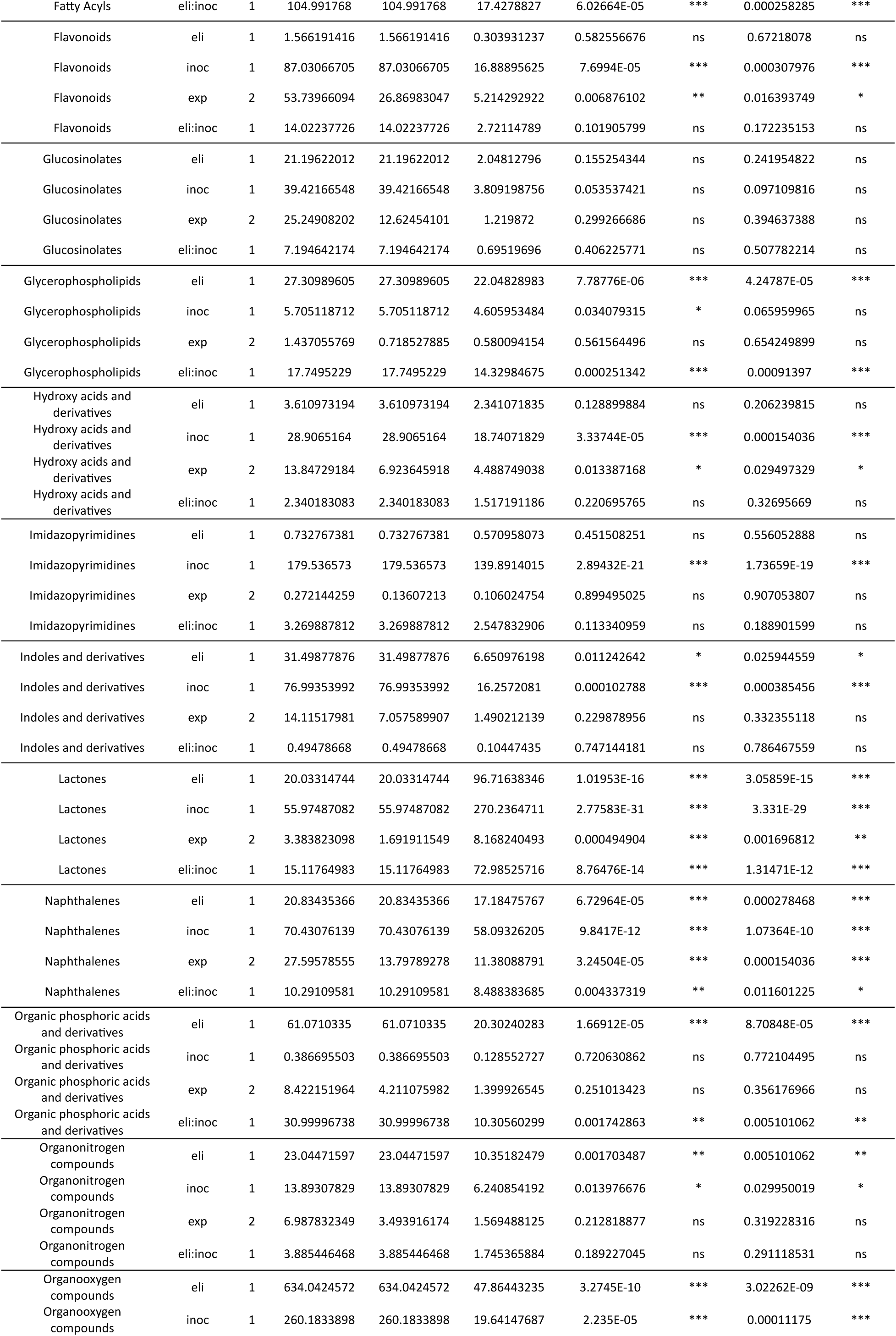
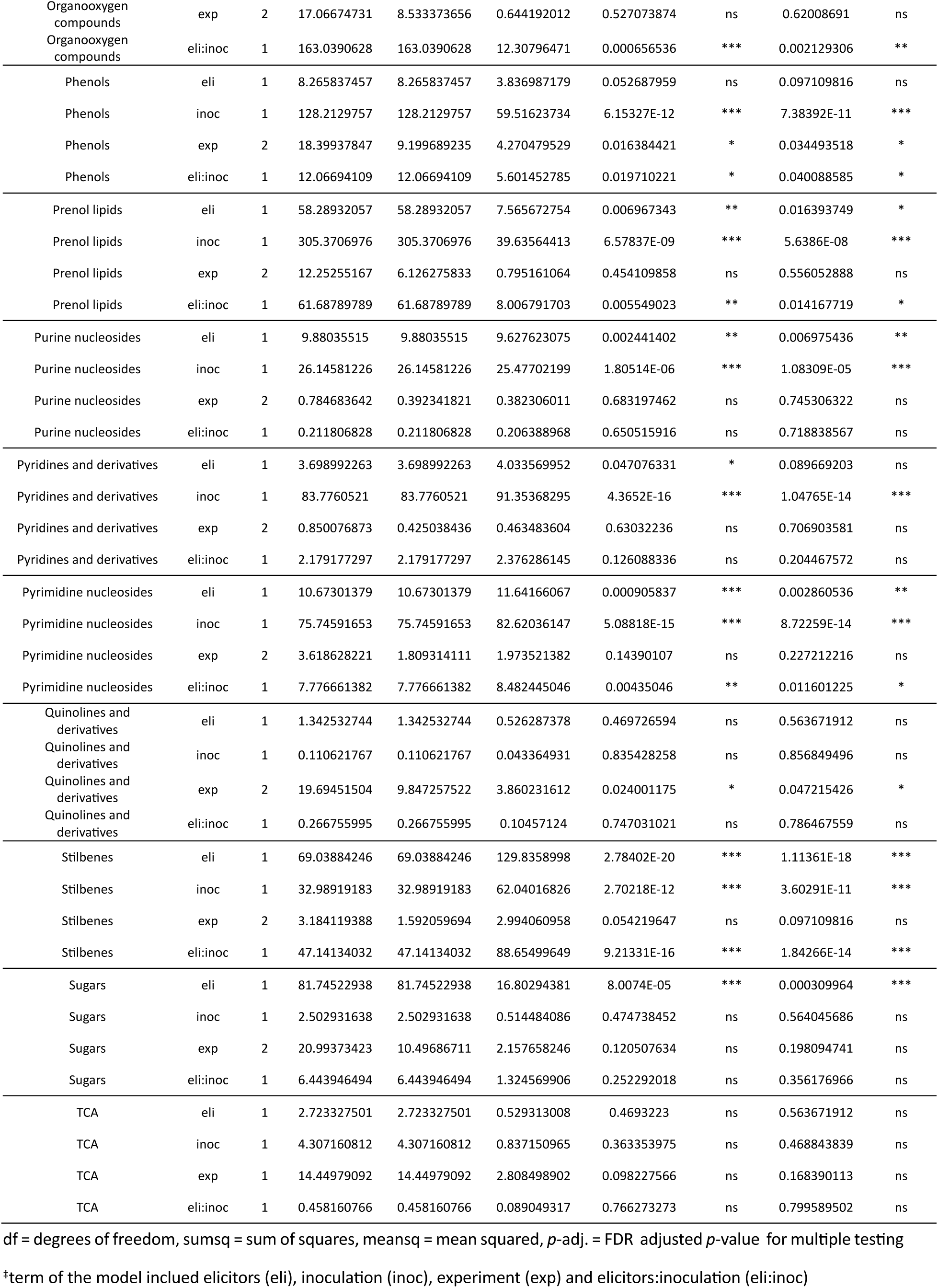
ANOVA results comparing the effects of the factors elicitor, inoculation and experiment on normalised exudate ion intensities summed per metabolic class. Intensity class ∼ elicitors * inoculation + experiment

| **class** | **term‡** | **df** | **sumsq** | **meansq** | **statistic** | ***p*-value** | **sign. level** | ***p*-adj.** | **sign. level adj.** |
|---|---|---|---|---|---|---|---|---|---|
| Amino Acids | eli | 1 | 1722.834041 | 1722.834041 | 27.07019322 | 9.28915E-07 | *** | 6.19277E-06 | *** |
| Amino Acids | inoc | 1 | 186.9535038 | 186.9535038 | 2.937524655 | 0.089385665 | ns | 0.157739409 | ns |
| Amino Acids | exp | 2 | 23.04650283 | 11.52325141 | 0.18106018 | 0.834635576 | ns | 0.856849496 | ns |
| Amino Acids | eli:inoc | 1 | 1783.712017 | 1783.712017 | 28.0267442 | 6.26053E-07 | *** | 4.4192E-06 | *** |
| Azoles | eli | 1 | 0.990387164 | 0.990387164 | 1.156675267 | 0.284530963 | ns | 0.387996768 | ns |
| Azoles | inoc | 1 | 7.493561038 | 7.493561038 | 8.751745816 | 0.003794004 | ** | 0.010587918 | * |
| Azoles | exp | 2 | 13.49743593 | 6.748717963 | 7.881842011 | 0.00063524 | *** | 0.002117466 | ** |
| Azoles | eli:inoc | 1 | 2.457041968 | 2.457041968 | 2.869584521 | 0.093123855 | ns | 0.16195453 | ns |
| Benzene and substituted derivatives | eli | 1 | 0.710647406 | 0.710647406 | 0.288690683 | 0.592155979 | ns | 0.675653941 | ns |
| Benzene and substituted derivatives | inoc | 1 | 16.17730337 | 16.17730337 | 6.571805827 | 0.011723249 | * | 0.026543204 | * |
| Benzene and substituted derivatives | exp | 2 | 5.495284825 | 2.747642413 | 1.116191741 | 0.331238931 | ns | 0.43205078 | ns |
| Benzene and substituted derivatives | eli:inoc | 1 | 1.769057425 | 1.769057425 | 0.71865512 | 0.39844307 | ns | 0.50329651 | ns |
| Carboximidic acids and derivatives | eli | 1 | 43.9226713 | 43.9226713 | 49.72058062 | 1.70339E-10 | *** | 1.70339E-09 | *** |
| Carboximidic acids and derivatives | inoc | 1 | 15.84605928 | 15.84605928 | 17.93778122 | 4.78605E-05 | *** | 0.000212713 | *** |
| Carboximidic acids and derivatives | exp | 2 | 2.39229267 | 1.196146335 | 1.354040829 | 0.2625027 | ns | 0.366282837 | ns |
| Carboximidic acids and derivatives | eli:inoc | 1 | 9.147461282 | 9.147461282 | 10.35495048 | 0.001700857 | ** | 0.005101062 | ** |
| Carboxylic acids and derivatives | eli | 1 | 31.65394512 | 31.65394512 | 6.303243509 | 0.013519609 | * | 0.029497329 | * |
| Carboxylic acids and derivatives | inoc | 1 | 3.740807248 | 3.740807248 | 0.744906169 | 0.389988855 | ns | 0.497858112 | ns |
| Carboxylic acids and derivatives | exp | 2 | 141.1112872 | 70.5556436 | 14.04973064 | 3.72645E-06 | *** | 2.1294E-05 | *** |
| Carboxylic acids and derivatives | eli:inoc | 1 | 0.004868731 | 0.004868731 | 0.000969509 | 0.975217267 | ns | 0.975217267 | ns |
| Cinnamic acids and derivatives | eli | 1 | 1.536388557 | 1.536388557 | 1.093959711 | 0.297909432 | ns | 0.394637388 | ns |
| Cinnamic acids and derivatives | inoc | 1 | 41.85906 | 41.85906 | 29.80504183 | 3.0314E-07 | *** | 2.27355E-06 | *** |
| Cinnamic acids and derivatives | exp | 2 | 4.627396331 | 2.313698166 | 1.647429985 | 0.197301684 | ns | 0.29969876 | ns |
| Cinnamic acids and derivatives | eli:inoc | 1 | 7.375614585 | 7.375614585 | 5.251682699 | 0.023847231 | * | 0.047215426 | * |
| Coumarins | eli | 1 | 18.90231795 | 18.90231795 | 7.964525672 | 0.005670901 | ** | 0.014177252 | * |
| Coumarins | inoc | 1 | 31.14791075 | 31.14791075 | 13.12422823 | 0.000444274 | *** | 0.001568027 | ** |
| Coumarins | exp | 2 | 19.37187072 | 9.685935358 | 4.081186287 | 0.019533926 | * | 0.040088585 | * |
| Coumarins | eli:inoc | 1 | 18.62715128 | 18.62715128 | 7.8485837 | 0.006019682 | ** | 0.014742078 | * |
| Diazanaphthalenes | eli | 1 | 1.286638977 | 1.286638977 | 1.132590263 | 0.289575422 | ns | 0.390438772 | ns |
| Diazanaphthalenes | inoc | 1 | 29.63534993 | 29.63534993 | 26.08712262 | 1.39814E-06 | *** | 8.83034E-06 | *** |
| Diazanaphthalenes | exp | 2 | 0.82625828 | 0.41312914 | 0.363665371 | 0.69596395 | ns | 0.752393459 | ns |
| Diazanaphthalenes | eli:inoc | 1 | 0.230981571 | 0.230981571 | 0.20332625 | 0.652945032 | ns | 0.718838567 | ns |
| Diazines | eli | 1 | 0.159576789 | 0.159576789 | 0.038660756 | 0.844488411 | ns | 0.858801773 | ns |
| Diazines | inoc | 1 | 4.933428698 | 4.933428698 | 1.195224469 | 0.276688527 | ns | 0.381639347 | ns |
| Diazines | exp | 2 | 12.30614613 | 6.153073065 | 1.490708377 | 0.229767945 | ns | 0.332355118 | ns |
| Diazines | eli:inoc | 1 | 1.161742849 | 1.161742849 | 0.281456076 | 0.596827648 | ns | 0.675653941 | ns |
| Fatty Acyls | eli | 1 | 48.67389716 | 48.67389716 | 8.079518868 | 0.005345623 | ** | 0.013945103 | * |
| Fatty Acyls | inoc | 1 | 192.2328112 | 192.2328112 | 31.90927203 | 1.30256E-07 | *** | 1.04205E-06 | *** |
| Fatty Acyls | exp | 2 | 37.65503615 | 18.82751807 | 3.125233367 | 0.047886972 | * | 0.089788073 | ns |
| Fatty Acyls | eli:inoc | 1 | 104.991768 | 104.991768 | 17.4278827 | 6.02664E-05 | *** | 0.000258285 | *** |
| Flavonoids | eli | 1 | 1.566191416 | 1.566191416 | 0.303931237 | 0.582556676 | ns | 0.67218078 | ns |
| Flavonoids | inoc | 1 | 87.03066705 | 87.03066705 | 16.88895625 | 7.6994E-05 | *** | 0.000307976 | *** |
| Flavonoids | exp | 2 | 53.73966094 | 26.86983047 | 5.214292922 | 0.006876102 | ** | 0.016393749 | * |
| Flavonoids | eli:inoc | 1 | 14.02237726 | 14.02237726 | 2.72114789 | 0.101905799 | ns | 0.172235153 | ns |
| Glucosinolates | eli | 1 | 21.19622012 | 21.19622012 | 2.04812796 | 0.155254344 | ns | 0.241954822 | ns |
| Glucosinolates | inoc | 1 | 39.42166548 | 39.42166548 | 3.809198756 | 0.053537421 | ns | 0.097109816 | ns |
| Glucosinolates | exp | 2 | 25.24908202 | 12.62454101 | 1.219872 | 0.299266686 | ns | 0.394637388 | ns |
| Glucosinolates | eli:inoc | 1 | 7.194642174 | 7.194642174 | 0.69519696 | 0.406225771 | ns | 0.507782214 | ns |
| Glycerophospholipids | eli | 1 | 27.30989605 | 27.30989605 | 22.04828983 | 7.78776E-06 | *** | 4.24787E-05 | *** |
| Glycerophospholipids | inoc | 1 | 5.705118712 | 5.705118712 | 4.605953484 | 0.034079315 | * | 0.065959965 | ns |
| Glycerophospholipids | exp | 2 | 1.437055769 | 0.718527885 | 0.580094154 | 0.561564496 | ns | 0.654249899 | ns |
| Glycerophospholipids | eli:inoc | 1 | 17.7495229 | 17.7495229 | 14.32984675 | 0.000251342 | *** | 0.00091397 | *** |
| Hydroxy acids and derivatives | eli | 1 | 3.610973194 | 3.610973194 | 2.341071835 | 0.128899884 | ns | 0.206239815 | ns |
| Hydroxy acids and derivatives | inoc | 1 | 28.9065164 | 28.9065164 | 18.74071829 | 3.33744E-05 | *** | 0.000154036 | *** |
| Hydroxy acids and derivatives | exp | 2 | 13.84729184 | 6.923645918 | 4.488749038 | 0.013387168 | * | 0.029497329 | * |
| Hydroxy acids and derivatives | eli:inoc | 1 | 2.340183083 | 2.340183083 | 1.517191186 | 0.220695765 | ns | 0.32695669 | ns |
| Imidazopyrimidines | eli | 1 | 0.732767381 | 0.732767381 | 0.570958073 | 0.451508251 | ns | 0.556052888 | ns |
| Imidazopyrimidines | inoc | 1 | 179.536573 | 179.536573 | 139.8914015 | 2.89432E-21 | *** | 1.73659E-19 | *** |
| Imidazopyrimidines | exp | 2 | 0.272144259 | 0.13607213 | 0.106024754 | 0.899495025 | ns | 0.907053807 | ns |
| Imidazopyrimidines | eli:inoc | 1 | 3.269887812 | 3.269887812 | 2.547832906 | 0.113340959 | ns | 0.188901599 | ns |
| Indoles and derivatives | eli | 1 | 31.49877876 | 31.49877876 | 6.650976198 | 0.011242642 | * | 0.025944559 | * |
| Indoles and derivatives | inoc | 1 | 76.99353992 | 76.99353992 | 16.2572081 | 0.000102788 | *** | 0.000385456 | *** |
| Indoles and derivatives | exp | 2 | 14.11517981 | 7.057589907 | 1.490212139 | 0.229878956 | ns | 0.332355118 | ns |
| Indoles and derivatives | eli:inoc | 1 | 0.49478668 | 0.49478668 | 0.10447435 | 0.747144181 | ns | 0.786467559 | ns |
| Lactones | eli | 1 | 20.03314744 | 20.03314744 | 96.71638346 | 1.01953E-16 | *** | 3.05859E-15 | *** |
| Lactones | inoc | 1 | 55.97487082 | 55.97487082 | 270.2364711 | 2.77583E-31 | *** | 3.331E-29 | *** |
| Lactones | exp | 2 | 3.383823098 | 1.691911549 | 8.168240493 | 0.000494904 | *** | 0.001696812 | ** |
| Lactones | eli:inoc | 1 | 15.11764983 | 15.11764983 | 72.98525716 | 8.76476E-14 | *** | 1.31471E-12 | *** |
| Naphthalenes | eli | 1 | 20.83435366 | 20.83435366 | 17.18475767 | 6.72964E-05 | *** | 0.000278468 | *** |
| Naphthalenes | inoc | 1 | 70.43076139 | 70.43076139 | 58.09326205 | 9.8417E-12 | *** | 1.07364E-10 | *** |
| Naphthalenes | exp | 2 | 27.59578555 | 13.79789278 | 11.38088791 | 3.24504E-05 | *** | 0.000154036 | *** |
| Naphthalenes | eli:inoc | 1 | 10.29109581 | 10.29109581 | 8.488383685 | 0.004337319 | ** | 0.011601225 | * |
| Organic phosphoric acids and derivatives | eli | 1 | 61.0710335 | 61.0710335 | 20.30240283 | 1.66912E-05 | *** | 8.70848E-05 | *** |
| Organic phosphoric acids and derivatives | inoc | 1 | 0.386695503 | 0.386695503 | 0.128552727 | 0.720630862 | ns | 0.772104495 | ns |
| Organic phosphoric acids and derivatives | exp | 2 | 8.422151964 | 4.211075982 | 1.399926545 | 0.251013423 | ns | 0.356176966 | ns |
| Organic phosphoric acids and derivatives | eli:inoc | 1 | 30.99996738 | 30.99996738 | 10.30560299 | 0.001742863 | ** | 0.005101062 | ** |
| Organonitrogen compounds | eli | 1 | 23.04471597 | 23.04471597 | 10.35182479 | 0.001703487 | ** | 0.005101062 | ** |
| Organonitrogen compounds | inoc | 1 | 13.89307829 | 13.89307829 | 6.240854192 | 0.013976676 | * | 0.029950019 | * |
| Organonitrogen compounds | exp | 2 | 6.987832349 | 3.493916174 | 1.569488125 | 0.212818877 | ns | 0.319228316 | ns |
| Organonitrogen compounds | eli:inoc | 1 | 3.885446468 | 3.885446468 | 1.745365884 | 0.189227045 | ns | 0.291118531 | ns |
| Organooxygen compounds | eli | 1 | 634.0424572 | 634.0424572 | 47.86443235 | 3.2745E-10 | *** | 3.02262E-09 | *** |
| Organooxygen compounds | inoc | 1 | 260.1833898 | 260.1833898 | 19.64147687 | 2.235E-05 | *** | 0.00011175 | *** |
| Organooxygen compounds | exp | 2 | 17.06674731 | 8.533373656 | 0.644192012 | 0.527073874 | ns | 0.62008691 | ns |
| Organooxygen compounds | eli:inoc | 1 | 163.0390628 | 163.0390628 | 12.30796471 | 0.000656536 | *** | 0.002129306 | ** |
| Phenols | eli | 1 | 8.265837457 | 8.265837457 | 3.836987179 | 0.052687959 | ns | 0.097109816 | ns |
| Phenols | inoc | 1 | 128.2129757 | 128.2129757 | 59.51623734 | 6.15327E-12 | *** | 7.38392E-11 | *** |
| Phenols | exp | 2 | 18.39937847 | 9.199689235 | 4.270479529 | 0.016384421 | * | 0.034493518 | * |
| Phenols | eli:inoc | 1 | 12.06694109 | 12.06694109 | 5.601452785 | 0.019710221 | * | 0.040088585 | * |
| Prenol lipids | eli | 1 | 58.28932057 | 58.28932057 | 7.565672754 | 0.006967343 | ** | 0.016393749 | * |
| Prenol lipids | inoc | 1 | 305.3706976 | 305.3706976 | 39.63564413 | 6.57837E-09 | *** | 5.6386E-08 | *** |
| Prenol lipids | exp | 2 | 12.25255167 | 6.126275833 | 0.795161064 | 0.454109858 | ns | 0.556052888 | ns |
| Prenol lipids | eli:inoc | 1 | 61.68789789 | 61.68789789 | 8.006791703 | 0.005549023 | ** | 0.014167719 | * |
| Purine nucleosides | eli | 1 | 9.88035515 | 9.88035515 | 9.627623075 | 0.002441402 | ** | 0.006975436 | ** |
| Purine nucleosides | inoc | 1 | 26.14581226 | 26.14581226 | 25.47702199 | 1.80514E-06 | *** | 1.08309E-05 | *** |
| Purine nucleosides | exp | 2 | 0.784683642 | 0.392341821 | 0.382306011 | 0.683197462 | ns | 0.745306322 | ns |
| Purine nucleosides | eli:inoc | 1 | 0.211806828 | 0.211806828 | 0.206388968 | 0.650515916 | ns | 0.718838567 | ns |
| Pyridines and derivatives | eli | 1 | 3.698992263 | 3.698992263 | 4.033569952 | 0.047076331 | * | 0.089669203 | ns |
| Pyridines and derivatives | inoc | 1 | 83.7760521 | 83.7760521 | 91.35368295 | 4.3652E-16 | *** | 1.04765E-14 | *** |
| Pyridines and derivatives | exp | 2 | 0.850076873 | 0.425038436 | 0.463483604 | 0.63032236 | ns | 0.706903581 | ns |
| Pyridines and derivatives | eli:inoc | 1 | 2.179177297 | 2.179177297 | 2.376286145 | 0.126088336 | ns | 0.204467572 | ns |
| Pyrimidine nucleosides | eli | 1 | 10.67301379 | 10.67301379 | 11.64166067 | 0.000905837 | *** | 0.002860536 | ** |
| Pyrimidine nucleosides | inoc | 1 | 75.74591653 | 75.74591653 | 82.62036147 | 5.08818E-15 | *** | 8.72259E-14 | *** |
| Pyrimidine nucleosides | exp | 2 | 3.618628221 | 1.809314111 | 1.973521382 | 0.14390107 | ns | 0.227212216 | ns |
| Pyrimidine nucleosides | eli:inoc | 1 | 7.776661382 | 7.776661382 | 8.482445046 | 0.00435046 | ** | 0.011601225 | * |
| Quinolines and derivatives | eli | 1 | 1.342532744 | 1.342532744 | 0.526287378 | 0.469726594 | ns | 0.563671912 | ns |
| Quinolines and derivatives | inoc | 1 | 0.110621767 | 0.110621767 | 0.043364931 | 0.835428258 | ns | 0.856849496 | ns |
| Quinolines and derivatives | exp | 2 | 19.69451504 | 9.847257522 | 3.860231612 | 0.024001175 | * | 0.047215426 | * |
| Quinolines and derivatives | eli:inoc | 1 | 0.266755995 | 0.266755995 | 0.10457124 | 0.747031021 | ns | 0.786467559 | ns |
| Stilbenes | eli | 1 | 69.03884246 | 69.03884246 | 129.8358998 | 2.78402E-20 | *** | 1.11361E-18 | *** |
| Stilbenes | inoc | 1 | 32.98919183 | 32.98919183 | 62.04016826 | 2.70218E-12 | *** | 3.60291E-11 | *** |
| Stilbenes | exp | 2 | 3.184119388 | 1.592059694 | 2.994060958 | 0.054219647 | ns | 0.097109816 | ns |
| Stilbenes | eli:inoc | 1 | 47.14134032 | 47.14134032 | 88.65499649 | 9.21331E-16 | *** | 1.84266E-14 | *** |
| Sugars | eli | 1 | 81.74522938 | 81.74522938 | 16.80294381 | 8.0074E-05 | *** | 0.000309964 | *** |
| Sugars | inoc | 1 | 2.502931638 | 2.502931638 | 0.514484086 | 0.474738452 | ns | 0.564045686 | ns |
| Sugars | exp | 2 | 20.99373423 | 10.49686711 | 2.157658246 | 0.120507634 | ns | 0.198094741 | ns |
| Sugars | eli:inoc | 1 | 6.443946494 | 6.443946494 | 1.324569906 | 0.252292018 | ns | 0.356176966 | ns |
| TCA | eli | 1 | 2.723327501 | 2.723327501 | 0.529313008 | 0.4693223 | ns | 0.563671912 | ns |
| TCA | inoc | 1 | 4.307160812 | 4.307160812 | 0.837150965 | 0.363353975 | ns | 0.468843839 | ns |
| TCA | exp | 1 | 14.44979092 | 14.44979092 | 2.808498902 | 0.098227566 | ns | 0.168390113 | ns |
| TCA | eli:inoc | 1 | 0.458160766 | 0.458160766 | 0.089049317 | 0.766273273 | ns | 0.799589502 | ns |

df = degrees of freedom, sumsq = sum of squares, meansq = mean squared, *p*-adj. = FDR adjusted *p*-value for multiple testing
<sup>‡</sup>term of the model inclued elicitors (eli), inoculation (inoc), experiment (exp) and elicitors:inoculation (eli:inoc)

**Table S11.** Filtered, annotated exudate metabolites in semi-targeted HILIC metabolomics.

| **feature ID** | **compound name** | **score** | **precursor mz** | **rt** |
|---|---|---|---|---|
| 300 | salicylic acid | 0.904 | 137.0239 | 1.65 |
| 487 | nicotinic acid | 0.905 | 122.0242 | 1.8 |
| 780 | uracil | 0.799 | 111.0195 | 1.94 |
| 979 | pantothenic acid | 0.934 | 218.1028 | 2.03 |
| 1084 | thymidine | 0.929 | 241.0824 | 2.08 |
| 1525 | 2'-deoxyuridine | 0.854 | 227.0672 | 2.41 |
| 2806 | adenine | 0.905 | 134.0467 | 2.88 |
| 2883 | xanthine | 0.823 | 151.0256 | 2.98 |
| 3066 | uridine | 0.902 | 243.0617 | 3.08 |
| 3790 | Phenylalanine | 0.892 | 164.0712 | 4.01 |
| 3804 | guanine | 0.904 | 150.0416 | 4.04 |
| 6264 | Tyrosine | 0.881 | 180.0661 | 5.11 |
| 6982 | sucrose | 0.845 | 341.1084 | 6.03 |
| 7407 | Glutamine | 0.808 | 145.0613 | 6.15 |
| 7480 | myo-inositol | 0.815 | 179.0556 | 6.4 |
| 7487 | Glutamic acid | 0.843 | 146.0453 | 6.41 |
| 8016 | Lysine | 0.718 | 145.0977 | 7.79 |

mz = mass-to-charge ratio, M + H = neutral mass plus one proton, rt = retention time

